# Monocyte HLA-DR can rise without the class II pathway recovering

**DOI:** 10.64898/2026.12.13.771731

**Authors:** Qingyang Liu, Xiong Liu, Zixi Liu, Yundi Jin, Jiyan Lin, Penghui Du

## Abstract

Monocyte HLA-DR guides immune stimulation in sepsis. Yet raising it did not prevent pneumonia, and low values matter only if they persist. This number conceals two arms of the class II pathway that recover out of step. Across 21 serial cohorts (677 patients), the loading machinery (CD74, HLA-DM) recovered before the structural chains; registered tests found the early lead in whole blood (all eight cohorts) and the later shift within monocytes. Surface HLA-DR follows their mean, which carried the risk of death in 1,548 patients and in two tests registered before their cohorts were opened. Their balance shows which way the pathway moves and which arm a treatment has moved: interferon-γ raised mainly the structural chains in donor monocytes, and hydrocortisone held them back in a randomized trial. HLA-DR tracks it far less closely; no endotype explains it. A rise in HLA-DR need not mean the pathway has recovered.

## Introduction

Low expression of HLA-DR on circulating monocytes is the most widely used laboratory readout of immune function in sepsis. Persistently low values are associated with adverse outcomes, whole-blood HLA-DRA RNA follows the surface measurement over time, and the assay has been used to select patients for immune stimulation, for granulocyte-macrophage colony-stimulating factor and, with ferritin, for the choice between stimulation and anti-inflammatory treatment.^1–6^

Two observations do not fit a number that simply measures immune function. In a recent randomized trial, interferon-γ raised monocyte HLA-DR without preventing ventilator-associated pneumonia.^7^ And the same value changes meaning with time: in 1,023 patients with septic shock followed over 20 years, low values in the first days appeared to be an adaptation, and only values that stayed low afterwards marked death.^3^ Both would follow if HLA-DR read only part of the pathway it belongs to (Fig. 1a).

**Fig. 1.**
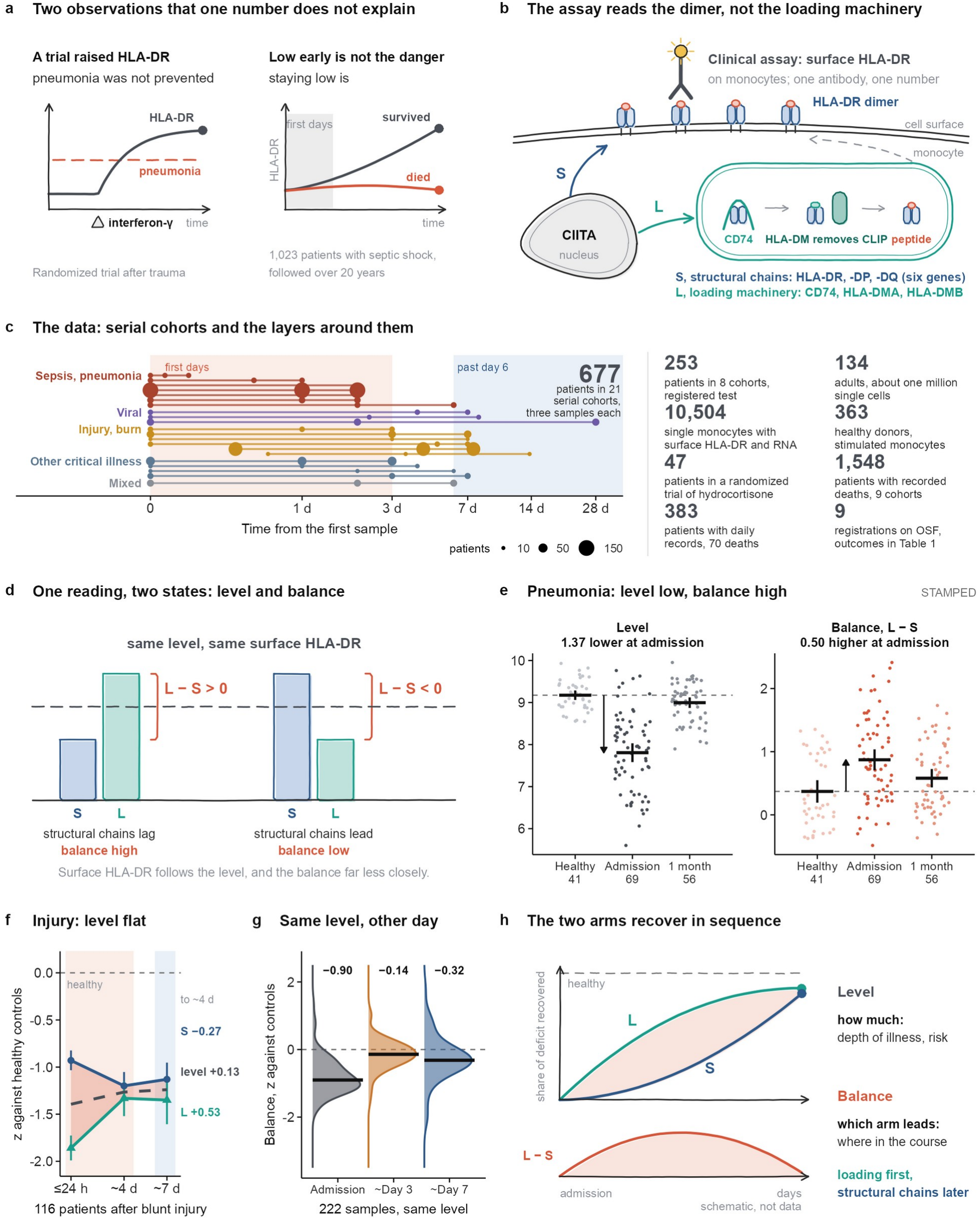
One number, two arms. Panels a, b, d and h are drawn by hand and show no data; c and e–g show data. Intervals are 95%. (a) Two observations that one number does not explain: interferon-γ raised monocyte HLA-DR without preventing pneumonia in a randomized trial,^7^ and in 1,023 patients with septic shock low values in the first days appeared adaptive and only values that stayed low marked death^3^ (curves illustrative). (b) The clinical assay reads the surface dimer formed by the structural chains (S). CD74 and HLA-DM, the loading machinery (L), prepare the dimer inside the cell; CIITA drives both arms. (c) The data. Left, the 21 serial cohorts of the cross-cohort comparison (677 patients; Fig. 2d), one row each, at the median times of their three samples; dot area, patients; color, setting; shading, the first days and the time past day 6. Right, the other data layers and the registrations (Table 1). (d) Level, (S + L)/2, and balance, L − S: two patients with the same level, and so the same surface HLA-DR, can differ in balance. (e) CD14 monocytes of 41 healthy controls and of patients with pneumonia at admission (69) and at 1 month (56): level and balance; bars, means with 95% intervals; dashed line, healthy controls; arrows, admission against healthy controls (Supplementary Methods). (f) Blunt injury, 116 patients: mean S, L and level against healthy controls of the same series (z) at three times; bars, patient-bootstrap 95% intervals; coral, the gap between the arms; text, change to about day 4. (g) The eight cohorts of the registered test (716 samples): balance of the 222 samples whose level lay 1 to 2 z below the healthy controls, by sample; lines, medians. (h) The sequence found in the cohorts (not data): both arms below healthy; L ahead at about day 3; S gains ground later; coral, the gap that the level does not show.

**Table 1.** Registrations of this study and their outcomes.

| **Registration** | **What was registered** | **Outcome** |
|---|---|---|
| https://osf.io/mg9un (5 December 2026) | Protocol of Amendments 1 to 20 | Retrospective deposit (open-ended registration), made after those analyses had been run |
| https://osf.io/dhc8b | Pooled test of CIITA loss in five public data sets, registered before they were combined | All 14 comparisons in the predicted direction; the registered pool, +2.68 (−1.63 to 6.99), I<sup>2</sup> 100%, mixed measures that proved not comparable. The protocol combined human and mouse data, whose structural-chain measures are not comparable; all 14 comparisons entered lay in the predicted direction |
| https://osf.io/jhcz5 | Recovery capacity in the external cohort with daily records, registered before its expression data were opened | Too few eligible patients for the registered test: 24 against 30 required. The threshold had been set from an expected 35% of patients with a structural surge, against 11% observed |
| https://osf.io/b6k29 (6 December 2026) | Order rule in patients with large changes, in three series new to the study, none of them sepsis | Too few patients for the registered test: the registered probe rule excluded two of the three series, and the third left 8 patients against 40 planned. Ordering matched what each cohort's mean and spread predicted |
| https://osf.io/wxyca (7 December 2026) | Later fall within blood monocytes of an independent COVID-19 cohort, registered before any expression value was opened | Supported by the registered primary test, a paired comparison of monocyte balance at the last stage of sampling (day 9 or later) with the nearest earlier stage: g −0.49 (−0.75 to −0.24), one-sided p = 6.6 × 10<sup>−5</sup>; balance fell in 46 of 66 patients; as the registration requires, the annotated division of the nine genes ranked 18th of the 84 possible three-versus-six divisions |
| https://osf.io/n2e4f | Balance with the change of illness in a second COVID-19 cohort, registered before the expression data were downloaded | Predicted direction: +0.076 per step of illness (Holm-adjusted p = 0.081). The registered cell layer was not separated in the deposit, so all mononuclear phagocytes were used; improvement against no change −0.15 (p = 0.0007). The second registered hypothesis, that an early rise in balance forecasts worsening, was not shown (odds ratio per SD 1.20, 0.80 to 1.78) |
| https://osf.io/fuvqx (7 December 2026) | Missing late fall in balance and death, replicated in three cohorts held out from that question (burn injury, COVID-19 ARDS, and non-infectious SIRS after cardiac arrest; 57 patients, 12 deaths) | Predicted direction: odds ratio per SD 1.59 (0.74 to 3.40; Holm-adjusted p = 0.46); planned power 0.42 to 0.57 |
| https://osf.io/ukn7d (10 December 2026) | Recovered fractions of the admission deficit of the loading and structural transcripts in whole blood: a lead of the loading transcripts at about day 3 and a gain of the structural chains from day 3 to 7, registered before any value was computed (eight cohorts, 253 patients; six with three samples) | Supported: lead at about day 3, positive in all eight cohorts and 0.25 (0.04 to 0.46) pooled over the six with three samples; change from day 3 to 7, −0.08 (−0.13 to −0.02); in the four cohorts whose deficits had not been computed before, 0.14 (−0.03 to 0.32) and −0.07 (−0.17 to 0.04); unequal recovery as such also seen in matched gene sets; the lineage-adjusted variant uninformative; post hoc, with GSE54514 added from its non-normalized table: lead positive in nine of nine cohorts (282 patients) |
| https://osf.io/43yck (11 December 2026; update 11 December 2026; both GMT) | Class II at sepsis recognition and the course adjudicated after discharge in an independent emergency-department cohort (GSE310929, 190 patients), registered before any class II quantity had been related to its outcome | Level, supported: lower level and adverse course, odds ratio per SD 0.54 (0.37 to 0.80); chronic critical illness, 0.56 (0.34 to 0.93); interferon-γ and glucocorticoid scores with level, ρ 0.49 and −0.16; balance not explained by the endotypes (ρ with SRSq 0.08). Arm: at this sample the loading machinery, not the registered structural chains, carried the risk (L 0.52, 0.32 to 0.86; S 0.89, 0.57 to 1.39), as an earlier time-stamped prediction that the registration had omitted had stated (recorded in an update) |
| https://osf.io/wmrus (12 December 2026) | Which arm carries the early risk of death, in three cohorts never opened by the study (381 patients, 64 deaths), registered before any expression value was read | Predicted direction at a size too small to decide: contrast of L minus S −0.23 (−1.61 to 1.15; power 0.16 for the expected effect). Registered positive control supported: level, odds ratio per SD 0.53 (0.39 to 0.73). Secondary analyses and a technical exclusion are recorded on the registration |

Antigen presentation depends on more than the abundance of the αβ dimer. CD74 directs assembly and leaves the CLIP fragment in the peptide groove, HLA-DM releases CLIP and edits the peptides bound, and HLA-DO restrains HLA-DM (Fig. 1b);^8,9^ in monocytes these parts differ between subsets and respond to cytokines.^10^ The output of the pathway therefore depends on the proportions of its parts as well as on their amount. All are controlled by the class II transactivator, CIITA, acting through the RFX complex, CREB, and NF-Y at the X, X2, and Y boxes of every class II promoter,^11,12^ and CIITA itself is transcribed from separate promoters used differently by monocytes, by B cells, and under interferon-γ.^13–15^ The simplest model of this shared control has the parts rise and fall together, and studies that measured them separately read them as one unit: in septic shock, structural, invariant-chain, and HLA-DM transcripts fell and recovered together,^16^ and CD74 transcripts predicted death.^17^ Whether the loss arises in transcription or in transport to the cell surface has been debated.^16,18,19^ Whether the parts of the pathway recover in proportion, and how closely the clinical HLA-DR assay follows the balance between them, has not been tested across cohorts.

Shared control need not mean equal responses. The parts have different jobs, and a cell rebuilding its surface may need them in different amounts and at different times. If they recover in sequence, a total such as HLA-DR would hide which arm has moved and in which direction, and a treatment could raise the total by restoring one arm alone. Nor does the same day after admission find patients in the same immune state, because immune states are poorly aligned with clinical stage,^20–23^ and the transcriptomic endotypes, like HLA-DR, give each patient one label at one time.^24–28^

Here we follow the structural chains and the loading machinery separately in the same patients across public serial cohorts and other data (Fig. 1c), along two axes: level, the mean of the two, which surface HLA-DR follows; and balance, how far the loading machinery is ahead of the structural chains, which it follows far less closely (Fig. 1d).

The arms recover in sequence, the loading machinery first and the structural chains later (Fig. 1h). Level says how deep the illness is and carries the risk of death; balance shows which arm a treatment has moved and where a patient stands in the course. A rise in HLA-DR can therefore come from one arm alone.

We report three things at different strengths: what the cohorts show, the reading of HLA-DR those observations support, and a mechanism that remains to be tested.

## Results

### The class II arms recover in sequence

Across serial cohorts, the structural chains and the loading machinery of class II recovered at different rates, which their level did not show (Fig. 2). We reanalyzed public cohorts in which the same patients were sampled at least twice, so that each patient served as their own reference (Supplementary Table 2; Supplementary Figs. 1 and 2A; Supplementary Data 1). We give the principal estimates here; every estimate, with its interval and evidence label, is in Supplementary Note 1. In the text, registered marks a test preregistered on OSF, and stamped an analysis whose plan and script were time-stamped before its values were computed, after the data had been seen unless stated; results marked neither are post hoc (Methods).

**Fig. 2.**
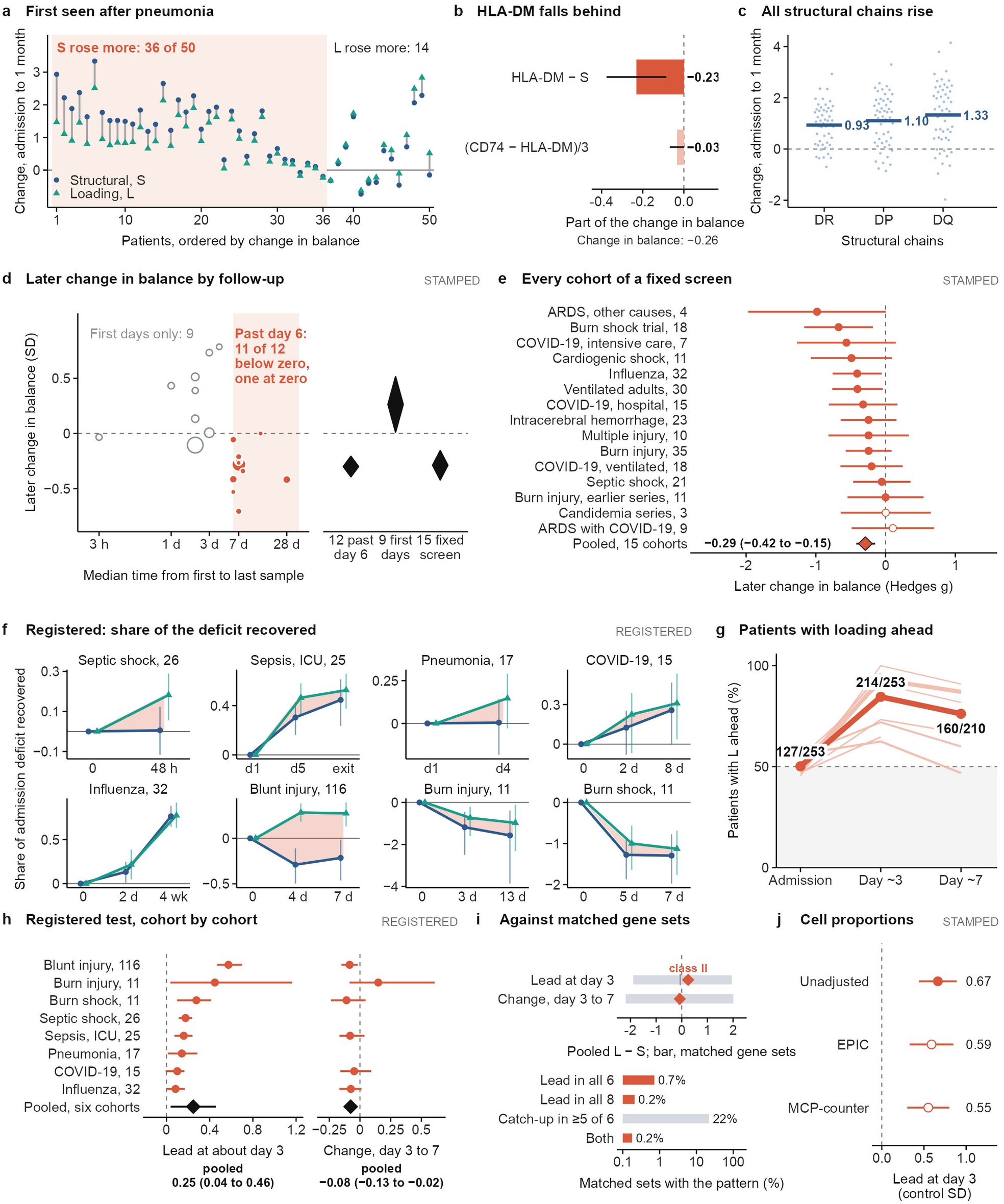
The structural chains and the loading machinery of class II recover in sequence. Intervals are 95%. (a) Change in S (circles) and L (triangles) in CD14-enriched monocytes of 50 patients with pneumonia, admission to 1 month, one column per patient, ordered by change in balance; S rose more in 36 (shaded). (b) The fall in balance of the same patients divided between HLA-DM relative to the structural chains and one-third of CD74 relative to HLA-DM. (c) Change in the DR, DP and DQ chains of the same patients; bars, class means. (d) Later change in balance in 21 cohorts by median time from first to last sample: filled, 12 sampled past day 6 (340 patients); open, nine sampled only in the first days (337). Right, random-effects estimates of the two groups and of the 15 cohorts of the fixed screen (247 patients); filled, interval excludes zero. (e) Later paired change in balance (Hedges g) in each of the 15 cohorts of the fixed screen; filled, below zero; diamond, random-effects estimate. (f) Registered analysis (osf.io/ukn7d): share of the admission deficit recovered by S and L in eight cohorts (253 patients; two, septic shock and pneumonia, without a day-7 sample); coral, L ahead. (g) Patients with the loading part ahead at admission, about day 3 and about day 7 (counts on the panel); thin lines, cohorts (width, patients). (h) The same test cohort by cohort: L − S of the share recovered at about day 3 and its change to day 7; diamonds, pooled over the six cohorts with three samples; intervals cut at the axis limits. (i) Class II against 10,000 gene sets matched for expression, variability and admission deficit: above (registered), pooled L − S for class II (diamonds) and the matched sets (bar, central 90%; tick, median); below (post hoc), share of matched sets with the lead in all six or all eight cohorts, the catch-up in at least five of six, or both. (j) Lead at day 3 at a given admission deficit (eight cohorts), without and with adjustment for cell proportions estimated by two deconvolution methods.

The two axes can be seen directly in patients. In monocytes of patients admitted with pneumonia, level was below that of healthy controls and balance above it, the structural chains further behind the loading machinery than in health (Fig. 1e); after blunt injury, level barely moved over the first days while the loading machinery rose and the structural chains fell against healthy controls (Fig. 1f); and in the eight cohorts of the registered test, samples at the same level differed in balance according to the day they were taken (Fig. 1g).

To separate how much class II is expressed from how its parts relate, we defined structural RNA (S) as the mean of the six DR, DP, and DQ chains and loading RNA (L) as the mean of CD74, HLA-DMA, and HLA-DMB. Their mean is the level; their difference, L − S, is the balance: how far the loading machinery is ahead of the structural chains (Supplementary Fig. 2B). If the pathway recovered as a unit, balance would stay constant while level rose. It did not. One month after admission for pneumonia, both groups rose in CD14-enriched monocytes, but the structural chains rose more in 36 of 50 patients (Fig. 2a; Supplementary Fig. 2C). Most of this fall in balance came from HLA-DM falling behind the structural chains rather than from CD74 (Fig. 2b), while the DR, DP and DQ chains all rose on average, DQ most (Fig. 2c; Supplementary Fig. 3). With four further antigen-processing genes in the loading arm, balance fell in 45 of the 50 (stamped; Supplementary Fig. 4).

The same course recurred across cohorts. Balance fell, by sign, in 11 of the 12 cohorts sampled beyond day 6 and was unchanged in the twelfth, whereas the nine cohorts sampled only within the first days showed no fall on average (stamped; Fig. 2d). When all 15 eligible cohorts of a fixed screen were recomputed by one program (247 patients), balance fell in 13, with a pooled Hedges g of −0.29 (−0.42 to −0.15) and no heterogeneity beyond chance, whereas the early change varied between cohorts (stamped; Fig. 2e; Supplementary Fig. 5B). The later fall was also present in critical illness without infection. It survived correction for a smaller response of the loading genes to a common driver at the gain estimated from the data, but not with the gain implied by the loss of CIITA (Supplementary Fig. 6).

Because the two arms start from different deficits, one could rise more than the other even if each recovered the same share of its own deficit. A registered analysis tested this (osf.io/ukn7d): each gene was scaled to the healthy controls of its own cohort, and the shares of the admission deficit recovered by the loading and the structural transcripts were compared. At about day 3 the loading transcripts were ahead in all eight eligible cohorts (253 patients; Fig. 2f) and, patient by patient, in 214 of the 253 (post hoc; Fig. 2g). Pooled over the six cohorts also sampled near day 7, the lead was 0.25 (0.04 to 0.46), and by day 7 the structural chains had gained ground (−0.08, −0.13 to −0.02), which proportional recovery does not predict (Fig. 2h). In the four cohorts whose deficits had not been computed before, both estimates pointed the same way with intervals that included zero. With the daily sepsis series (GSE54514) added under the registered rule, the loading transcripts were ahead in it by 0.12 (0.05 to 0.20) at about day 3 and so in all nine eligible cohorts (282 patients), the pooled value over the six unchanged (post hoc; Methods). What sets class II apart is not the size of the divergence, which gene sets matched for expression, variability, and admission deficit also reached (registered; Fig. 2i), but its direction: a lead of the loading transcripts in every cohort was rare among matched gene sets and appeared in one of six divisions of other gene programs (post hoc; Fig. 2i). Estimated cell proportions did not account for the early lead, which adjustment by two deconvolution methods changed little; the later change kept its direction, with intervals that included zero before and after adjustment (stamped; Fig. 2j).

### Stimuli and treatment act unequally on the two arms

Defined stimuli and a randomized drug moved the two arms unequally, interferon-γ and hydrocortisone acting more on the structural chains and lipopolysaccharide more on the loading machinery (Fig. 3). In monocytes of 363 healthy donors,^29^ interferon-γ raised structural RNA about three times as much as loading RNA and lowered balance in 361 (Fig. 3a), whereas lipopolysaccharide lowered balance by reducing loading RNA while CIITA fell (Fig. 3b, c). In patients the picture differed: at sepsis recognition in the registered cohort, the interferon-γ score rose with level (ρ 0.49) and not with balance (ρ −0.03; Fig. 3d), and at a given value of the other arm it leaned toward the loading machinery, which neither cell scores nor severity explained (post hoc).

**Fig. 3.**
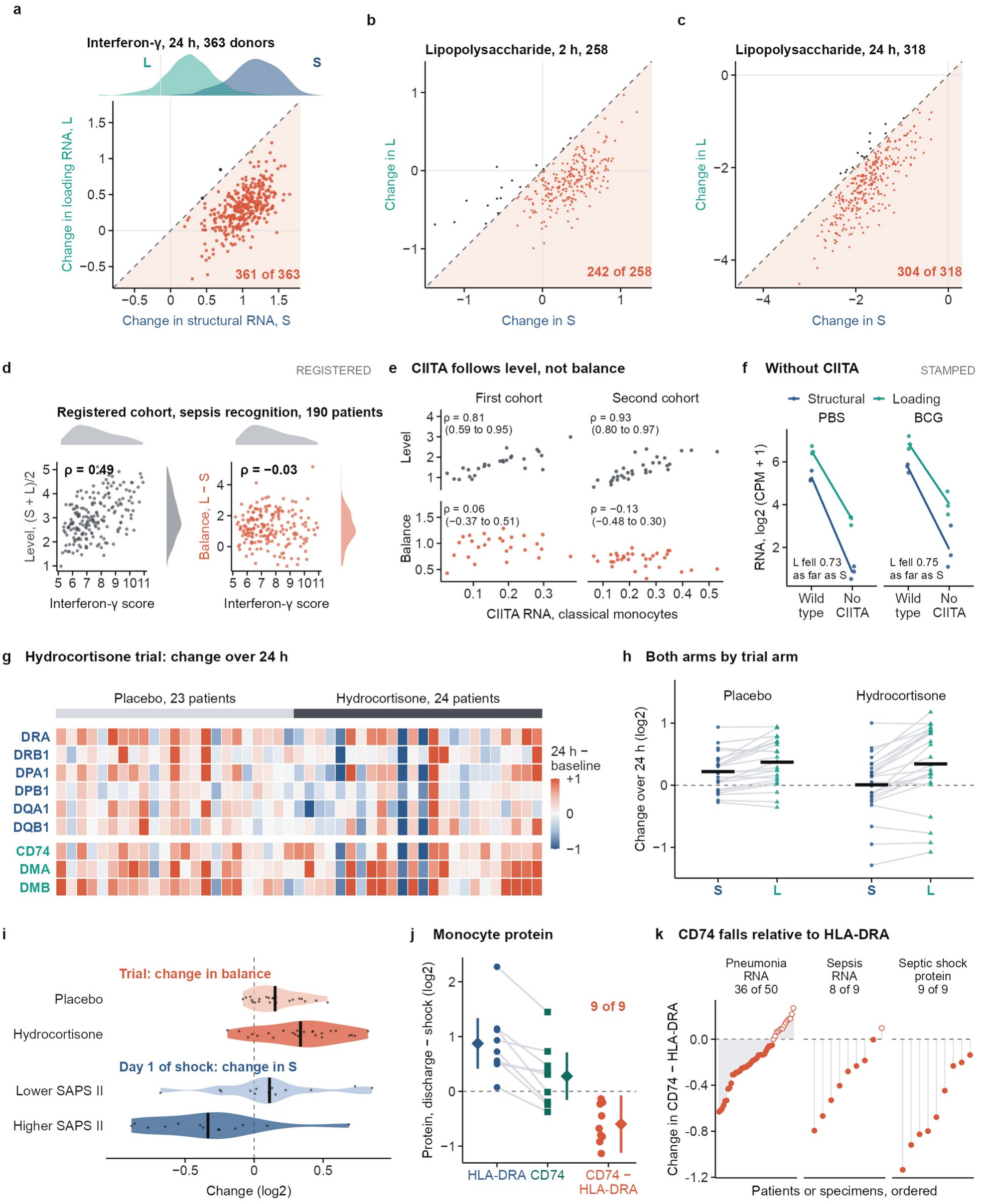
Stimuli and treatment act unequally on the two arms. (a) Paired change in S and L after interferon-γ for 24 hours in monocytes of 363 donors; below the diagonal (shaded), balance fell (361 donors). Above, distributions of the change in S (blue) and L (teal); mean change S +1.02, L +0.32 (log2), balance −0.70. (b, c) Lipopolysaccharide for 2 hours (258 donors; balance −0.45, fell in 242) and 24 hours (318; −0.62, fell in 304). (d) Registered cohort (osf.io/43yck), 190 patients sampled within 24 hours of sepsis recognition: interferon-γ score (mean of GBP1, GBP2, GBP4, GBP5, STAT1 and IRF1) against level (Spearman ρ 0.49, 0.37 to 0.60) and against balance (ρ −0.03); margins, distributions. (e) CIITA RNA against level and balance in classical monocytes of two single-cell sepsis cohorts (26 and 32 donors); partial rank correlations with 95% intervals. (f) Sorted mouse MB49 tumor cells, wild type or lacking CIITA (three mice per group, treated with saline or BCG): structural and loading RNA per mouse; lines join group means; the fall in L was 0.73 (0.69 to 0.77) and 0.75 (0.58 to 0.92) of the fall in S (prespecified threshold, 0.9). (g) Change over 24 hours in the nine class II transcripts of 47 patients with septic shock randomized to placebo (23) or hydrocortisone (24). (h) The same patients: change in S and in L per patient; bars, arm means. (i) Change in balance by trial arm (hydrocortisone minus placebo, 0.18, 0.05 to 0.32) and change in S on the first day of septic shock by SAPS II stratum (14 and 14 patients) in a second series; bars, means. (j) HLA-DRA and CD74 protein in paired monocyte proteomes, septic shock to discharge (nine specimens); CD74 fell relative to HLA-DRA in all nine (exact p = 0.004); diamonds, means with Welch intervals. (k) Change in CD74 relative to HLA-DRA in CD14 monocyte RNA after pneumonia (admission to 1 month), in classical monocyte RNA from acute sepsis to convalescence, and in monocyte proteomes from septic shock to discharge, each on its own scale; filled, fell.

CIITA tracked level and not balance in classical monocytes of two sepsis cohorts (Fig. 3e).^22,30^ The loading arm also depended less on CIITA: in sorted mouse tumor cells lacking CIITA,^31^ loading transcripts fell about three-quarters as much as structural chains (stamped before the data were downloaded; Fig. 3f).

In a randomized trial of hydrocortisone in septic shock,^32^ structural RNA rose over 24 hours with placebo but not with hydrocortisone, whereas loading RNA rose in both arms (Fig. 3g, h), so hydrocortisone raised balance relative to placebo (0.18, 0.05 to 0.32; Fig. 3i). Two further randomized trials of a glucocorticoid, in burn shock and in dengue, did not replicate this. Severity also pressed the structural chains: on the first day of septic shock they fell more in patients with higher SAPS II scores (Fig. 3i).^33^

The shift was also visible in protein: CD74 fell relative to HLA-DRA in all nine monocyte specimens from septic shock to discharge, as RNA did in most patients (Fig. 3j, k).^34^ A second proteome, of mononuclear cells in COVID-19, did not repeat it.

### Loading leads early and structural chains gain later

In IMMERSE and ANEMONES, sampled at entry to intensive care, at day 5, and at discharge,^20,35^ loading transcripts first gained on the structural chains and then lost ground: balance rose and then fell in 14 of 26 and 14 of 25 patients (Fig. 4a, b). The rise from entry to day 5 excluded zero in each cohort, although with only two cohorts the interval of their pooled estimate is wide (Supplementary Fig. 5B), and it was also present when all patients sampled at day 5 were counted, not only those who reached discharge (Fig. 4c). Both gene groups kept rising throughout; what changed was which of them gained more (Fig. 4d). This course held with four distinct samples in IMMERSE (in ANEMONES the interval included zero; Supplementary Fig. 7A) and in one series sampled within the first days.33

**Fig. 4.**
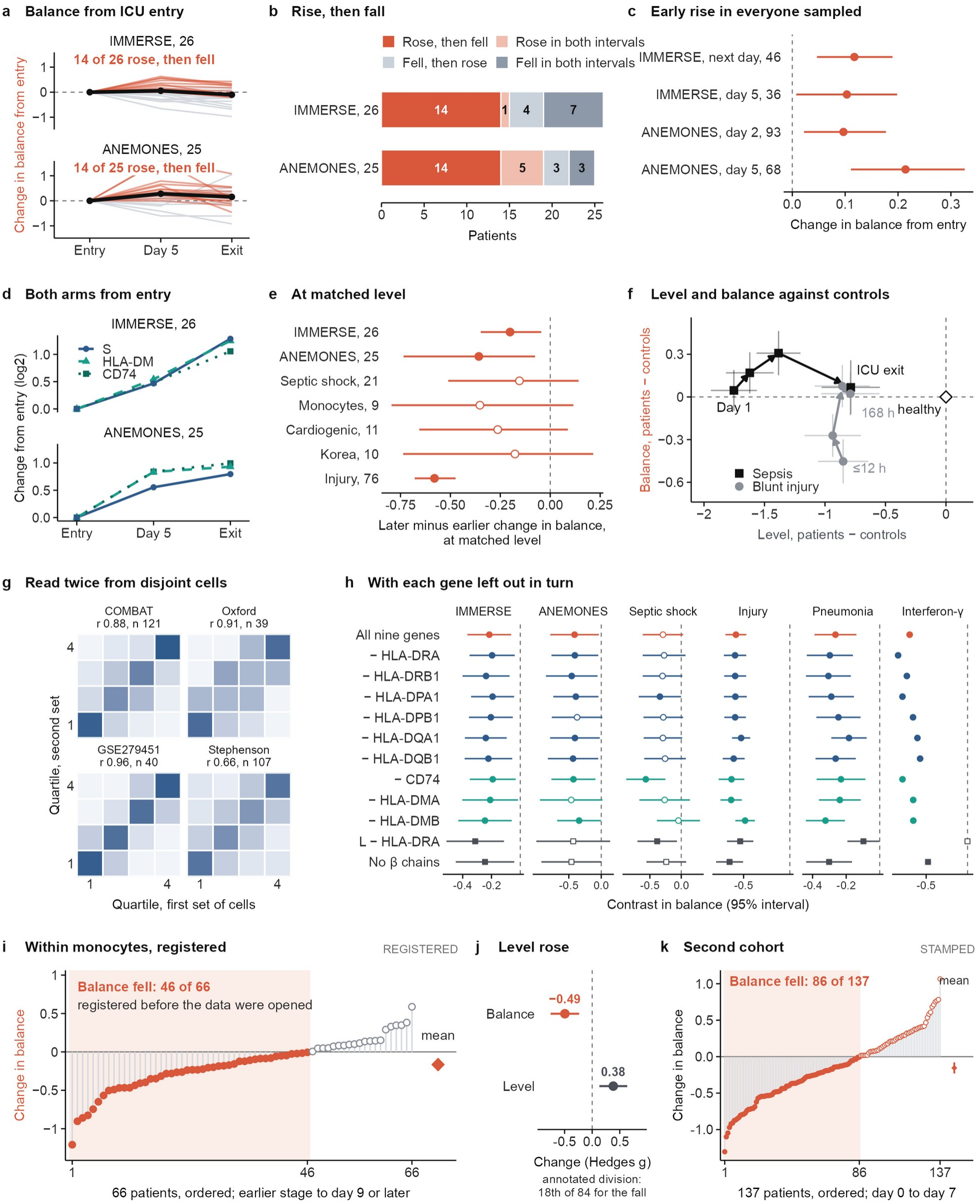
Loading leads early and the structural chains gain later, also within monocytes. Intervals are 95%. (a) IMMERSE (26 patients) and ANEMONES (25), sampled at ICU entry, day 5 and exit: change in balance from entry, one line per patient; coral, a rise then a fall (14 of 26 and 14 of 25); black, mean. (b) The same patients by the direction of balance over the two intervals; coral, a rise then a fall. (c) Change in balance from ICU entry in every patient sampled at the protocol days of the same two cohorts, not only those who reached discharge. (d) The same patients: mean change in S, HLA-DM and CD74. (e) Later-interval minus earlier-interval change in balance at matched level in seven three-sample series; filled, interval excludes zero. (f) Level and balance minus healthy controls of the same series (Welch intervals) in sepsis (ANEMONES; 30 controls) and blunt injury (37 controls); arrows follow time. (g) Quartiles of two adjusted readings of the balance from disjoint sets of monocytes in four single-cell cohorts; darker tiles contain more participants; r, partial correlation. (h) Six within-person contrasts in balance (means) with all nine genes, without each gene in turn, with HLA-DRA alone as the structural term, and with the three α-chain genes alone: later-interval minus earlier-interval change in four three-sample series (26, 25, 21, and 76 participants), change to 1 month in pneumonia (50), and change after interferon-γ in monocytes of healthy donors (363); filled, interval excludes zero. (i) Registered test (osf.io/wxyca): change in balance in blood monocytes of 66 patients with COVID-19, earlier stage to day 9 or later; balance fell in 46; Hedges g −0.49 (−0.75 to −0.24), one-sided p = 6.6 × 10⁻⁵; diamond, mean. (j) The same registered test: change in balance and in level (Hedges g); the annotated division of the nine genes ranked 18th of the 84 possible three-versus-six divisions for the fall. (k) Mononuclear phagocytes of a second COVID-19 cohort, day 0 to day 7: balance fell in 86 of 137 patients; diamond, mean (−0.15, −0.23 to −0.08).

Against healthy controls of the same series, balance in ANEMONES was raised on days 2 and 5; at discharge from intensive care its interval included zero, which does not show equivalence, while level was still below that of controls (Supplementary Fig. 8A).^35^ After blunt injury, balance lay within a margin of ±0.5 control SD by 168 hours, while level stayed low (post hoc; Supplementary Fig. 8B).^37^

Balance was not a function of level. In the 116 patients with blunt injury, the level barely moved while its parts moved in opposite directions (Fig. 1f), so one value of the level can stand for different states, and at matched level the later-minus-earlier contrast in balance was negative on average in all seven three-sample series (Fig. 4e). On the level–balance plane, sepsis moved mainly along level and injury mainly along balance (Fig. 4f). The balance is not a difference of two noisy means: read twice from disjoint sets of monocytes of the same specimen, in four single-cell cohorts, the two readings agreed (Fig. 4g; Supplementary Fig. 9A).^22,30,38,39^ Each contrast kept its sign with any one gene left out (Fig. 4h).

A test registered before the data were opened (osf.io/wxyca) found the later fall within blood monocytes of an independent COVID-19 cohort:^40^ from the nearest earlier stage to a patient’s last stage of sampling, day 9 or later, monocyte balance fell (Hedges g −0.49, −0.75 to −0.24), in 46 of 66 patients, while level rose (Fig. 4i, j). The annotated division of the nine genes ranked 18th of the 84 possible three-versus-six divisions (Table 1). In mononuclear phagocytes of a second COVID-19 cohort,^41^ balance fell from day 0 to day 7 in 86 of 137 patients (stamped; Fig. 4k).

### The clinical assay reads the level

The two axes related differently to the protein that clinicians measure (Fig. 5). In paired classical-monocyte samples of nine adults with sepsis, changes in surface HLA-DR tracked changes in transcript level (ρ = 0.88, 95% interval 0.42 to 0.98), whereas for changes in balance the interval included zero (Fig. 5a; Supplementary Fig. 10);^22^ at a given change in level, surface HLA-DR did not register the change in balance (nine patients; stamped; Fig. 5b, c). In 60 patients with bacteremia, changes in whole-blood HLA-DRA RNA between visits followed changes in monocyte surface HLA-DR (post hoc; Fig. 5d).^1^ In 212 patients of a second COVID-19 cohort, surface HLA-DR likewise followed level far more closely than balance (standardized coefficients 0.65 and 0.18), but the two criteria fixed beforehand for its not registering balance were not met. With the two arms entered in place of the two axes, its change lay with the loading transcripts and not with the structural chains; because the two changes were closely correlated and the coefficient of balance did not hold without the three most polymorphic chains, this division is imprecise (stamped; Fig. 5e). In single classical monocytes of 36 samples, surface HLA-DR followed transcript level and, at a given level, balance only weakly (coefficients 0.67 and −0.06; stamped; Fig. 5f–h).

**Fig. 5.**
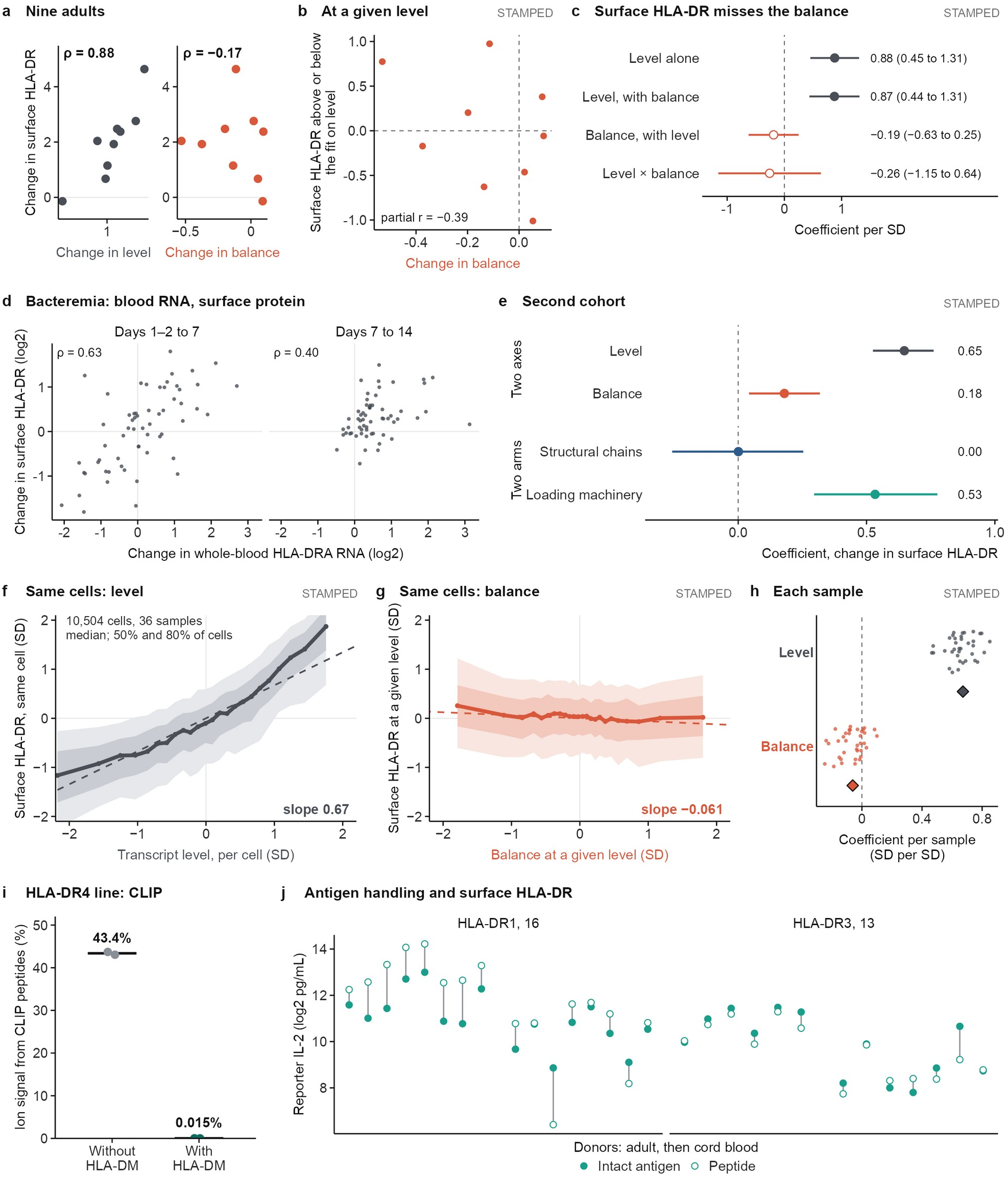
Surface HLA-DR follows the level of the pathway. Intervals are 95%. (a) Nine adults, classical monocytes, acute sepsis to convalescence: change in surface HLA-DR against change in level (Spearman ρ 0.88, 0.42 to 0.98) and in balance (−0.17, −0.75 to 0.56). (b) The nine adults of a: surface HLA-DR above or below its least-squares fit on the change in level, against the change in balance (partial r −0.39). (c) The same patients: coefficients per SD for level alone, for level and balance in one model, and for their product (description only); filled, interval excludes zero. (d) Whole-blood HLA-DRA RNA and monocyte surface HLA-DR between successive visits in 60 patients with bacteremia (log2 fold changes);^1^ Spearman ρ. (e) Second COVID-19 cohort (212 patients, 434 intervals): standardized coefficients of the change in surface HLA-DR on the changes in level and balance, and on the changes in the two arms. The two criteria fixed beforehand for surface HLA-DR not registering balance were not met, and the changes in the two arms were correlated at 0.92. (f–h) Classical monocytes of the data set of a, cell by cell (GSE216009; 10,504 cells of the 36 samples with at least 50 cells; within-sample regressions on standardized level and balance): surface HLA-DR against level (f) and against balance at a given level (g), with cells in 24 groups of equal size (line, median; bands, the middle 50% and 80% of cells; dashed, pooled coefficient, 0.67, 0.65 to 0.70, and −0.061, −0.087 to −0.035), and the coefficient of every sample (h; diamonds, random-effects estimates). (i) Published data, re-read: share of ion signal from CLIP-containing peptides in an HLA-DR4 cell line without and with HLA-DM (two cultures each).^9^ (j) Published data, re-read: reporter IL-2 response to intact antigen and to supplied peptide in primary monocytes of adults and cord blood (16 HLA-DR1 and 13 HLA-DR3 donors), ordered by surface HLA-DR within group; partial correlations given surface HLA-DR and developmental group, 0.77 and 0.70.^42^

What the assay cannot show is indicated by published data, re-read here: adding HLA-DM to an HLA-DR4 line almost abolished CLIP-containing peptides, and in primary monocytes of an HLA-DR1 system the response to intact antigen, which needs processing in the presenting cell, separated from the response to supplied peptide independently of surface HLA-DR, though not in an HLA-DR3 system (Fig. 5i, j; Supplementary Fig. 11).^9,42^ This was not measured in patients.

### Level carries the risk of death

Level carried the risk of death (Fig. 6). In nine cohorts with 1,548 patients,^24,26,43,44^ a lower level at the first sample went with death (odds ratio per SD 0.68, 0.59 to 0.79), independently of cell-type and inflammatory scores, whereas balance did not (stamped; Fig. 6a). Two registered tests confirmed the risk carried by level. In 190 patients sampled within 24 hours of sepsis recognition in the emergency department, whose course was adjudicated after discharge and whose outcome had never been related to class II (osf.io/43yck), a lower level went with an adverse course, chronic critical illness or early death (0.54, 0.37 to 0.80), also after adjustment for severity and for estimated cell proportions. In three cohorts never opened by the study (381 patients, 64 deaths; osf.io/wmrus), level again carried the risk (0.53, 0.39 to 0.73; Fig. 6a; Table 1).

**Fig. 6.**
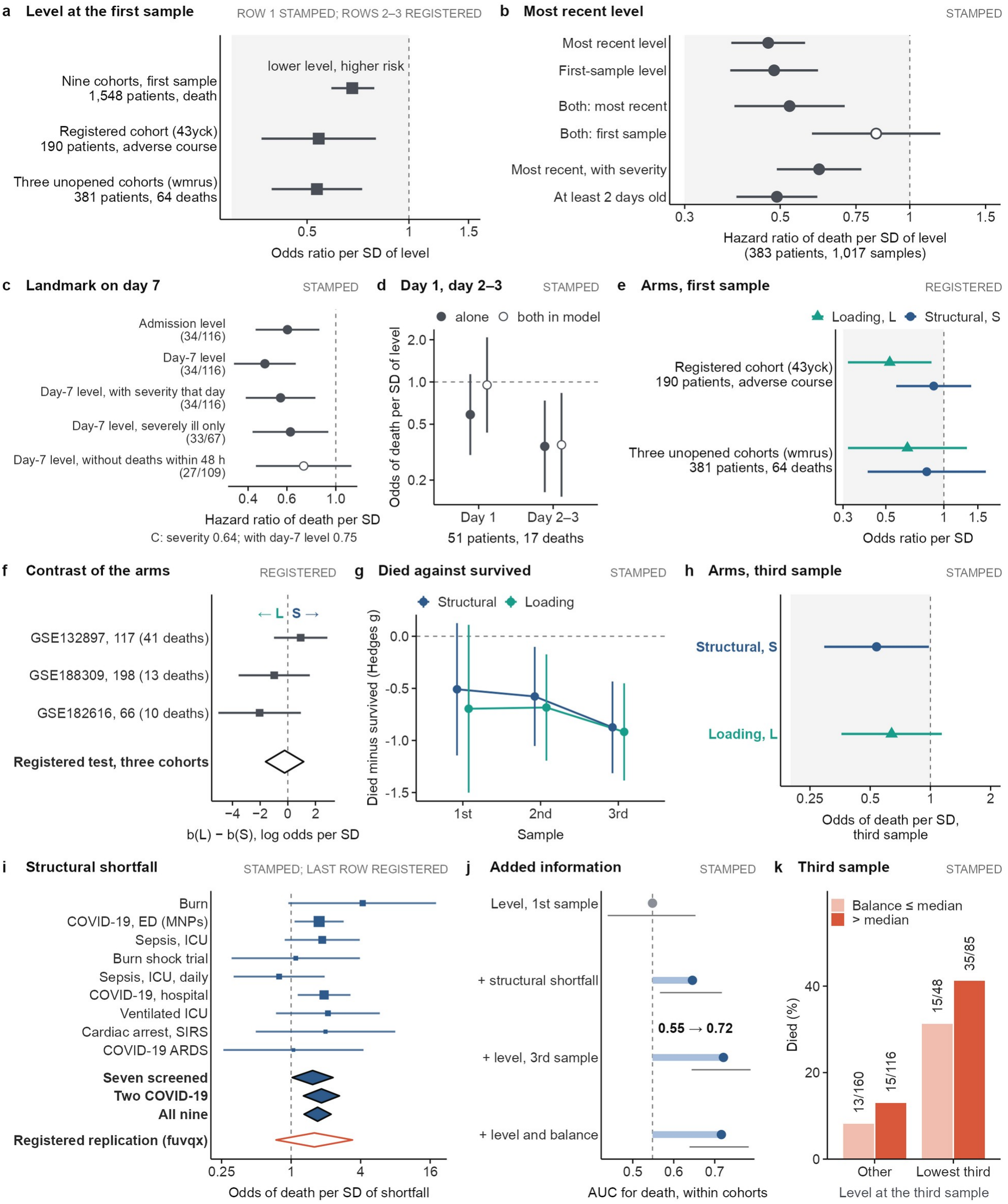
Level carries the risk of death, and structural recovery falls short in those who die. Intervals are 95%. (a) Lower level and death or adverse course, odds ratio per SD: nine cohorts at the first sample (1,548 patients); registered cohort (osf.io/43yck; 190 patients, adverse course); three unopened cohorts (osf.io/wmrus; 381 patients, 64 deaths). (b) External COVID-19 cohort (383 patients, 70 deaths, 1,017 samples): hazard ratio of death per SD of level as a time-varying covariate; open, interval includes 1. (c) The same cohort at a fixed landmark on day 7 (116 patients, 34 later deaths): hazard ratio per SD of the admission level and of the day-7 level; C, Harrell’s concordance. (d) Septic shock series (51 patients, 17 deaths): odds of death per SD of the level on day 1 and on day 2 or 3, alone (filled) and together (open). (e) Both arms at the first sample in one model, odds ratio per SD: registered cohort (L 0.52, 0.32 to 0.86; S 0.89, 0.57 to 1.39); three unopened cohorts (cohort terms; L 0.65, 0.32 to 1.32; S 0.82, 0.40 to 1.65). (f) Registered contrast of the arms in the unopened cohorts (osf.io/wmrus), b(L) − b(S) in log odds per SD: diamond, registered test (−0.23, −1.61 to 1.15; power 0.16 for the expected effect); squares, single cohorts (secondary). (g) Died minus survived (Hedges g) in S and L at the three samples of seven cohorts with recorded deaths. (h) Both arms of the third sample in one logistic model with cohort terms and the first-sample level (409 patients, 78 deaths): odds of death per SD. (i) Odds of death per SD of the shortfall of structural recovery in nine cohorts with three samples (406 patients, 78 deaths); diamonds, random-effects estimates; open coral diamond, registered replication (osf.io/fuvqx; 57 patients, 12 deaths). (j) Within-cohort area under the curve for death (409 patients, 78 deaths): first-sample level, then with the shortfall, the third-sample level, or that level and balance. (k) Deaths at the third sample by level (lowest cohort third or not) and balance (above the cohort median or not).

A later level carried more than the first. In an external cohort of 383 patients hospitalized with COVID-19,^45^ with level as a time-varying covariate, the most recent value went with death (hazard ratio per SD 0.47, 0.38 to 0.57), also beyond that day’s severity; it added to the first value, which added nothing to it (stamped; Fig. 6b). At a fixed landmark on day 7, a lower level went with later death (stamped; Fig. 6c; Supplementary Fig. 12A), and in a septic shock series from the group that reported surface HLA-DR in 1,023 patients,^3,46^ the level on day 2 or 3 went with death whereas that of day 1 added nothing (stamped; Fig. 6d).

At sepsis recognition in the registered cohort the loading machinery, not the structural chains, carried the risk (Fig. 6e), against the direction the registration had stated for this sample (Table 1). In the three unopened cohorts the registered primary contrast pointed the predicted way, the loading arm again carrying more of the risk than the structural chains, but at 16% power for the expected effect it was too small to decide (Fig. 6e, f).

At the third sample, in the nine cohorts with three samples and recorded deaths, the odds ratio per SD with both arms in one model was 0.54 (0.29 to 0.98) for the structural chains, which went with death, and 0.64 (0.36 to 1.14) for the loading transcripts, which pointed the same way (stamped; Fig. 6h); the gaps between those who later died and survivors, sample by sample, are in Fig. 6g. Patients whose structural chains rose less than expected from their first two samples died more often: the odds of death rose by 1.70 per SD of the shortfall (1.30 to 2.22; stamped), in the same direction in eight of the nine cohorts (Fig. 6i; Supplementary Data 2). A registered replication in three cohorts held out from that question pointed the same way with an interval that included 1 (1.59, 0.74 to 3.40; Fig. 6i; Table 1).

In the 409 patients of these nine cohorts, all alive at the third sample, the first-sample level barely separated those who later died within cohorts (area under the curve 0.55), whereas the third-sample level did (0.72; stamped; Fig. 6j). Together, the two axes set apart a group at high risk: at the third sample, a level in the lowest third of the cohort together with a balance above its median marked a fifth of the patients (85 of 409), who carried 35 of the 78 deaths (stamped; Fig. 6k). Most of this separation came from level: within its lowest third, a high balance pointed the same way without excluding chance, and balance added nothing to the third-sample level (area under the curve 0.72 with and without it; odds ratio of balance at a given level 1.11, 0.67 to 1.83; stamped).

### The balance moves with the clinical course

Together, the two axes moved with the direction of the clinical course. When pairs of consecutive samples were classified by fixed thresholds (stamped), pairs in which level fell while balance rose coincided with worsening in moderately ill patients of the external cohort (6 of 16, against none of 13 in the opposite state), and in a second COVID-19 cohort^41^ only pairs in the opposite state improved (30 of 142, against none of 43; Fig. 7a). Between consecutive samples, balance rose with worsening in four series (post hoc) and fell with improvement in the second COVID-19 cohort. In the external cohort both arms fell with worsening and rose with improvement; with worsening the structural chains fell further, so that balance rose, whereas with improvement the two arms rose almost together (stamped; Fig. 7b).

**Fig. 7.**
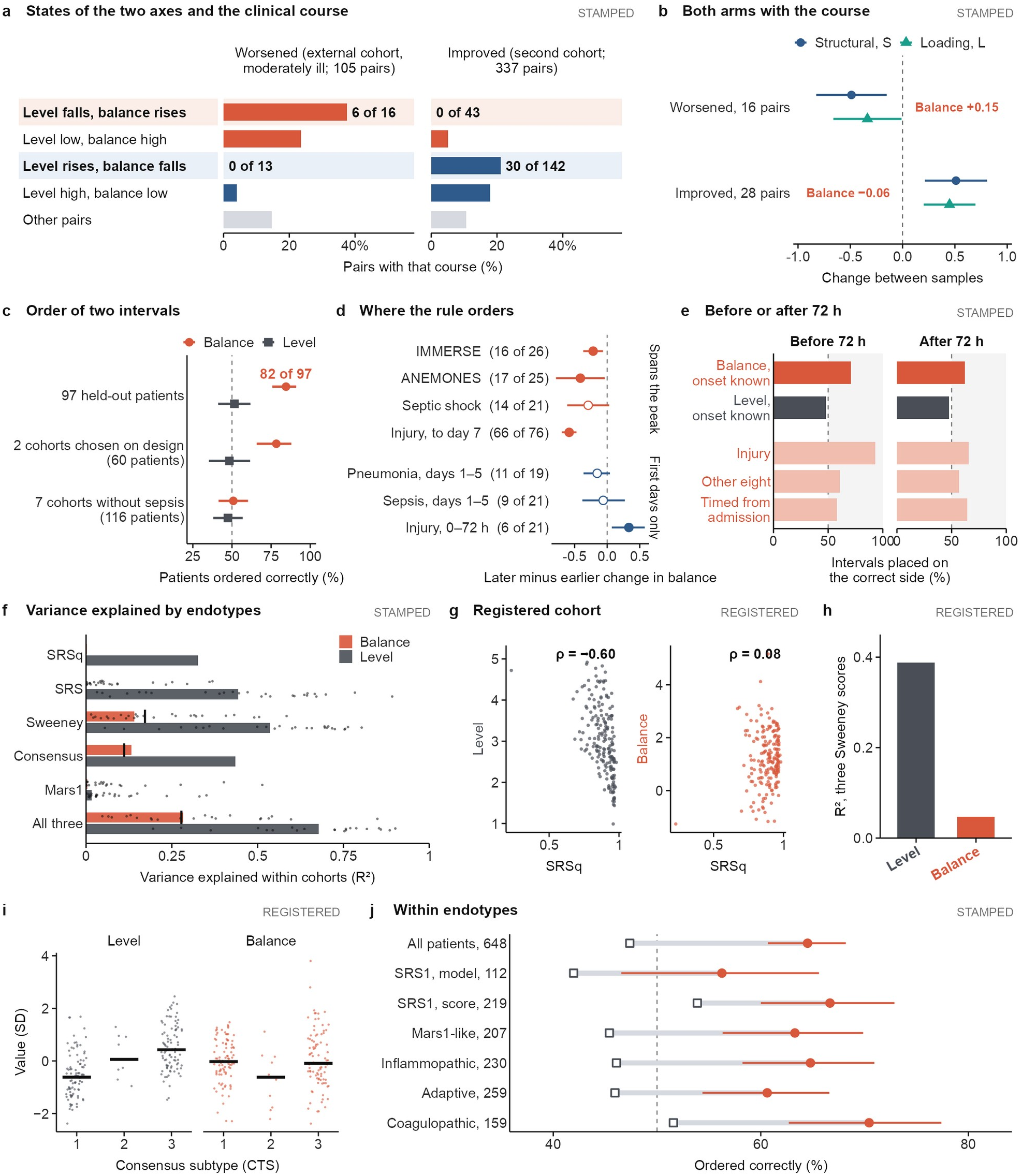
The balance moves with the clinical course and is not another endotype. Intervals are 95%. (a) Pairs of consecutive samples classified by both axes with fixed thresholds: share of each state’s pairs coinciding with worsening (moderately ill patients of the external cohort, 105 pairs) or improvement (second COVID-19 cohort, 337 pairs). (b) External cohort: mean change in structural (S) and loading (L) RNA between consecutive samples with worsening (16 pairs) or improvement (28 pairs). (c) Patients whose two intervals were ordered correctly, by balance and by level, by a rule fitted in IMMERSE and ANEMONES and held fixed: 97 held-out patients with septic shock or injury, 60 of two cohorts chosen on design, and 116 of seven cohorts without sepsis; exact intervals. (d) Later-interval minus earlier-interval change in balance in four series whose intervals span the peak of balance and in three sampled only within the first days; in parentheses, patients ordered correctly; filled, interval excludes zero. (e) Intervals placed before or after 72 hours from onset by the direction of change, without fitting (a rise read as before): balance and level in the nine cohorts with a known onset (283 patients; balanced accuracy 0.67, 0.62 to 0.71, against 0.48), and balance in blunt injury, the other eight of these cohorts and 21 cohorts timed from admission (0.61, 0.57 to 0.65). (f) Variance of level and of balance at the first sample explained by each endotype score, pooled within cohorts (26 adult cohorts, 707 patients; SRSq, 24 cohorts and 624; consensus subtypes, 17 and 426); dots, single cohorts where stored; ticks, values expected without association. (g–i) Registered cohort (osf.io/43yck; 190 patients at sepsis recognition): SRSq against level (ρ −0.60, −0.69 to −0.50) and balance (ρ 0.08, 90% interval −0.05 to 0.20) (g); variance explained by the three Sweeney scores, 0.388 for level and 0.047 for balance (h); standardized level and balance by consensus subtype (91, 10 and 89 patients; Kruskal–Wallis p = 2 × 10⁻¹² and 0.14) (i); bars, medians. (j) Samples ordered correctly by balance (filled; exact intervals) and by level (open), in all 648 patients and within each endotype.

A rule fitted in IMMERSE and ANEMONES and then held fixed recovered the concealed order of a patient’s two intervals from the direction of balance in 82 of 97 held-out patients with septic shock or injury, against 50 from level (post hoc; Fig. 7c; Supplementary Fig. 13). In two independent cohorts chosen on design alone, of ventilated adults^47^ and of adults hospitalized with influenza,^48^ it ordered 47 of 60. It did not carry further: in seven cohorts without sepsis, timed from enrollment,^49–55^ it ordered 59 of 116, near chance (Fig. 7c; Supplementary Fig. 14), and it did no better than chance in three cohorts sampled only within the first days (Fig. 7d).^56–58^ Why the rule did not carry to these cohorts is not established (Discussion).

Without any fitting, where the onset of illness or injury was known (nine cohorts, 283 patients), balance mostly rose in intervals before 72 hours and fell in those after it (balanced accuracy 0.67, 0.62 to 0.71), whereas the direction of level did not differ (stamped; Fig. 7e).

Balance is not another endotype. Across 26 adult cohorts (707 patients), the Sweeney scores^27^ explained half of the variance of level between patients and the quantitative sepsis response signature,^24,25^ computable in 24 of the cohorts, a third, whereas neither explained balance beyond chance, and the consensus subtypes^28^ read it only weakly (stamped; Fig. 7f). In the registered emergency-department cohort, balance was again not explained by the endotypes (Fig. 7g–i; Table 1). Within every endotype, balance ordered a patient’s samples better than level (stamped; Fig. 7j).

### Change within monocytes and cell redistribution

The shift in balance arose within monocytes as well as from changes in which cells circulate, which whole-blood RNA mixes (Fig. 8). Dividing each change in balance between cell proportions and expression within cell types placed the early rise within cells, in sepsis^59^ and after injury^60^ (Fig. 8a). Once blood cell shares were removed, a change within cells remained in the early rise, with worsening and with improvement in one cohort each, and in the convalescent fall (Fig. 8b; Supplementary Fig. 15D). With expression inside each cell type held fixed, the changing cell proportions alone predicted a steady fall: they could not give the early rise, though they accounted for about half of the later fall in whole blood (stamped; Fig. 8c; Supplementary Methods).

**Fig. 8.**
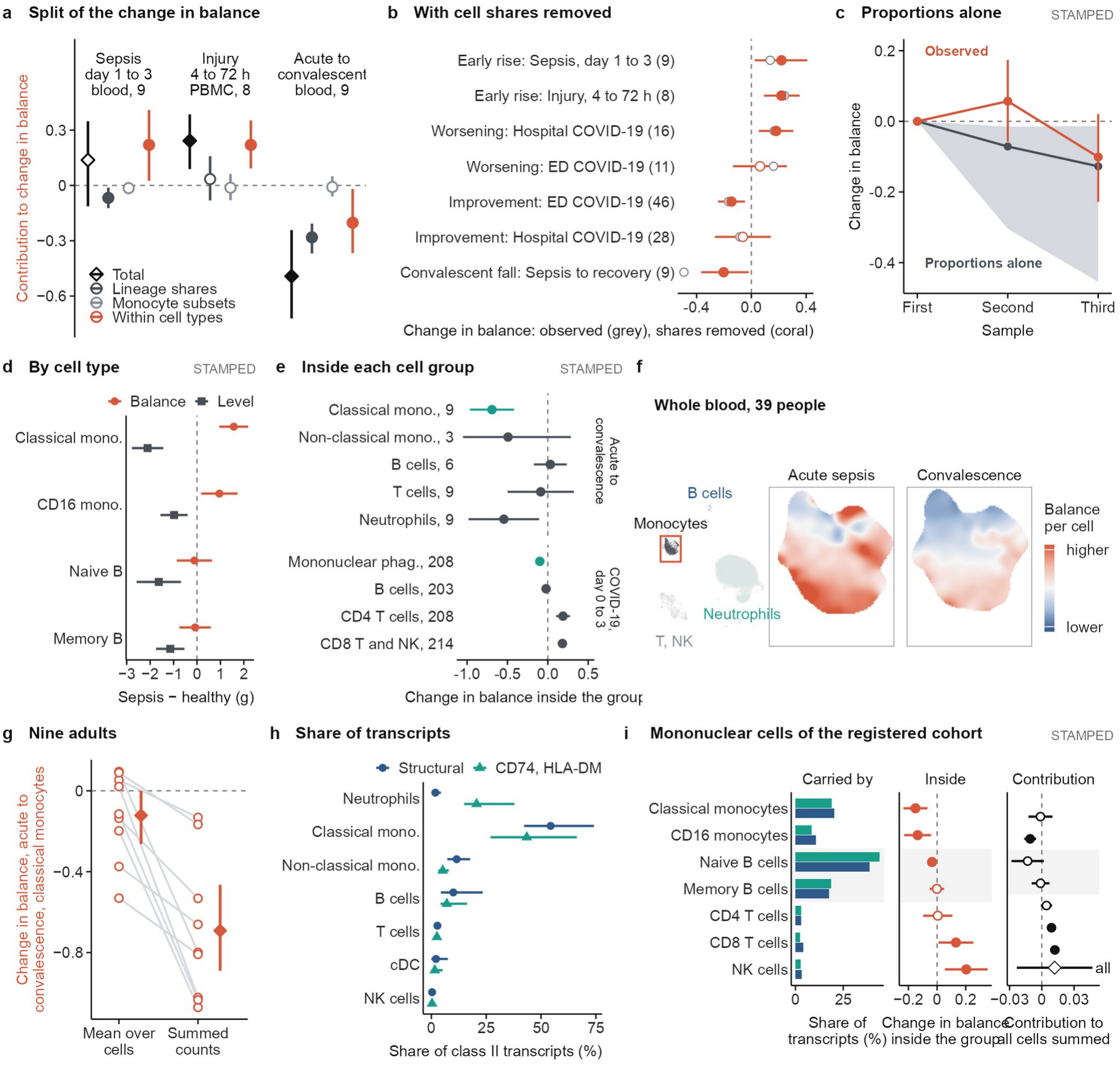
The shift arises within monocytes as well as from which cells circulate. Intervals are 95%. (a) Change in balance split into lineage shares, monocyte subset shares and expression within cell types: sepsis, day 1 to 3 (whole blood, 9 patients); injury, 4 to 72 hours (mononuclear cells, 8); acute sepsis to convalescence (whole blood, 9). (b) Change in balance as observed (grey) and after removing blood cell shares (coral; patient-bootstrap intervals), by interval and course; filled, interval excludes zero. (c) Twenty-six patients of IMMERSE with three samples: change in balance from the first sample as observed (coral) and as predicted from cell proportions alone, with expression inside each cell type held fixed (line, median; band, range across patients). (d) Sepsis minus healthy donors (Hedges g) by cell group in three single-cell collections annotated by one rule that excluded the class II genes, CD74 and CIITA (134 adults; random effects). (e) Change in balance inside each cell group, from acute sepsis to convalescence and from day 0 to day 3 of COVID-19, for patients with at least 20 cells of the group at both samples (number after each label; counts summed by cell group); teal, monocytes. (f) Whole blood of 39 people (48 samples; GSE216009) in the embedding deposited with the data; box, classical monocytes, enlarged for the nine patients sampled in acute sepsis (2,445 cells) and convalescence (3,273); color, the mean balance of neighbouring cells (Gaussian kernel; counts summed per cell). Display only; the estimates are in g. (g) Change in balance within classical monocytes of the nine patients, as the mean over cells (the primary measure; −0.12, interval crossing zero) and from summed counts (−0.69, all nine), post hoc; diamonds, means. (h) Share of structural (circles) and loading (triangles) transcripts carried by each cell group in whole blood of 26 patients with sepsis (medians, interquartile ranges). (i) The cohort of Fig. 4i, every mononuclear cell annotated (76 donors): share of S and L transcripts per cell group, change in balance inside it and contribution to the change of all cells summed (diamond); shaded, B cells.

In three single-cell collections annotated by a rule that excluded the class II genes (134 adults, about one million cells),^30,38,61^ the difference in balance between sepsis and health lay inside classical and CD16 monocytes, whereas B cells lost level with balance unchanged (stamped; Fig. 8d). Over time, too, balance fell inside monocytes, and inside neutrophils, but not inside lymphocytes (stamped; Fig. 8e).

From acute sepsis to convalescence in nine adults,^22^ cell shares and change within monocytes each carried about half of the fall in whole blood (Fig. 8a). Within their classical monocytes the fall recurred in all nine when counts were summed by cell type (mean change −0.69), but the primary measure, the mean over single cells, gave −0.12 with an interval that crossed zero (Fig. 8f, g). In bulk blood, the contrast remained after adjustment for cell-type scores in two of three cohorts (Supplementary Fig. 16C, E). Neutrophils supply a fifth of loading transcripts but almost no structural transcripts (Fig. 8h).

In the cohort of the registered test, the fall held in cells annotated as CD14 monocytes and was not seen when all mononuclear cells, one in seven of them monocytes, were summed. Annotating every mononuclear cell of that cohort by the same rule showed why: B cells carry more than half of the class II transcripts and did not change (stamped; Fig. 8i).

## Discussion

Recovery of an immune program is not a simple reversal of suppression. HLA-DR, monitored as one number for decades, is the mean of two arms that answer the same illness at different speeds. We first state what the cohorts show. The loading machinery leads in the first days and the structural chains gain ground later, as the registered tests found in whole blood (osf.io/ukn7d) and within monocytes (osf.io/wxyca; Table 1), after infection, injury, and burns. The balance marks where a patient is in the course: without any fitting, it mostly rose before 72 hours from onset and fell after it, which level did not show, and a fixed rule recovered the order of held-out patients’ samples, though not in cohorts without sepsis. Together with level it also went with the clinical course: pairs of samples in which level fell while balance rose more often went with worsening, and the opposite pairs with improvement.

Second, these observations support a reading of HLA-DR in which the two axes answer different questions. Level says how deep the illness is and carries the risk of death. The balance of the two arms, which is not another endotype (Fig. 7f–j) and separates states that share one HLA-DR value (Figs. 1f, g and 4e), shows two things that level does not: which arm a stimulus or drug has moved (Fig. 3) and where a patient is in the course, from the direction in which it changes (Fig. 7c–e). The same HLA-DR value therefore means different things with a different history, and a rise need not mean that both arms have recovered. In the trial of interferon-γ, HLA-DR rose without protection against pneumonia;^7^ in healthy monocytes interferon-γ raised the structural chains far more than the loading machinery, so a rise of this kind need not restore the pathway’s order, and in monocytes of patients with sepsis, interferon-γ ex vivo raised HLA-DR, HLA-DP, and HLA-DM protein, but CD74 was not among the proteins that rose.^6^ The trial itself implicated lymphoid deficits in the risk of infection;^7^ our reading is compatible with that conclusion and does not show that an incomplete pathway contributed. In the largest series, low values in the first days appeared to be an adaptation and only values that stayed low marked death;^3^ a single early value therefore cannot select patients for immune stimulation. Level, which surface HLA-DR follows, remains the measure of risk: its most recent value carried the risk of death, and a repeat measurement after the first days added to the admission value. At the third sample a low level with a high balance marked a fifth of the patients, who carried nearly half of the deaths, and most of this separation came from level (Fig. 6k). For trials that enrol on a low HLA-DR, the two axes may separate an early low value that can recover unaided from one that has stalled, which might help decide when to stimulate as well as whom, a possibility that remains to be tested.

The order rule did not carry to the cohorts without sepsis or to the two COVID-19 cohorts (108 of 219; Supplementary Methods), and the reason is not established. The rule assumes a single course that crosses a peak, whereas the course out of the acute phase can go two ways, so intervals that do not cross the peak, or patients who worsen as well as recover, may defeat it; confounding and differences between cohorts in illness, treatment, sample type, and platform may as well, and we could not separate these possibilities. This limits the rule and not the sequence itself: the early lead was present in all eight cohorts of the registered test and the later fall in 13 of the 15 cohorts of the fixed screen. Which way the balance moves, not a fixed order, marks where a patient is in the course. The endotypes do not carry this information: they say who a patient is, the balance where the pathway stands. More generally, any readout built from several components may hide a second axis; among the other gene programs examined here, one of six divisions showed the same pattern (Fig. 2i), so how general this is remains to be tested.

Third, the mechanism behind these observations is not established. Why should the arms recover in sequence? Structural chains are consumed one dimer at a time, whereas HLA-DM edits catalytically,^8^ so a cell rebuilding its surface may need more chains than editor; and the restriction of the shift to monocytes fits the promoters of CIITA, since B cells use promoter III alone,^15,62^ whereas monocytes add the myeloid promoter I.^13,14^ Our hypothesis is that the pathway carries its own history: past exposure resets how it responds, and a structural lag that shows late as a high balance is its trace. In one version the history acts downstream: a long, deep structural lag sets the loading capacity per cell low, as class II expression is set lower after endotoxin exposure,^19^ and a later fast structural rebound outruns it, so that the danger of a lag and the danger of a fast rebound are two stages of one process. In a competing version it acts upstream: past exposure blunts the chains’ response to the signals that drive them. The present data do not decide between them. With three sparse samples, a structural shortfall cannot separate chains that never caught up from chains that overshot and fell back between draws; the tests of the shape of the course that we specified in advance did not pass, and the registered test could not be evaluated for want of eligible patients (osf.io/jhcz5; Table 1; Supplementary Note 2).

For future cohorts and trials, Table 2 gathers a common reading of class II: level, how dangerous the illness is; balance, which arm a treatment has moved and where a patient is in the course. Both come from the same nine genes, with the code deposited; a five-gene reading kept the later fall and the ordering. The shift is read within monocytes, because a falling share of neutrophils lowers balance in whole blood. A protein panel within the CD14 monocyte gate at the same draw, with surface HLA-DR, CD74, HLA-DM and CLIP, would show what the pathway presents, because HLA-DM removes CLIP and edits the repertoire^8,9^ (Fig. 5i; Supplementary Fig. 11); across primary cells of four healthy donors, those with less HLA-DM relative to HLA-DR presented more CLIP (ρ −0.78, mainly between cell types; stamped).^63^ Table 2 also states four predictions (M1 to M4) and what would refute each; testing them needs dense serial samples with same-draw protein, from entry to the acute phase to beyond day 7.

**Table 2.** Reading class II in critical illness: definitions, readouts and tests. A research and reporting standard drawn from this study, not a clinical decision rule; values are from the sources given.

| **Block** | **Item** | **Specification** | **Source** |
|---|---|---|---|
| Definitions | Structural chains, S | Mean of HLA-DRA, HLA-DRB1, HLA-DPA1, HLA-DPB1, HLA-DQA1 and HLA-DQB1 | Methods |
| Definitions | Loading machinery, L | Mean of CD74, HLA-DMA and HLA-DMB | Methods |
| Definitions | Scale | Arrays: probes assigned to exactly one of the nine genes, averaged per gene on the log2 scale; RNA-seq: log2 counts (or transcripts) per million plus 1; single cells: the depositors' gene counts. No patient-specific HLA reference; HLA-DRB3 to HLA-DRB5 and HLA-DO excluded; a missing gene is left out, not entered as zero | Methods |
| Definitions | Level; balance | Level = (S + L)/2; balance = L − S, how far the loading machinery is ahead of the structural chains; changes are read within the same patient, later minus earlier sample | Methods; code deposited (Code availability) |
| Reduced transcript readout | Five genes | L from CD74, HLA-DMA and HLA-DMB; S from HLA-DRA and HLA-DPB1 | Supplementary Methods |
| Reduced transcript readout | What it kept | Correlation with the nine-gene change in balance 0.87 (0.83 to 0.90); later fall −0.20 (−0.36 to −0.05); 361 of 523 patients ordered, against 351 with nine genes; time-stamped before computing (data seen) | Supplementary Methods |
| Protein panel at the same draw | Gate and markers | CD14 monocytes: quantitative surface HLA-DR; surface and intracellular CD74; intracellular HLA-DM; surface CLIP; the nine transcripts from the same draw | Discussion |
| Protein panel at the same draw | Status | Not measured here: no participant contributed the balance, surface HLA-DR and a functional readout at the same visit | Discussion (limitations) |
| Predictions | M1 | A longer, deeper structural lag followed by a faster rebound precedes worsening. Needs: serial samples from entry to the acute phase to beyond day 7. Refuted if: with dense sampling, lag and rebound show no interaction with worsening | Discussion |
| Predictions | M2 | At the rebound, more surface CLIP and less surface HLA-DR relative to transcripts. Needs: the protein panel and the nine transcripts at the same draws. Refuted if: neither changes at the rebound | Discussion |
| Predictions | M3 | Where structural recovery falls short, CIITA recovers without the chains (upstream version) or with them before they fail (downstream version), also after interferon-γ-type stimulation. Needs: CIITA and the nine genes in serial samples and in stimulated cells of known history. Refutes the downstream version: CIITA recovers while the chains do not; refutes the upstream version: the chains rise with CIITA and then fall | Discussion |
| Predictions | M4 | A balance rise imposed by steroids (level holding) and one left by disease (level falling) carry different outcomes. Needs: treated and untreated patients with serial samples and recorded outcomes. Refuted if: outcomes do not differ between the two | Discussion |

This study has limitations. All data are publicly available (the raw reads of one cohort are under controlled access, and its processed values were used) and observational, and cohorts differ in recruitment, cell material, platform, and sampling times; the samples are sparse and mostly end by day 5 to 7, so a brief rise and fall between draws, or a rebound later in the course, would not be seen. Whole-blood RNA mixes cell types and need not track changes of monocyte surface HLA-DR over a few days; the decompositions within cell types rest on nine, eight, and nine patients, and protein support for the shift comes from one monocyte proteome. The outcome analyses were specified after the cohorts had been examined. No participant contributed the balance, surface HLA-DR, and a functional readout at the same visit, and transcripts cannot show whether HLA-DR is held inside the cell, as reported in septic shock;^18^ whether the order reaches the surface therefore needs protein measured at that visit, and the panel above is the direct test.

In sum, one HLA-DR value can stand for different states of the class II pathway. Reading its two arms separates how deep the illness is from where the pathway stands and which arm has moved, and offers an explanation for two observations that one number could not explain: that raising it did not protect, and that a low value means different things early and late. Whether the sequence reaches the cell surface, and whether it should change whom and when to treat, can now be tested.

## Methods

### Ethics

This study reanalysed only existing, de-identified data from published human cohorts, trials, and cell experiments and from one published mouse experiment; no participant was recruited and no sample was collected for it. The ethics approvals and consent procedures of the original studies are reported in their publications (Supplementary Table 1). Because only publicly available, de-identified data were analysed, no further ethics approval was sought.

### Cohorts and participants

We reanalyzed participant-linked clinical cohorts and published experiments in human cells. The unit for a clinical contrast was a person or a pair of visits from the same person. The unit for an experimental contrast was the biological preparation or donor specified by the source. Patient identifiers were scoped to each recruitment source. We preserved clinical labels, eligibility criteria, specimen type and the time origin used for each study. ICU entry, initiation of vasopressors and scheduled follow-up refer to different events. A healthy comparator, an infected patient without organ dysfunction and a patient in intensive care after sterile injury also provide different comparisons. We used within-source contrasts wherever participants had entered by different routes. Cohorts and accessions are listed in Supplementary Table 1.^1,20,22,32–35,37,64,65^

Age, sex, and other participant characteristics are reported in the primary studies. The influence of sex or gender was not analyzed, because individual-level data were unavailable in several sources and group sizes were small.

We used the released processed single-cell expression matrices of NGDC OMIX005600-01 (33 libraries; released 13 July 2024); the raw reads are under controlled access (BioProject PRJCA006118).^59^ Donor and visit assignments followed the released matrix names: 32 libraries from 12 participants had an assigned patient and visit, and the classical-monocyte analysis used the participants with evaluable paired visits. The original investigators reported written informed consent and approval by the Ethics Committee of Sir Run Run Shaw Hospital (20201014-39).

### Cohort table of GSE54514

For GSE54514^36^ (the daily sepsis series: 29 patients, 7 deaths, days 1 to 3) we used the non-normalized table of the record. The processed series matrix did not correspond to its sample identifiers: sex-specific transcripts (XIST and Y-linked genes) disagreed with recorded sex in 49 of the 87 samples used here (area under the curve 0.45) and in none with the non-normalized table (1.00), and the sex-transcript scores of the first and third samples of the same patient correlated across patients at −0.33 with the processed matrix and at 0.91 with the non-normalized table. The non-normalized table was matched to the samples by the array positions recorded in GEO and processed (probes with detection P < 0.005 in at least one column, negative values set to 0, log2(1 + signal), quantile normalization over all 163 columns). Every analysis reported here that includes this cohort was computed from this table with all other steps, inputs, code and seeds unchanged, under plans and scripts time-stamped before computing (22 and 23 December 2026; data seen), and again without the cohort (380 patients, 71 deaths in the nine-cohort analyses), with the exceptions listed in the Supplementary Methods; both sets of estimates are in Supplementary Data 2 (sheet ’Without GSE54514’). The registered analysis of recovered fractions (osf.io/ukn7d) was planned and run on the processed matrix; it excluded this cohort for want of an admission deficit, and with the non-normalized table the cohort meets the registered rule (post hoc; Results).

### Class II scores

Structural RNA (S) was the mean expression of HLA-DRA, HLA-DRB1, HLA-DPA1, HLA-DPB1, HLA-DQA1 and HLA-DQB1. Loading RNA (L) was the mean of CD74, HLA-DMA and HLA-DMB. We defined the level as (S + L)/2 and the balance as B = L − S. If M is the mean of the two DM chains, then B = (M − S) + (CD74 − M)/3. This identity allowed us to locate the contribution of each part on the same expression scale. A change in B required two measurements from the same patient. The double-chain DQ comparison required both DQA1 relative to DRA and DQB1 relative to DRB1 to increase. The heatmap in Supplementary Fig. 2C uses one patient order for all nine genes.

HLA-DRB1, HLA-DQA1, and HLA-DQB1 were taken as deposited. On arrays, the probes or probe sets that the platform annotation assigns to exactly one of the nine genes were averaged per gene on the log2 scale; in RNA-seq, gene-level counts, or transcripts summed per gene, from the depositors’ alignment to the reference genome were used as log2 counts per million (or transcripts per million) plus 1; in single-cell data, the depositors’ gene counts were used. No patient-specific HLA reference was used, and HLA-DRB3, HLA-DRB4, HLA-DRB5, and HLA-DO were not included. Allele-dependent efficiency of probes or alignment that is constant within a patient cancels in the paired changes analyzed here, and the later fall was recomputed without the most polymorphic chains (Supplementary Methods).

Missing members did not enter the score as zero. Arms were averaged within participant and specimen on the stated native RNA scale. Differences in follow-up minus acute scores used the same person on both sides.

### Paired analyses in intensive care cohorts

IMMERSE baseline was within 24 hours of ICU admission, with the nominal fifth-day visit allowed a ±1-day window. ANEMONES used day-one and day-five labels; exact elapsed hours were unavailable. All qualified sepsis pairs were retained.

### Interval-order model

For interval ordering, a concealed slot received one of two signed within-interval changes. Level was compared across slots as the difference divided by the sum of their absolute changes. A second feature averaged the signs of twelve differences between DM and structural-chain changes across slots. A conditional logistic model with no intercept and fixed ridge penalty (0.05) was fitted with equal total weight per development study. All development patients were distinct from the held-out series. The analysis addresses the order of observed intervals, not prospective prognosis.

### Severity and randomized treatment

For the clinical steroid comparison we used all available authenticated pairs in GSE106878, comparing within-person changes between assigned arms by HC3 regression and whole-person treatment-label permutation.

### Protein data

For the Örebro analysis we joined the original supporting tables by printed patient identifier and visit, retained positive paired readings, and computed log₂ fold changes from days 1–2 to 7±1 and from 7±1 to 14±2. Intervals came from 4,999 patient resamples. A post hoc sensitivity residualized both ranked changes on starting RNA and protein ranks and the original severity category. Separately, in the Oxford classical-monocyte series, we matched native pooled-count RNA changes to the measured HLA-DR antibody-derived tag change by donor. The surface measure was the mean across cells of log₂(1 + antibody count) at each visit. Least-squares models were refitted on the other eight patients for each held-out comparison. The contrast was assessed against simultaneous protein change.

For PXD023938 we re-read the 72 deposited spectral search files, applied the original charge-stratified 1% target-decoy PSM thresholds, removed ambiguous best matches, and pooled technical injections within specimens. Relative protein abundance was calculated from log2 spectral counts per million accepted target spectra. We required two gene-unambiguous peptides per component and specimen. The RNA and proteome cohorts contained different participants. The 95% interval for the difference between stage means of CD74 relative to HLA-DRA is a Welch interval; it does not use the pairing of specimens.

Published immunopeptidomes of an HLA-DR4 line with and without HLA-DM,^9^ proteomes and class II peptidomes of primary cells of four healthy donors,^63^ and a reporter assay of antigen presentation by primary monocytes^42^ were re-read as described in the Supplementary Methods.

### Perturbation and stimulation data

In monocytes of 363 healthy donors sampled before and after 24 hours of interferon-γ and after 2 and 24 hours of lipopolysaccharide,^29^ paired changes in S, L, level, and balance were computed on the depositors’ scale, with intervals from resampling donors. Sorted mouse tumor cells with and without CIITA^31^ were analyzed under rules time-stamped before computing, before any read was downloaded.

### Registered emergency department cohort

GEO GSE310929 holds whole-blood RNA-seq of 193 patients of an emergency-department sepsis cohort, drawn at enrolment within 24 hours of sepsis recognition, with the course adjudicated after discharge as rapid recovery, chronic critical illness or early death, as described by the study team. Counts of the 193 libraries were taken from the uniform ARCHS4 re-quantification;^66^ each gene was log2(counts per million + 1), and three control records were excluded, leaving 190 patients. The protocol, code and a simulated-data check were time-stamped (DigiCert, 11 December 2026, 22:04:44 GMT) and registered before the run (osf.io/43yck): logistic regression for the adjudicated course, with level tested first at one-sided 0.05 and the other outcome tests after it with Holm’s procedure. The results were time-stamped before they were read (22:27:43 GMT). Expression of this cohort had been read once before, for an unrelated comparison of lipid subtypes and without any outcome model; the registration declares this.

### External cohort with daily clinical records

Whole-blood RNA-seq of the Mount Sinai COVID-19 Biobank^45^ (GEO GSE215865; log2 counts per million) was matched to the clinical table of the biobank (Synapse syn46650560, version 1) by blood sample identifier, and patients with a positive SARS-CoV-2 test entered the analyses. Severity was the category recorded for each day: moderate, severe, or severe with end-organ damage, the last two taken together as severe. S, L, level, and balance were computed as in the other cohorts. The shortfall of later recovery was the difference between the observed and the forecast change of S or L from the second to the third sample, forecast from the first two samples by a model trained on 26 other cohorts. Each analysis was time-stamped before computing (data seen); details are in the Supplementary Methods.

A second cohort of COVID-19^41^ (GEO GSE309086; adults presenting to an emergency department, sampled on days 0, 3, and 7) provided single-cell RNA of peripheral mononuclear cells summed by sample and cell type. Illness was graded on each sampling day as intubated, on oxygen, or neither. Its analysis was registered before the expression data were downloaded (https://osf.io/n2e4f); the deposit did not separate classical monocytes, so all mononuclear phagocytes were used (Supplementary Methods). The shortfall of later recovery was computed in each cohort with three samples and pooled across cohorts as log odds ratios with random effects.

### Use of AI tools

The authors used ChatGPT and Codex (OpenAI) and Claude (Anthropic) to write and run analysis code under the authors’ direction, to read study records against fixed eligibility criteria and to check references. The authors designed the study, specified each analysis and interpreted the results; they reviewed the content and take full responsibility for it.

### Statistics and reproducibility

The unit of analysis was the patient or donor. Paired changes are the later sample minus the earlier sample on each source’s own scale. Unless stated otherwise, intervals are 95% percentile intervals from resampling whole patients, and multiplicity corrections were applied within the families stated with each result. Sample sizes and the definition of center and dispersion are given with each estimate and in the figure legends. No data were excluded other than by the eligibility rules stated above, and no statistical method was used to predetermine sample size.

Order of analyses. The balance was defined and first examined in IMMERSE, ANEMONES, the pneumonia cohort, and the Oxford cohort. Each result carries one of three labels: registered, preregistered on OSF before the data were opened or the values computed (Table 1); time-stamped before computing, the plan and script time-stamped before the values were computed, with (data seen) added where the data had been examined before the plan; and post hoc, any other analysis, including plans written beforehand but time-stamped only afterwards (protocols and time stamps deposited with the code). The protocol of Amendments 1 to 20 was time-stamped when it was deposited as an OSF registration (https://osf.io/mg9un) on 5 December 2026, after those analyses had been run; the deposit is retrospective and is not a preregistration.

Registered analysis of recovered fractions. Registered at https://osf.io/ukn7d on 10 December 2026 before any value was computed (protocol, metadata check, and input checksums time-stamped at 01:30 GMT; code and simulated validation at 02:05 GMT; results at 02:06 GMT). Each gene was standardized to the healthy controls of its own data set (one sample per control); S and L were the means of the six structural and three loading genes, S0 and L0 their cohort means at the first sample, and the fractions of the admission deficit recovered at time t were F_S = 1 − S(t)/S0 and F_L = 1 − L(t)/L0. Their difference D = F_L − F_S is zero at every time under proportional recovery. The registered run used the processed matrix of GSE54514, whose values did not correspond to its sample identifiers (Cohort table of GSE54514), so that the cohort showed no admission deficit and was excluded. With the non-normalized table the admission deficits are S −2.87 and L −5.58, the cohort meets the registered rule (both at or below −0.5), and it is added post hoc.

Registered test within monocytes (https://osf.io/wxyca). The test was registered on 7 December 2026, before any expression value of the four data sets was opened; it lies outside the protocol of this study and is not one of its amendments.

Registered test in cohorts never opened by the study (osf.io/wmrus). Registered on 12 December 2026 at 00:18 GMT, before any expression value was read (protocol, code and simulated check time-stamped at 00:02:13 GMT). The expression files were downloaded only after registration (00:19 to 00:58 GMT, logged), the analysis was run once, and its results were time-stamped at 00:58:48 GMT before they were read. In three public cohorts with recorded death (GSE132897, GSE188309 and GSE182616; 381 patients, 64 deaths), death was regressed on S and L at the first sample, each standardized within cohort, with cohort as a fixed effect; the contrast of L minus S was tested one-sided at 0.05, with level as the positive control. Simulated power for the expected effect (L 0.63, S 0.96 per SD) was 0.16.

Every registration of the questions reported here and its outcome is listed in Table 1.

Of the nine prospective registrations in Table 1, three were supported (osf.io/ukn7d; osf.io/wxyca; osf.io/43yck for level); in a fourth (osf.io/wmrus) the positive control was supported and the primary contrast was too small to decide; two pointed the predicted way without reaching significance at their planned size (osf.io/fuvqx, osf.io/n2e4f); two had too few eligible patients for the registered test (osf.io/b6k29, osf.io/jhcz5); and one pooled measures that proved not comparable (osf.io/dhc8b). osf.io/ukn7d, osf.io/43yck and osf.io/wmrus are under embargo until publication and can be read by the editor and reviewers through view-only links given in the cover letter; the others are public.

Two independent cohorts were then chosen on design alone, before their data were downloaded, seven were selected by fixed criteria, and finally every eligible cohort of a fixed screen was recomputed by one program. Supplementary Data 2 (sheet ’Recomputed cohorts’) states for each cohort whether its values had been computed earlier in the study. A test of the order rule restricted to patients with large changes was registered on 6 December 2026 (OSF, https://osf.io/b6k29), before the expression data of its cohorts, none of them a sepsis cohort, were opened. Three series were eligible. Two, measured on an array whose annotation gives no probe set specific to HLA-DRA, HLA-DRB1, or CD74, were not evaluable under the registered criterion, and the third left 8 patients in the large-change stratum against 40 planned (3 ordered correctly), so neither registered hypothesis had enough patients to be tested.

For the cross-cohort synthesis (Supplementary Fig. 5B; Supplementary Data 1), each vector of paired changes was summarized as a standardized mean change, the mean divided by the standard deviation of the changes, with the small-sample correction J = 1 − 3/(4(n − 1) − 1) (Hedges g). Its variance was J²(1/n + d²/(2n)), where d is the uncorrected value, and cohort intervals are g ± 1.96 standard errors. Cohorts were pooled under a random-effects model, because they differ in material and sampling window. The between-cohort variance was estimated by the DerSimonian–Laird method and the interval by the Hartung–Knapp–Sidik–Jonkman method with k − 1 degrees of freedom, with the variance not allowed to fall below its fixed-effect value. These choices were fixed before the pooled values were inspected. With two cohorts the interval has one degree of freedom and is wide. Fixed-effect estimates are given in Supplementary Data 1. The pooling sets were early balance (IMMERSE and ANEMONES), late balance (IMMERSE and ANEMONES from day 5 to ICU exit on the four-sample roster, pneumonia, and Oxford), and CD74 relative to HLA-DRA (pneumonia RNA, Oxford RNA, and the septic shock proteome). The synthesis was computed in R 4.5.1.

Further analyses. Each carries one of the three labels defined under Statistics and reproducibility. In the recomputation from a fixed screen, study records were read against fixed eligibility criteria by two language-model readers (instances of Claude, Anthropic) blind to the hypothesis, with a third for disagreements, and two clinician authors (X.L. and P.D.) who had not seen the results checked their readings. Supplementary Methods gives the specification, the deposited protocol, and the full results of each analysis:

Cohort table of GSE54514 and analyses without the cohort; a second proteome; recomputation from a fixed screen; completion of sampling; added analyses of mixture and of the order rule; level, balance, and death; CIITA and defined stimuli; reference to controls, test at matched level, and robustness; glucocorticoid and interferon scores, and sorted monocytes; gene-wise common-state model; state defined without the class II genes; selection, isotypes, rate, and equivalence; transcripts that move with balance, and the grouping of CD74 with HLA-DM; split of paired changes among cell proportions and expression within cells; split of paired changes after injury; three further three-sample cohorts; two cohorts new to the study; cohorts selected by fixed criteria; pooled change in balance in the cohorts selected by fixed criteria; a further randomized trial of a glucocorticoid; hydrocortisone effect by serum cytokine ratio; sepsis and critical illness without sepsis. These analyses also used published data and methods^67^.

## Data availability

This study analysed existing data only. All are publicly available except the raw reads of the CMAISE cohort, which are under controlled access (BioProject PRJCA006118); its processed archive, which was analysed here, is public at NGDC (OMIX005600). The clinical records of the Mount Sinai COVID-19 Biobank are available on Synapse (project syn35874390) after free registration, with no other restriction on access or use. Each data set, its source publication, and its identifier are listed in Supplementary Table 1; the identifiers are GEO: GSE236713, GSE132897, GSE188309, GSE182616, GSE160329, GSE216009, GSE131411, GSE110487, GSE57065, GSE95233, GSE215865, GSE309086, GSE106878, GSE46955, GSE77791, GSE36809, GSE70311, GSE37069, GSE118657, GSE111368, GSE273149, GSE231660, GSE221066, GSE213313, GSE296792, GSE269523, GSE176260, GSE40165, GSE40012, GSE290679, GSE65682, GSE185263, GSE48080, GSE54514, GSE137342, GSE162806, GSE279451, GSE46903, GSE46914, GSE269478; ArrayExpress: E-MTAB-15687, E-MTAB-7699, E-MTAB-5882, E-MTAB-5273, E-MTAB-4421, E-MTAB-4451, E-MTAB-7581, E-MTAB-10026, E-MTAB-2232; SRA: PRJNA863681; ENA: PRJEB111201; NGDC: OMIX005600; PRIDE: PXD023938, PXD024392; ProteomeXchange: PXD040245, PXD040703; Zenodo: 10.5281/zenodo.5153528, 10.5281/zenodo.6120249; Synapse: syn46650560, version 1; Single Cell Portal: SCP548; GitHub: SysImmMSH/IMMERSE-paper. Data taken from the supplementary tables of the source publications are identified there. For GSE54514 we used the non-normalized table of its GEO record (GSE54514_non-normalized.txt.gz; Methods). The cohort-level estimates are in Supplementary Data 1 and 2.

## Code availability

All original code has been deposited at Zenodo and will be publicly available as of the date of publication (https://doi.org/10.5281/zenodo.24880308). During review, the same archive is uploaded with the submission as a ZIP file that reviewers can download without a login. Software and versions are listed in Supplementary Table 1.

## Acknowledgements

We thank the investigators who generated and shared the public datasets analyzed here, including the IMMERSE investigators and the Mount Sinai COVID-19 Biobank team, and the patients and volunteers who took part in those studies.

## Author contributions

Conceptualization, Q.L. and X.L. (X.L.: clinical questions and direction), with P.D., who made the clinical observation that motivated the study; methodology, Q.L.; software, Q.L.; formal analysis, Q.L.; data curation, Q.L.; visualization, Q.L.; validation, X.L. and P.D. (check of eligibility readings against study records, blind to the results), Y.J. (review of the code and final check of the results); writing – original draft, Q.L.; writing – review & editing, all authors (X.L.: clinical interpretation and relevance; Z.L.: biological interpretation); supervision, J.L. and P.D.

## Figure legends

In all figures, tagged panels are registered or time-stamped before computing (data seen); untagged result panels are post hoc. Panels that include GSE54514 use its non-normalized table (Methods).

