## Supplementary Information for "Monocyte HLA-DR can rise without the class II pathway recovering"

**Questions, data, main results, and the status of each analysis**

**Data**

Public blood transcriptomes of patients with sepsis, pneumonia, injury, or COVID-19, each patient sampled at least twice

**Two axes**

Level = $(S + L)/2$; balance = $L - S$

S, six structural chains; L, CD74, HLA-DMA, HLA-DMB

| Question | Data | Main result | Status | Figure |
| --- | --- | --- | --- | --- |
| **Do the parts recover in proportion?** | Pneumonia, 50 patients, admission to 1 month | Structural chains rose more than loading genes in 36 of 50 | ○ Discovery | **2a** |
| **Does the later fall recur across cohorts?** | 15 cohorts of a fixed screen, one program; 12 cohorts sampled past day 6 | Pooled g −0.29 (−0.42 to −0.15), negative in 13 of 15; fell in 11 of 12 past day 6 | ● Time-stamped: fixed screen and day-6 split | **2d, e** |
| **What moves the balance?** | 363 healthy donors; randomized hydrocortisone trial; tumor cells lacking CIITA | Interferon-γ lowered balance in 361 of 363; hydrocortisone raised it against placebo | ● CIITA test time-stamped before download<br>○ Stimuli; trial re-analyzed | **3** |
| **What is the course in intensive care?** | IMMERSE and ANEMONES, three samples | Balance rose to day 5, then fell (14 of 26 and 14 of 25 patients) | ○ Discovery; order model fitted here | **4a–d** |
| **Which cells carry the later fall?** | Blood monocytes of an independent COVID-19 cohort | Balance fell inside monocytes in 46 of 66 patients | ● Registered before the data were opened | **4i** |
| **What does surface HLA-DR follow?** | Nine adults, paired classical monocytes | Level, ρ 0.88; balance, ρ −0.17 | ○ Descriptive | **5a** |
| **What marks death?** | Nine cohorts, three samples (409 patients, 78 deaths); external cohort, day-7 landmark | Within-cohort AUC 0.55 at admission, 0.72 with the third-sample level; Harrell's C 0.64 to 0.75 at day 7 | ● Time-stamped before computing (data seen) | **6** |
| **Do the axes define clinical states?** | External cohort, 162 pairs; second COVID-19 cohort, 337 pairs of samples | Level falling, balance rising: 6 of 16 worsened, 0 of 43 improved; the reverse: 0 of 13 and 30 of 142 | ● Time-stamped before computing (data seen) | **7a** |
| **Does the balance follow the direction of the course?** | 97 held-out patients; two and seven new cohorts | 82 of 97 ordered (level, 50); 47 of 60; 59 of 116 in the seven without sepsis | ○ Post hoc; rule fitted in two cohorts and held fixed | **7c** |
| **Is the balance a known endotype?** | 26 adult cohorts, 707 patients; SRS, Sweeney, consensus scores | Scores explain level (0.33 to 0.54), not balance; balance orders a patient's samples within each | ● Time-stamped before computing (data seen) | **7f, j** |

● Registered (OSF)
● Time-stamped before computing (data seen unless stated)
○ Post hoc

**Supplementary Fig. 1 | Overview of the study: questions, data, main results, and the status of each analysis.**

Rows follow the sections of the Results; the last column names the figure that shows each result (S, Supplementary Fig.), and counts and estimates are those of that figure. Status: filled circles, registered on OSF; gray circles, time-stamped before computing (data seen unless stated); open circles, post hoc. A row with two symbols combines analyses of different status. Every registration of the questions reported here and its outcome, including those that could not be evaluated, is listed in the Methods (Table 1).

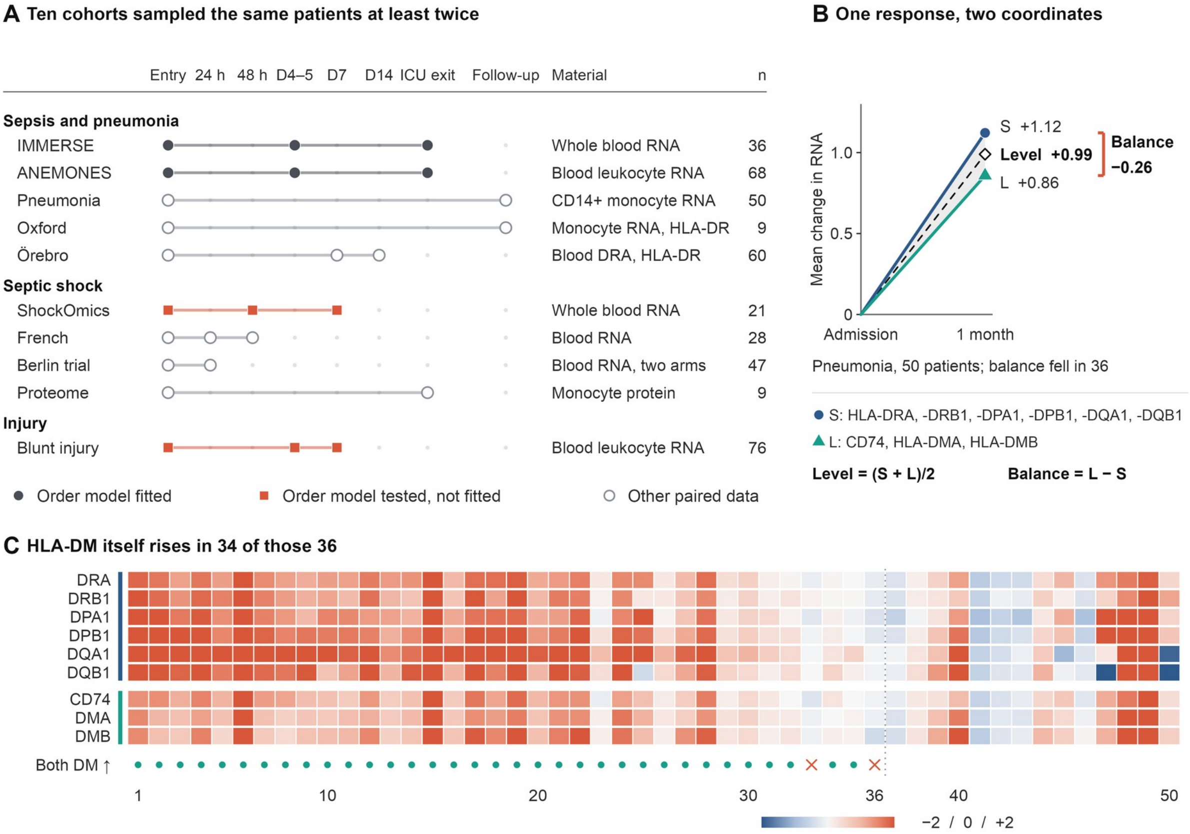

**Supplementary Fig. 2 | Cohorts with the main comparisons, the two axes in pneumonia, and the nine genes.**

(A) Sampling in the ten cohorts with the main comparisons; n, patients in the largest paired comparison.

(B) Level and balance from mean changes in 50 patients with pneumonia, admission to 1 month. Colors: blue, structural chains; teal, loading genes; coral, balance.

(C) The patients of Fig. 2a, one column each, in the same order: the nine genes; dots mark the 34 of the first 36, whose balance fell, in whom both DM genes rose. Heat scale saturates at ±2 units.

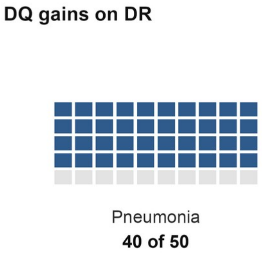

**Supplementary Fig. 3 | Gains of the DQ chains over their DR counterparts after pneumonia.**

Fifty patients with pneumonia, admission to 1 month (CD14-enriched RNA), as in Fig. 2a–c and Supplementary Fig. 2C. Each square is one patient; filled squares, both DQ chains gained on their DR counterparts (40 of 50).

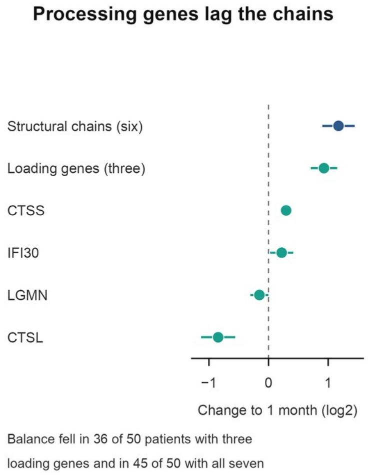

**Supplementary Fig. 4 | An extended loading arm in pneumonia monocytes.**

Time-stamped before computing (data seen); Supplementary Methods. Paired change from admission to 1 month in 50 patients (means with 95% intervals; filled, interval excludes zero) of the structural chains, the three loading genes, and four further antigen-processing genes. The comparison with healthy controls is in Fig. 1e.

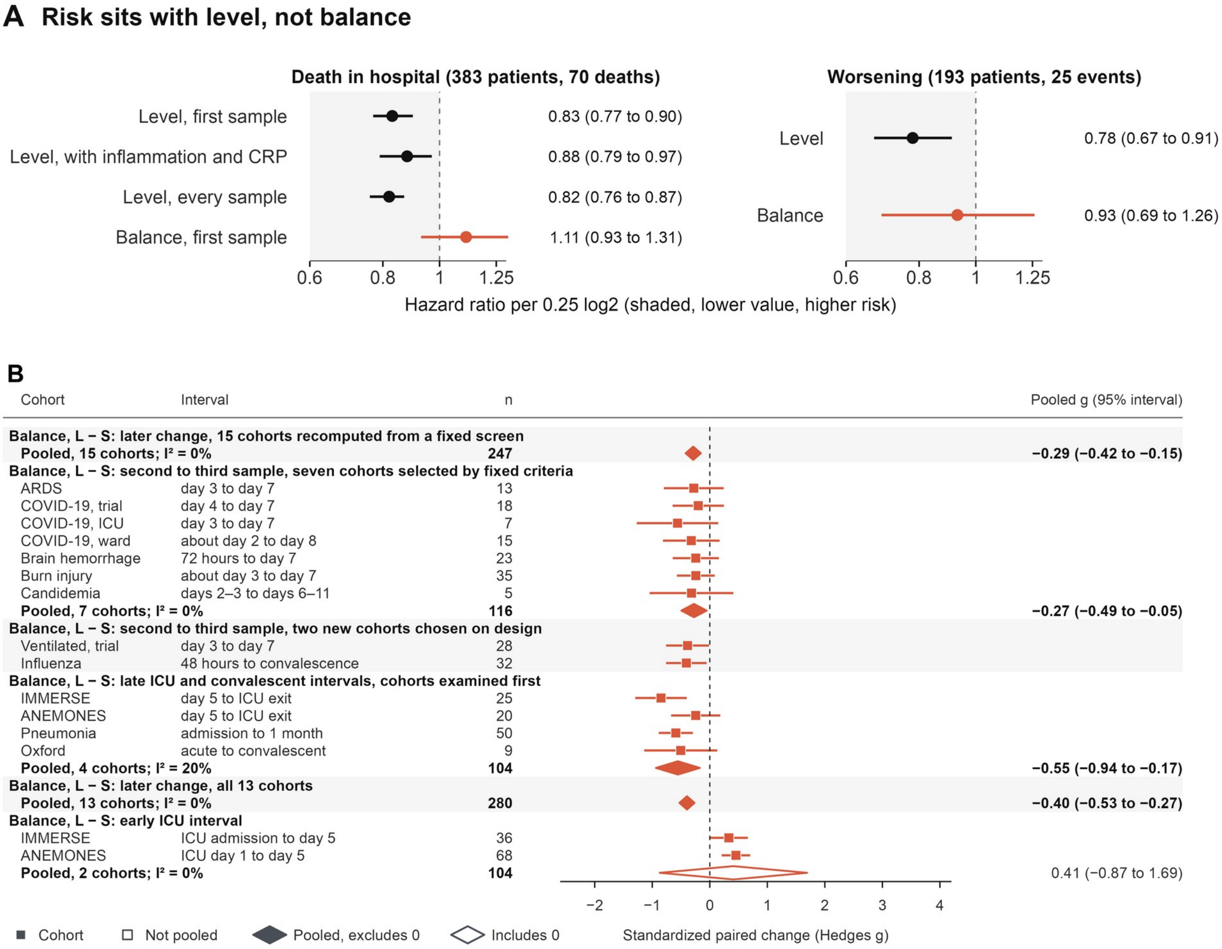

**Supplementary Fig. 5 | Level against balance at the first sample of the external cohort, and the later change in every cohort.**

Intervals are 95%. The evidence label of each analysis is given in Supplementary Table 2 and in the Supplementary Methods.

(A) Adults hospitalized with COVID-19 with daily severity records: hazard ratios per 0.25 log2 for death in hospital (383 patients, 70 deaths) and for worsening to severe illness (193, 25 events), for level (black) and balance (coral).

(B) Hedges g (95% interval) of the later paired change in balance in each cohort; diamonds, random-effects estimates, filled when the interval excludes zero. The first line pools the 15 eligible cohorts of a fixed screen recomputed by one program (negative in 13); the same pool without the most polymorphic chains is given in the Supplementary Methods. The 13 cohorts of the later-change pool are the four examined first, the seven selected by fixed criteria, and the two chosen on design; the 15 of the fixed screen include nine of them (ARDS split by cause) and five others (71 patients) but not the four examined first (104 patients), which the screen excluded as already used, so the 15 hold fewer patients than the 13 (247 against 280); the pools overlap and are not independent replications. The 12 cohorts sampled beyond day 6 in the text group the 21 cohorts of Fig. 2d by sampling time, not by how they were chosen. In the early ICU interval each of the two cohorts excludes zero; with two cohorts the random-effects interval of their pool is wide, and the early lead is tested in the registered analysis of recovered fractions (Supplementary Methods). ARDS, acute respiratory distress syndrome.

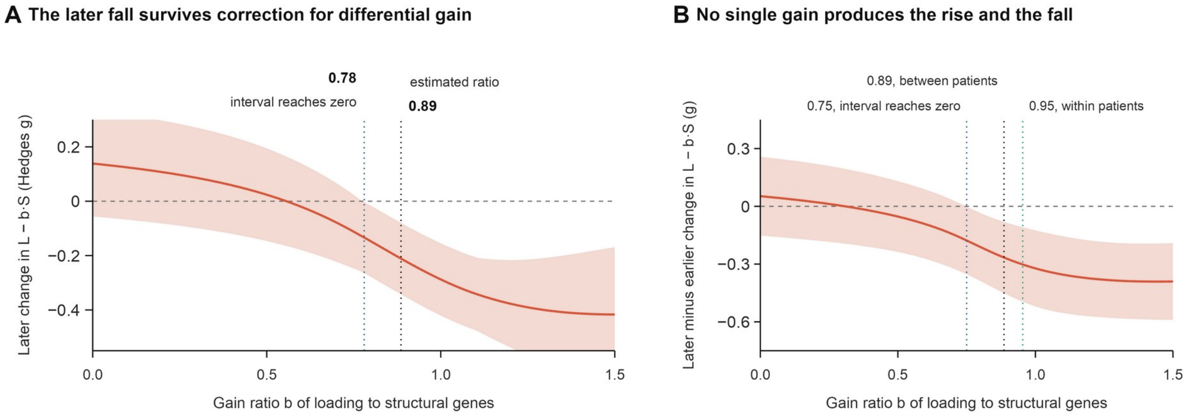

**Supplementary Fig. 6 | Balance after correction for differential gain.**

(A) Change in $L - b \cdot S$ from the second to the third sample, pooled across the 15 cohorts of the fixed screen (247 patients), against the assumed gain ratio b of the loading genes to the structural chains; band, 95% interval. The ratio estimated between patients at the first sample was 0.89, and 0.77 without correction for the reliability of S; the interval reaches zero at $b = 0.78$.

(B) Later change minus earlier change of $L - b \cdot S$ in the same patients, pooled as in (A), against b; band, 95% interval. A fixed gain b predicts zero at that b. Lines: the ratio estimated between patients (0.89), the ratio estimated from the patients' own changes (0.95), and the ratio below which the interval reaches zero (0.75); the estimate is zero at 0.31.

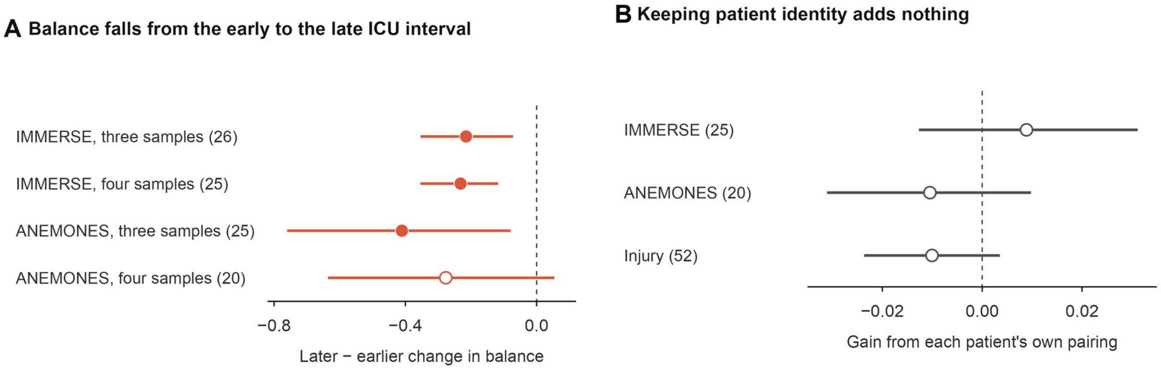

**Supplementary Fig. 7 | Successive intervals in intensive care.**

(A) Difference in the change in balance between successive ICU intervals, with three samples (shared middle sample) and with four distinct samples. (B) Benefit of preserving patient identity over exchanging later intervals within phase. Bars in (A) and (B) show patient-bootstrap 95% intervals.

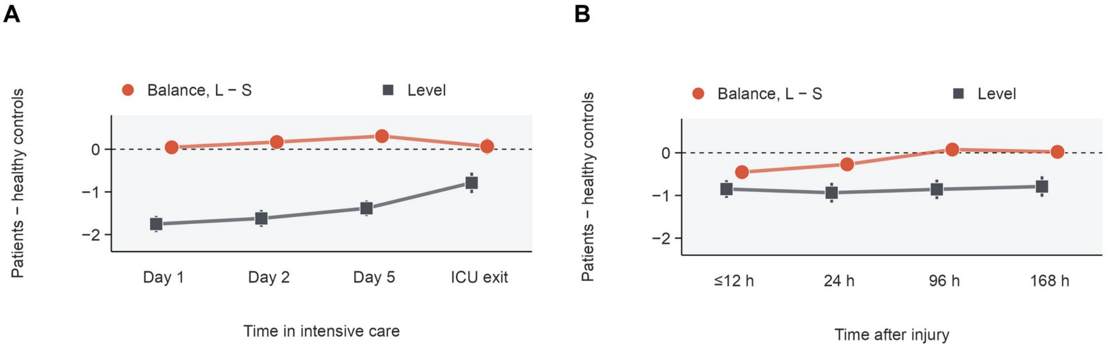

**Supplementary Fig. 8 | Both axes against healthy controls in sepsis and after blunt injury.**

(A and B) Level (squares) and balance (circles) minus healthy controls of the same series, with Welch 95% intervals, in sepsis (A) and blunt injury (B); the same values on the level–balance plane are in Fig. 4f. Intervals that include zero do not show equivalence (Supplementary Methods). All symbols are filled.

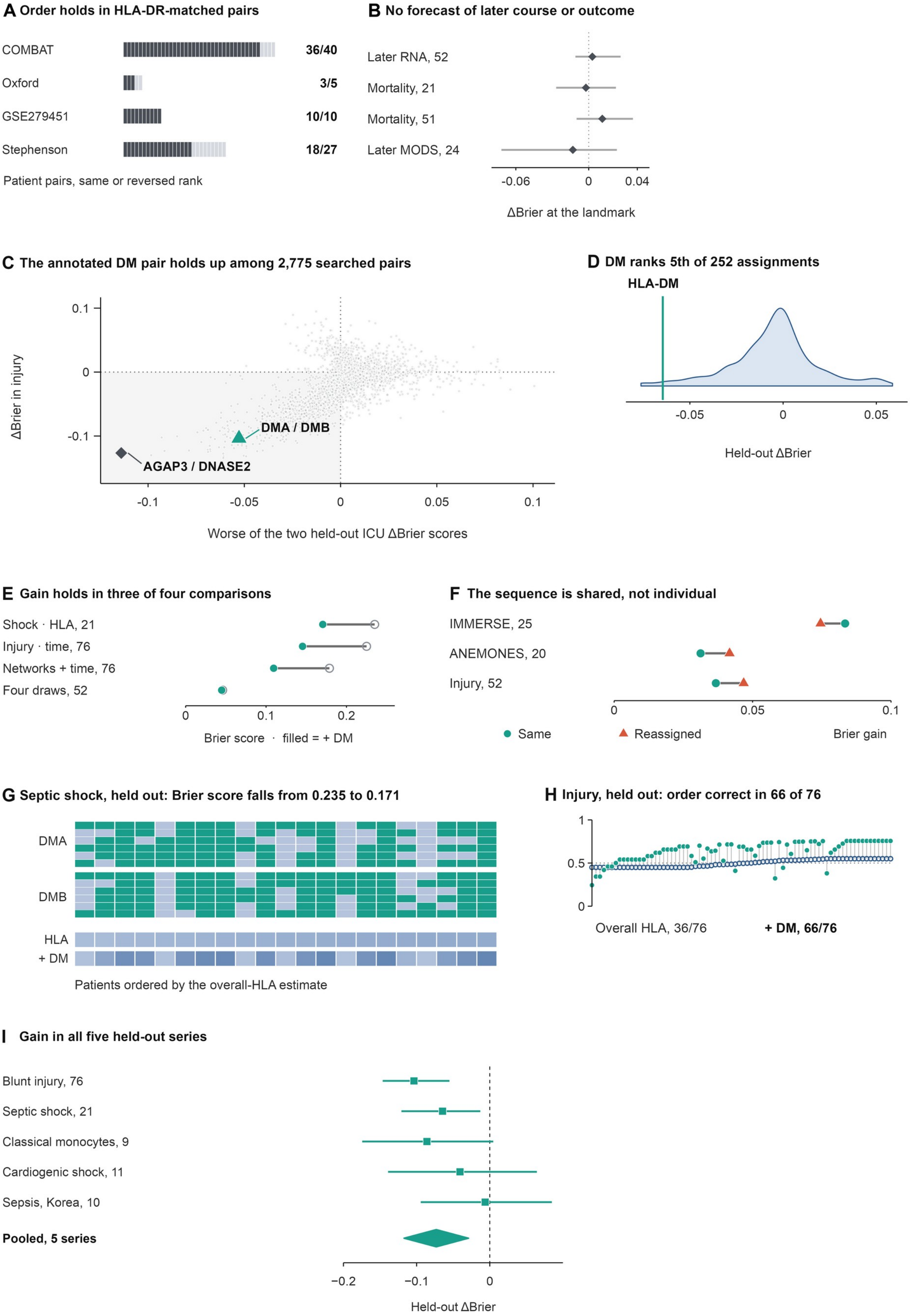

**Supplementary Fig. 9 | Matched pairs and checks of the order model.**

(A) Pairs of participants matched on level and surface HLA-DR. Dark tiles and counts give the pairs whose order was reproduced. (B) Change in Brier score for forecasts made from the first interval, with 95% patient-bootstrap intervals. (C) All 2,775 gene pairs tested against the six structural chains in reciprocal ICU tests and in the injury series. Lower ΔBrier favors the added input. Triangle, the annotated DMA/DMB pair; diamond, the pair chosen by the search. (D) Held-out change in Brier score in septic shock for 252 equal-sized assignments of the nine class II genes. (E) Gain from the DM feature in injured adults against elapsed time and published modules. Open markers, reference model. (F) Gain with each patient's own intervals or with late intervals exchanged between patients within phase. (G) Each column is a held-out patient with septic shock. Tiles contrast each DM chain with each structural chain (teal, DM gained more in the early interval; pale blue, in the late interval). The bottom rows give the probability assigned to the true order before and after adding the DM feature. (H) Probability assigned to the true order in 76 injured adults by the level model (open) and after adding the DM feature (filled). (I) Change in Brier score for interval order from adding the DM feature in each series that took no part in fitting, with 95% intervals, and the random-effects estimate (diamond).

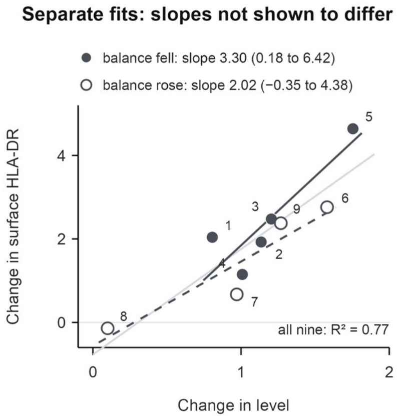

**Supplementary Fig. 10 | Separate fits of surface HLA-DR on level by the direction of balance in nine patients.**

The same nine adults, values, units, and patient numbers as Fig. 5a (paired classical monocytes, acute sepsis to convalescence). Time-stamped before computing (data seen); Supplementary Methods.

The left plot of Fig. 5a. Filled symbols and solid line, the five patients whose balance fell and their least-squares fit; open symbols and dashed line, the four in whom it rose; slopes with 95% intervals; pale line, all nine. The slopes were not shown to differ (difference 1.28, −1.57 to 4.13); with a common slope the solid line lies 0.55 higher (−0.60 to 1.69). What balance adds at a given level is shown in Fig. 5b, c.

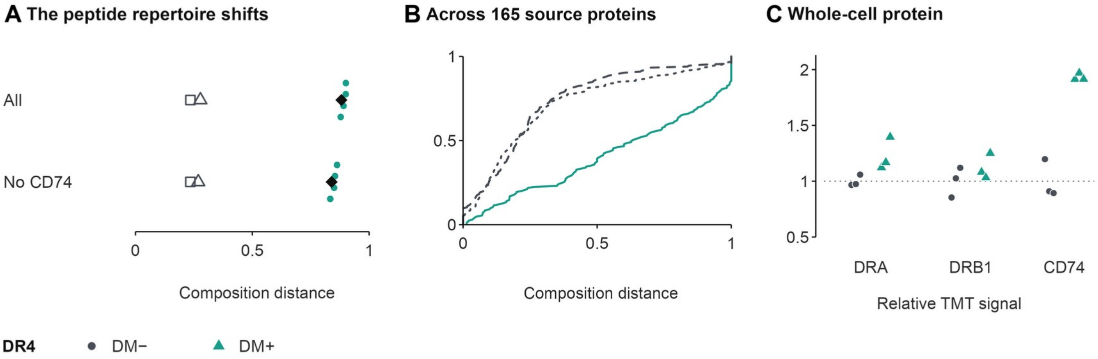

**Supplementary Fig. 11 | HLA-DM alters the peptides carried by HLA-DR.**

Published data, re-read (post hoc; Supplementary Methods): HLA-DR4 cell system with or without HLA-DM. The share of CLIP-containing peptides is in Fig. 5i and the monocyte reporter in Fig. 5j.

(A) Peptide-composition distances with and without CD74 peptides; diamonds, group means; hollow symbols, within-condition comparisons.

(B) Between-condition (solid) and within-condition (dashed) distributions across 165 source-protein groups.

(C) Whole-cell protein in three technical aliquots per condition.

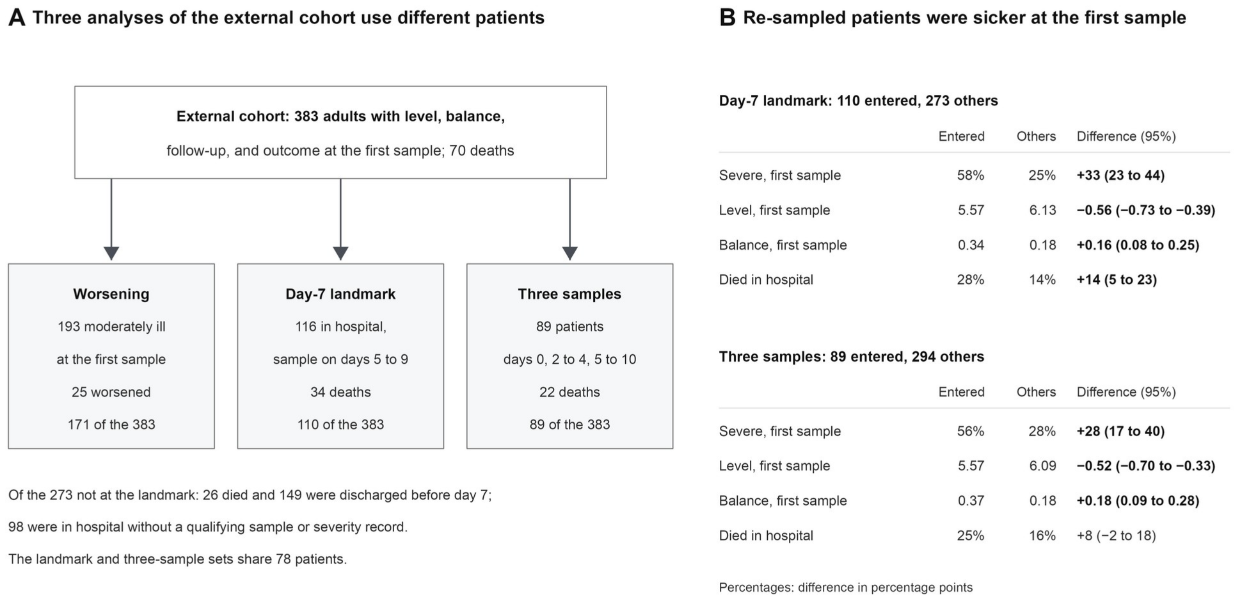

**B Re-sampled patients were sicker at the first sample**

**Day-7 landmark: 110 entered, 273 others**

| | Entered | Others | Difference (95%) |
| --- | --- | --- | --- |
| Severe, first sample | 58% | 25% | **+33 (23 to 44)** |
| Level, first sample | 5.57 | 6.13 | **−0.56 (−0.73 to −0.39)** |
| Balance, first sample | 0.34 | 0.18 | **+0.16 (0.08 to 0.25)** |
| Died in hospital | 28% | 14% | **+14 (5 to 23)** |

**Three samples: 89 entered, 294 others**

| | Entered | Others | Difference (95%) |
| --- | --- | --- | --- |
| Severe, first sample | 56% | 28% | **+28 (17 to 40)** |
| Level, first sample | 5.57 | 6.09 | **−0.52 (−0.70 to −0.33)** |
| Balance, first sample | 0.37 | 0.18 | **+0.18 (0.09 to 0.28)** |
| Died in hospital | 25% | 16% | +8 (−2 to 18) |

Percentages: difference in percentage points

**Supplementary Fig. 12 | Patients in each analysis of the external cohort and those who were re-sampled.**

(A) Mount Sinai COVID-19 cohort: the 383 patients with level, balance, follow-up, and outcome at the first sample, and the sets used for worsening (Supplementary Fig. 5A), for the day-7 landmark (Fig. 6c), and for the three-sample analyses (Fig. 6i, j). Each set has its own entry conditions, so the sets are not nested; the last line of each box gives its members among the 383.

(B) Patients who entered the landmark and three-sample sets against the other patients of the 383: severe illness, level, and balance at the first sample, and death in hospital; differences with 95% intervals (Welch for means, normal approximation for proportions; bold, interval excludes zero). Descriptive; time-stamped before computing (data seen); Supplementary Methods. Differences in mortality are conditional on surviving in hospital to entry.

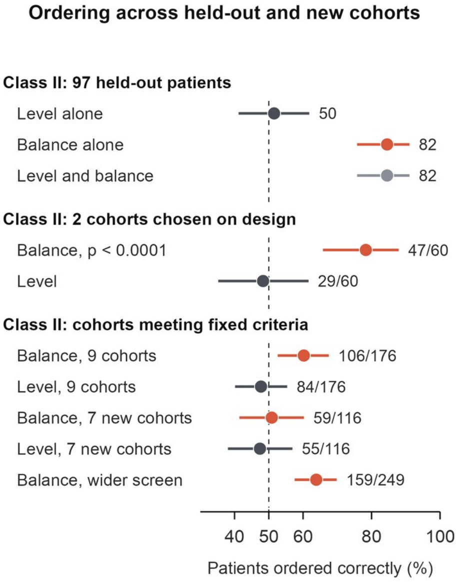

**Supplementary Fig. 13 | Ordering of intervals in held-out and new cohorts.**

Patients whose interval order was called correctly by level, balance, and both (exact binomial 95% intervals): 97 held-out patients with septic shock or injury; 60 of two independent cohorts, tested under a protocol written before download but not time-stamped (post hoc); the 176 of the nine cohorts that met fixed criteria and the 116 of the seven of these new to the screen, none of them sepsis; the 249 of the wider screen (balance). Dashed line, chance. The change in balance where intervals span the peak and in cohorts sampled only within the first days is in Fig. 7d.

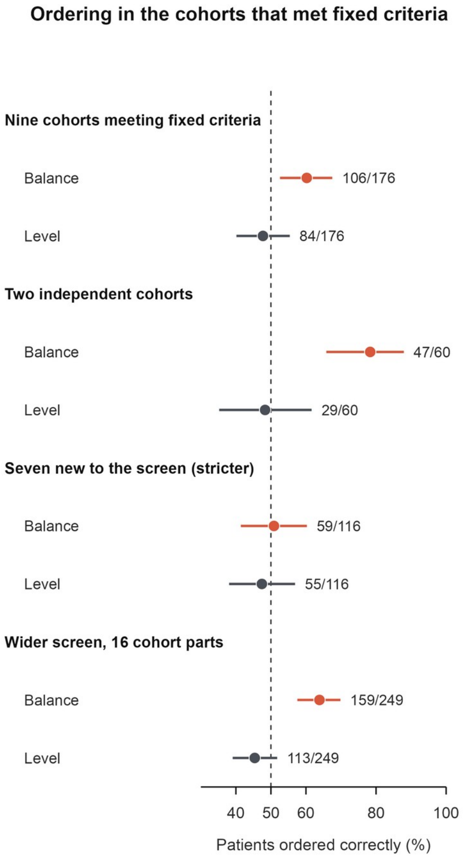

**Supplementary Fig. 14 | Ordering in the cohorts that met fixed criteria.**

Patients whose interval order was called correctly by balance and by level (exact binomial 95% intervals) in the nine cohorts that met fixed criteria, the two independent cohorts among them, the seven new to the screen, a stricter test whose protocol excluded every sepsis cohort already used and anchored sampling at enrollment, and the wider screen of 16 cohort parts. Dashed line, chance.

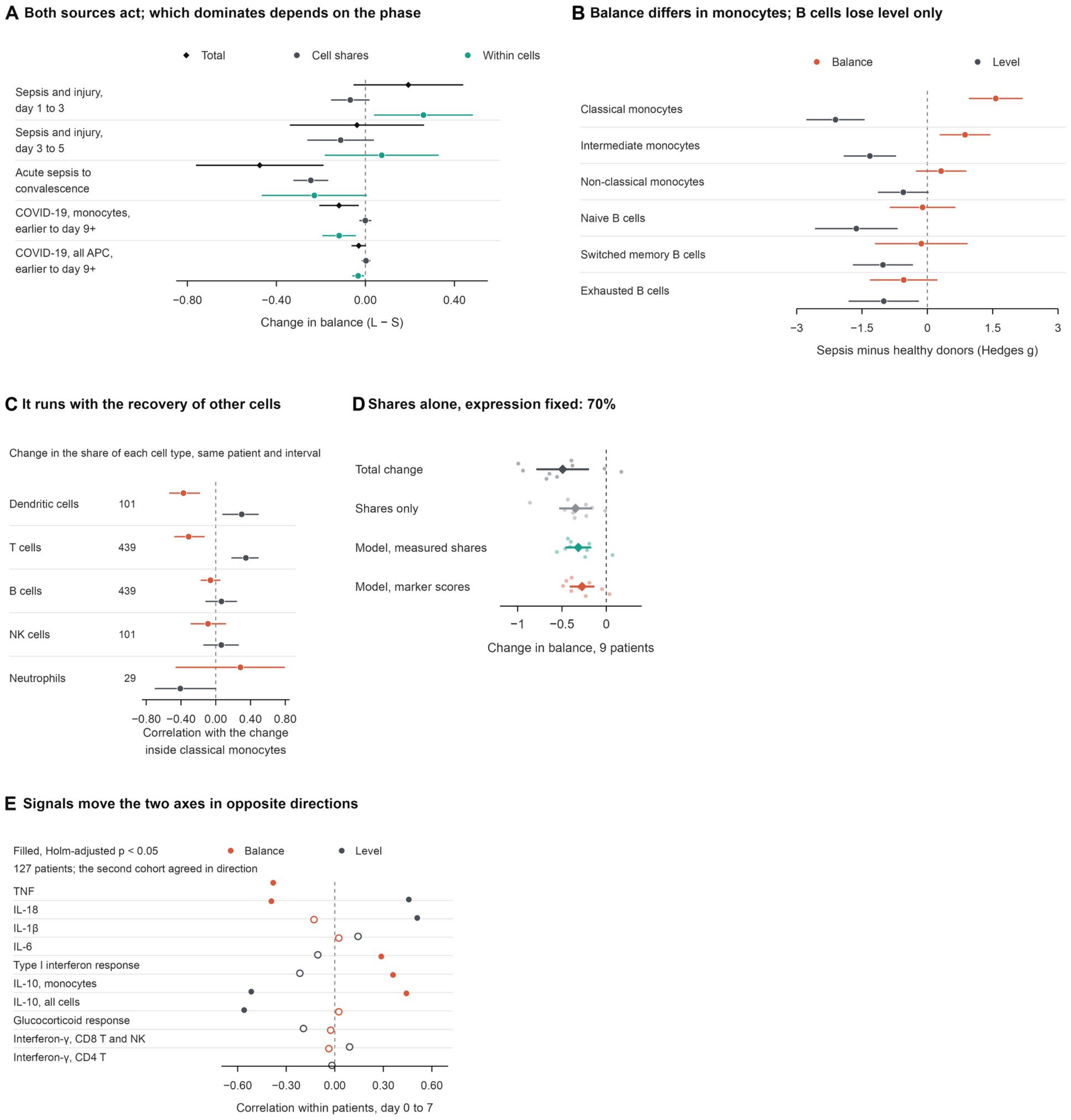

**Supplementary Fig. 15 | The cells that carry each axis.**

All analyses were time-stamped before computing (data seen; Supplementary Methods). Bars, 95% intervals.

(A) Paired change in balance of the whole sample, split between the shares of cell groups and the change inside them (Shapley, two factors): whole blood of 11 and 9 patients with sepsis or injury, 9 patients from acute sepsis to convalescence, and the monocytes and all antigen-presenting cells of 76 donors with COVID-19 followed from an earlier stage to day 9 or later.

(B) Patients with sepsis minus healthy donors, by subtype, in three single-cell collections annotated by one rule that excluded the class II genes, CD74, and CIITA (134 adults; random-effects estimates across the collections).

(C) Correlation, within patients, between the change in the share of each cell type (logit) and the change inside classical monocytes, pooled across cohorts and intervals (number after each label, patient-intervals).

(D) In the nine patients of Fig. 8a with acute sepsis and convalescence, the change in balance, its share-only component, and the mixture-model prediction.

(E) Correlation, within patients of the second COVID-19 cohort, between the change in each signal and the change in mononuclear phagocytes from day 0 to day 7 (127 patients with samples on all three days); each signal is the summed expression of its gene in the stated cells. Day 0 to 3 and day 3 to 7 gave the same directions, and the associations did not weaken over the longer interval.

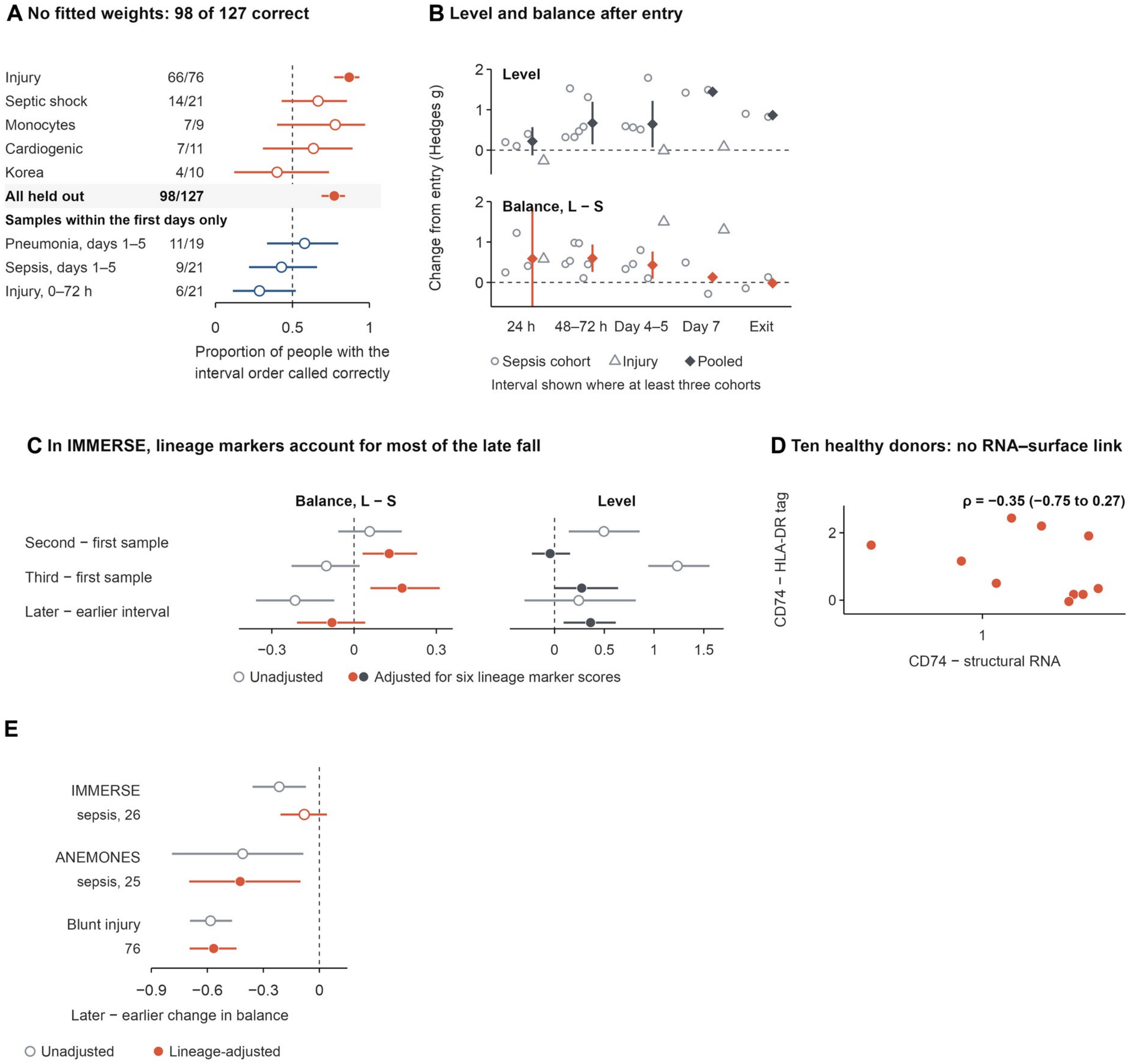

**Supplementary Fig. 16 | A vote without fitted coefficients, a common time axis, and adjustment for cell mixture.**

(A) Proportion of held-out participants whose interval order was called correctly by a majority vote over the 12 pairs of a DM transcript and a structural chain, with exact binomial 95% intervals; ties count as incorrect. Blue, three cohorts sampled only within the first days and tested with the rule fixed beforehand: 19 patients with pneumonia (17) or a non-infective inflammatory response (two), 21 with sepsis, and 21 with critical injury. (B) Standardized change from the entry sample in level and balance by time bin. Circles are sepsis or septic shock cohorts, triangles are blunt injury, and diamonds are random-effects estimates across the sepsis cohorts; intervals are shown where at least three cohorts contribute. Without the daily sepsis series (GSE54514), the pooled difference in balance from entry was 0.52 (0.16 to 0.89) at 48 to 72 hours and 0.38 (−0.03 to 0.79) at day 4 to 5. (C) IMMERSE whole blood, 26 patients with three samples: differences in balance and in level between samples, and the later-interval minus earlier-interval difference, without adjustment and after adjustment for marker-gene scores of six leukocyte lineages; bars are patient-bootstrap 95% intervals. (D) Ten healthy donors (GEO: GSE269478): CD74 minus the mean of the six structural transcripts against surface CD74 tag minus surface HLA-DR tag in annotated monocytes, with the Spearman correlation and its bootstrap 95% interval. (E) Later minus earlier change in balance without and with adjustment for six lineage marker scores; bars, patient-bootstrap 95% intervals; filled symbols exclude zero.

### Supplementary Table 1

**Supplementary Table 1 | Data sets, software, and identifiers.**

| Resource | Source | Identifier |
| --- | --- | --- |
| **Deposited data** | | |
| IMMERSE longitudinal sepsis whole-blood RNA | Fish et al.[1] | Processed RNA-seq data in the authors' public repository accompanying the publication (GitHub: SysImmMSH/IMMERSE-paper); the publication states that the expression matrix will be public in GEO, and no accession was listed when we accessed it (8 December 2026) |
| ANEMONES sepsis ICU RNA | Szakmany et al.[2] | GEO: GSE236713 |
| Pneumonia CD14 monocyte RNA, admission and 1 month | Brands et al.[3] | GEO: GSE160329 |
| Oxford sepsis single-cell RNA and surface protein | Kwok et al.[4] | GEO: GSE216009 |
| Örebro bacteremic sepsis, HLA-DRA RNA and surface HLA-DR | Cajander et al.[5] | Supporting tables of the publication |
| ShockOmics septic and cardiogenic shock whole-blood RNA | Braga et al.[6] | GEO: GSE131411 |
| Septic shock organ-response RNA | Barcella et al.[7] | GEO: GSE110487 |
| French septic shock RNA (0, 24, and 48 hours) | Cazalis et al.[8] | GEO: GSE57065 |
| Second French septic shock series | Venet et al.[9] | GEO: GSE95233 |
| COVID-19 longitudinal single-cell RNA (registered test within monocytes) | Lin et al.[10] | Zenodo: 10.5281/zenodo.5153528 |
| MB49 tumor cells, wild type and CIITA knockout, RNA-seq | Redelman-Sidi et al.[11] | SRA: PRJNA863681 |
| Mount Sinai COVID-19 Biobank whole-blood RNA and daily clinical records | Thompson et al.[12] | GEO: GSE215865; Synapse: syn46650560 (clinical table, version 1; project syn35874390) |
| COVID-19 emergency department cohort, single-cell RNA and CITE-seq (acute cohort) | Slowikowski et al.[13] | GEO: GSE309086 |
| Hydrocortisone or placebo in septic shock, RNA | König et al.[14] | GEO: GSE106878 |
| Monocytes during sepsis and after recovery, cultured, RNA | Shalova et al.[15] | GEO: GSE46955 |
| Hydrocortisone in burn shock, RNA | Plassais et al.[16] | GEO: GSE77791 |
| Blunt injury blood leukocyte RNA | Xiao et al.[17] | GEO: GSE36809 |

| | | |
|---|---|---|
| Multiple injury (Zurich), circulating leukocyte RNA | Rittirsch et al.[18] | GEO: GSE70311 |
| Burn injury blood leukocyte RNA | Seok et al.[19] | GEO: GSE37069 |
| Ventilated adults in a trial of lactoferrin (PREVAIL), whole-blood RNA | Muscedere et al.[20] | GEO: GSE118657 |
| Adults hospitalized with influenza (MOSAIC), whole-blood RNA | Dunning et al.[21] | GEO: GSE111368 |
| Acute respiratory distress with or without COVID-19, mononuclear-cell RNA | Eltobgy et al.[22] | GEO: GSE273149 |
| Ventilated adults with COVID-19 in a trial of stromal cells (REALIST-COVID), whole-blood RNA | Gorman et al.[23] | GEO: GSE231660 |
| COVID-19 in intensive care, leukocyte RNA | Lam et al.[24] | GEO: GSE221066 |
| Adults hospitalized with COVID-19, whole-blood RNA | Prebensen et al.[25] | GEO: GSE213313 |
| Intracerebral hemorrhage, whole-blood RNA | Walsh et al.[26] | GEO: GSE296792 |
| Burn injury in adults, whole-blood RNA | Misganaw et al.[27] | GEO: GSE269523 |
| Candidemia and other infections, whole-blood RNA | Steinbrink et al.[28] | GEO: GSE176260 |
| Late-onset sepsis in neonates and infants (NeoVanc), whole-blood RNA | Parkinson et al.[29] | ArrayExpress: E-MTAB-15687 |
| Out-of-hospital cardiac arrest, whole-blood RNA | Tissier et al.[30] | ArrayExpress: E-MTAB-7699 |
| Prednisolone or placebo in dengue, whole-blood RNA | Nguyen et al.[31] | GEO: GSE40165 |
| Critical injury whole-blood RNA (0, 24, and 72 hours) | Cabrera et al.[32] | ArrayExpress: E-MTAB-5882 |
| Pneumonia and systemic inflammation, daily whole-blood RNA | Parnell et al.[33] | GEO: GSE40012 |
| Sepsis from pneumonia or peritonitis, leukocyte RNA | Burnham et al.[34] | ArrayExpress: E-MTAB-5273 |
| Trauma monocyte recovery modules | Chen et al.[35] | Supplementary data of the publication |
| Mononuclear-cell single-cell RNA in critical illness with and without sepsis (SCARAB) | Stier et al.[36] | GEO: GSE290679 |
| Septic shock monocyte proteome | de Azambuja Rodrigues et al.[37] | PRIDE: PXD023938 |
| COVID-19 mononuclear-cell proteome, admission to 30 days after discharge | Figueirêdo Leite et al.[38] | ProteomeXchange: PXD040245 |
| COVID-19 circulating immune-cell proteome with whole-blood RNA | Depositors (publication pending) | ProteomeXchange: PXD040703 |
| HLA-DR4 immunopeptidomes with and without HLA-DM | Olsson et al.[39] | Supplementary tables of the publication; PRIDE: PXD024392 |
| Proteomes and HLA class II peptidomes of primary human antigen-presenting cells | Marino et al.[40] | Supplementary Data Sheets 6 and 7 of the publication |

| | | |
|---|---|---|
| Antigen presentation by adult and cord-blood monocytes | Canaday et al.[41] | Tables 2 and 3 of the publication |
| Sepsis in intensive care (MARS), whole-blood RNA at admission | Scicluna et al.[42] | GEO: GSE65682 |
| Sepsis due to pneumonia in intensive care (GAinS), leukocyte RNA | Davenport et al.[43] | ArrayExpress: E-MTAB-4421, E-MTAB-4451 |
| Septic shock in a trial of vasopressin and hydrocortisone (VANISH), leukocyte RNA | Antcliffe et al.[44] | ArrayExpress: E-MTAB-7581 |
| Suspected sepsis at first presentation, whole-blood RNA | Baghela et al.[45] | GEO: GSE185263 |
| Pneumonia-associated sepsis, mononuclear cell RNA | Severino et al.[46] | GEO: GSE48080 |
| Australian sepsis whole-blood RNA | Parnell et al.[47] | GEO: GSE54514 (non-normalized table; Methods) |
| Indian sepsis blood RNA | Mukhopadhyay and Mohapatra[48] | GEO: GSE137342 |
| Korean sepsis whole-blood RNA, longitudinal | Hwang et al.[49] | ENA: PRJEB111201 |
| CMAISE single-cell expression matrices | Chen et al.[50,51]; CMAISE[52] | NGDC: OMIX005600 |
| Mononuclear cells after blunt injury, single-cell RNA | Chen et al.[53] | GEO: GSE162806 |
| COMBAT multi-omic blood atlas | COMBAT Consortium[54] | Zenodo: 10.5281/zenodo.6120249 |
| Adult and pediatric sepsis single-cell atlas | Ye et al.[55] | GEO: GSE279451 |
| COVID-19 single-cell multi-omics | Stephenson et al.[56] | ArrayExpress: E-MTAB-10026; COVID-19 Cell Atlas (haniffa21) |
| Bacterial sepsis single-cell atlas | Reyes et al.[57] | Single Cell Portal: SCP548 |
| Human macrophages grown in GM-CSF or M-CSF | Xue et al.[58] | GEO: GSE46903 |
| Monocyte stimulation in healthy donors (363, 258, and 318 paired samples used) | Fairfax et al.[59] | ArrayExpress: E-MTAB-2232 |
| Monocyte CITE-seq in healthy donors (surface CD74 and HLA-DR tags) | Bashore et al.[60] | GEO: GSE269478 |
| **Software and algorithms** | | |
| R 4.5.1 with data.table 1.18.6.1, grid, png, and ragg | R Foundation | https://www.r-project.org |
| Python 3.12.16 with numpy 2.3.5, pandas 2.2.3, and scipy 1.16.2 | Python Software Foundation | https://www.python.org |
| SepstratifieR 1.0 (with batchelor, caret, and randomForest) | Cano-Gamez et al.[61] | https://github.com/jknightlab/SepstratifieR |
| ConsensusTranscriptomicSubtype 0.1.4 (with sva, randomForest, and mixOmics) | Scicluna et al.[62] | https://github.com/bpscicluna/ConsensusTranscriptomicSubtyp |

| | | |
|---|---|---|
| | | e |
| Analysis pipeline of the original analyses | This paper | Zenodo: 10.5281/zenodo.24880308 (public on publication) |
| Cross-cohort synthesis and figure scripts | This paper | Zenodo: 10.5281/zenodo.24880308 (public on publication) |

### Supplementary Table 2

**Supplementary Table 2 | Cohorts and patients behind each result.** Rows follow the Results. Evidence: registered, preregistered on OSF before the data were opened or the values computed (Table 1); time-stamped before computing, plan and script time-stamped before the values were computed, with (data seen) where the data had been examined before the plan; post hoc, any other analysis, including plans written beforehand but time-stamped only afterwards. Counts are patients unless stated; deaths in parentheses where death was the outcome.

| Result | Cohorts | Cohorts (n) |
|---|---|---|
| Loading arm ahead at day 3; structural gain by day 7 | Whole blood with a sample near day 3 (osf.io/ukn7d) | 8 (pooled over the 6 with three samples); 9 with the daily sepsis series (GSE54514; post hoc) |
| Later fall in balance | All eligible cohorts of a fixed screen, recomputed by one program | 15 |
| Later fall in balance | Four examined first, seven selected by fixed criteria, two chosen on design | 13 |
| Later fall by sampling time | Recomputed cohorts sampled past day 6; sampled only in the first days | 21 (12; 9) |
| Later fall within blood monocytes | COVID-19 single-cell cohort (osf.io/wxyca) | 1 |
| Cell shares and change within monocytes | Sepsis, acute to convalescence (Oxford) | 1 |
| Interferon-γ and lipopolysaccharide in cultured monocytes | Healthy donors | 1 |
| Hydrocortisone against placebo | Randomized trial in septic shock | 1 |
| Level at the first sample and death | Sepsis cohorts with recorded death | 9 |
| Level at sepsis recognition and adverse course | Emergency department (osf.io/43yck); 193 libraries less three control records | 1 |
| Arms at the first sample; level as positive control | Never opened by the study (osf.io/wmrus) | 3 |
| Most recent level and death | External COVID-19 cohort with daily records | 1 |
| Shortfall of later structural recovery | Three samples and recorded deaths | 9 |

| | | |
|---|---|---|
| Added information; third-sample state | The same nine, with three survivors without third-sample severity | 9 |
| States defined by the two axes | External cohort (moderately ill); second COVID-19 cohort | 2 |
| Order of a patient's two intervals | Held out from the fitting cohorts; two chosen on design; seven without sepsis | 5 series; 2; 7 |
| Change in balance relative to onset | Onset of illness or injury known | 9 |
| Balance and the endotypes | Adult cohorts with endotype scores | 26 |

### Supplementary Note 1

**The Results with every estimate.** The main text gives the principal estimates. This note is the full account, section by section: every estimate with its 95% interval and its evidence label (registered; time-stamped before computing, with (data seen) where the data had been examined before the plan; post hoc). Figure and table numbers are those of the main text. Estimates that include the daily sepsis series (GSE54514; 29 patients) use its non-normalized table; where a result depends on it, the estimate without it is given beside it (Cohort table of GSE54514, Methods of the main text; Supplementary Methods).

#### The class II arms recover in sequence

Across serial cohorts, the structural chains and the loading machinery of class II recovered at different rates, which their level did not show (Fig. 2). We reanalyzed public cohorts in which the same patients were sampled at least twice, so that each patient served as their own reference (Supplementary Table 2; Supplementary Figs. 1 and 2A; Supplementary Data 1).

To separate how much class II is expressed from how its parts relate, we defined structural RNA (S) as the mean of the six DR, DP, and DQ chains and loading RNA (L) as the mean of CD74, HLA-DMA, and HLA-DMB; their mean is the level, and their difference, $L - S$, the balance (Supplementary Fig. 2B). If the pathway recovered as a unit, balance would stay constant while level rose. It did not. One month after admission for pneumonia, both groups rose in CD14-enriched monocytes, but the structural chains rose more in 36 of 50 patients (Fig. 2a), and in 34 of these HLA-DM itself rose (Supplementary Fig. 2C). Most of this fall came from HLA-DM falling behind the structural chains rather than from CD74 (Fig. 2b), and the DR, DP and DQ chains each rose on average (Fig. 2c), both DQ chains gaining on their DR counterparts in 40 of 50 patients (Supplementary Fig. 3). With four further antigen-processing genes in the loading arm, balance fell in 45 of 50 patients (Supplementary Fig. 4; time-stamped before computing (data seen); Supplementary Methods).

We compared the later interval of illness across cohorts on one standardized scale (Fig. 2d; Supplementary Fig. 5B). Recomputing all 15 eligible cohorts of a fixed screen with one program (247 patients) gave a pooled Hedges g of −0.29 (−0.42 to −0.15), negative in 13 (Fig. 2e), without heterogeneity beyond chance, whereas the early change varied between cohorts (0.25, 0.02 to 0.49; $I^2$ 61%; time-stamped before computing (data seen)). Across 21 cohorts, the estimated later change in balance was below zero in 11 of the 12 cohorts sampled beyond day 6 (the twelfth unchanged; by sign rather than significance), but not, on average, in the nine sampled only within the first days (0.26, 0.01 to 0.51; 0.23, −0.05 to 0.51 without the daily sepsis series, so the interval above zero depends on that 29-patient series; time-stamped before computing (data seen); Fig. 2d); in those 12, every structural chain gained more than any loading gene (Supplementary Methods). The later fall was also present in critical illness without infection (−0.33, −0.56 to −0.10; six cohorts), so the course first seen in sepsis and pneumonia recurs outside infection (Supplementary Methods). Correcting for a smaller response of the loading genes to a common driver left a later fall at the estimated gain (−0.21, −0.34 to −0.08), but not with the gain implied by CIITA loss (−0.11, −0.25 to 0.02; Supplementary Fig. 6; Supplementary Methods).

Because the two arms start from different deficits, one could rise more than the other even if each recovered the same share of its own deficit. We tested this in a registered analysis (osf.io/ukn7d; Fig. 2f–h; Supplementary Methods) that scaled each gene to the healthy controls of its own cohort and compared the fractions of the admission deficit recovered by the loading and the structural transcripts. In the eight cohorts with a sample near day 3 (253 patients), the loading transcripts were ahead at day 3 in all eight (pooled over the six also sampled near day 7, 0.25, 0.04 to 0.46; patient by patient, the loading part was ahead at about day 3 in 214 of 253 patients, 85%, and at about day 7 in 160 of 210; post hoc), and in those six the structural chains gained ground by day 7 (−0.08, −0.13 to −0.02), which proportional recovery does not predict; in the four of these cohorts whose deficits had not been computed before, both estimates pointed the same way with intervals including zero (0.14, −0.03 to 0.32; −0.07, −0.17 to 0.04). What sets class II apart is not the size of the divergence, which gene sets matched for expression, variability, and admission deficit also reached (75th percentile of 10,000 draws; registered; Fig. 2i), but its direction: the loading transcripts were ahead at day 3 in all eight cohorts with that window, a pattern found in 0.2% of matched draws and in one of six divisions of other gene programs (post hoc; Fig. 2i; Supplementary Methods). Estimated cell proportions did not account for the early lead: at a given admission deficit, the day-3 lead of 0.67 control SD (0.44 to 0.89; eight cohorts) was 0.59 (0.33 to 0.85) and 0.55 (0.30 to 0.80) after adjustment by two deconvolution methods; the later change kept its direction, with intervals including zero before and after adjustment (time-stamped before computing (data seen); Fig. 2j; Supplementary Methods). The registered analysis, planned and run on the processed matrix, left out the daily sepsis series (GSE54514; 29 patients) for want of an admission deficit, a consequence of that matrix not corresponding to its sample identifiers (Cohort table of GSE54514, Methods of the main text). In a post hoc addition, the series meets the registered rule with its non-normalized table (first-day deficit S −2.87 and L −5.58 control SD, both at or below −0.5; 18 controls), and the loading transcripts were ahead at day 3 in it too (0.12, 0.05 to 0.20), so that they were ahead in nine of nine cohorts (282 patients), a pattern found in 0.13% of matched draws; the pooled value over the six cohorts with three windows is unchanged, because this series has two.

#### Stimuli and treatment act unequally on the two arms

Defined stimuli and a randomized drug moved the two arms unequally, interferon-γ and hydrocortisone acting more on the structural chains and lipopolysaccharide more on the loading machinery (Fig. 3). In monocytes of 363 healthy donors,[59] interferon-γ raised structural RNA by 1.02 and loading RNA by 0.32 (log2) and lowered balance in 361 (Fig. 3a), whereas lipopolysaccharide lowered balance by reducing loading RNA while CIITA fell (Fig. 3b, c). In patients at sepsis recognition the picture differed: the interferon-γ score rose with level (ρ 0.49) and not with balance (ρ −0.03; Fig. 3d), and at a given value of the other arm it leaned to the loading machinery rather than the structural chains (partial correlations 0.41 and 0.12; difference 0.29, 0.04 to 0.52), which neither cell scores nor severity explained (post hoc; Supplementary Methods).

CIITA tracked level and not balance in classical monocytes of two sepsis cohorts (Fig. 3e).[4,55] The loading arm also depended less on CIITA: in sorted mouse tumor cells lacking CIITA (time-stamped before computing),[11] loading transcripts fell about three-quarters as much as structural chains (Fig. 3f).

In a randomized trial of hydrocortisone in septic shock,[14] structural RNA rose over 24 hours with placebo but not with hydrocortisone, whereas loading RNA rose in both arms (Fig. 3g, h), so hydrocortisone raised balance relative to placebo by 0.18 (0.05 to 0.32; trial arms of Fig. 3i); two further randomized trials of a glucocorticoid, in burn shock and in dengue, did not replicate this (Supplementary Methods). Severity also pressed the structural chains: on the first day of septic shock they fell more in patients with higher SAPS II scores (SAPS II strata of Fig. 3i).[8]

The shift in balance was also visible in protein: CD74 fell relative to HLA-DRA in all nine monocyte specimens from septic shock to discharge, as RNA did in most patients (Fig. 3j, k).[37] A second proteome, of mononuclear cells in COVID-19, did not repeat it (Supplementary Methods).

#### Loading leads early and structural chains gain later

In IMMERSE and ANEMONES, sampled at entry to intensive care, at day 5, and at discharge,[1,2] loading transcripts first gained on the structural chains and then lost ground (Fig. 4a, b); balance rose from entry to day 5 in both cohorts, each with an interval excluding zero (Supplementary Fig. 5B; with two cohorts, the random-effects interval of their pool is wide, 0.41, −0.87 to 1.69). The early rise was also present among all patients sampled at day 5, not only those who reached discharge (Fig. 4c). Both gene groups kept rising throughout; what changed was which of them gained more (Fig. 4d).

This course held with four distinct samples in IMMERSE (in ANEMONES the interval included zero; Supplementary Fig. 7A) and in one series sampled within the first days, but not in the daily sepsis series, in which balance rose by 0.084 and then by 0.125 (difference +0.042, −0.128 to 0.212; the later change smaller than the earlier in 14 of 28 patients).[8,47] Balance read from two sets of monocytes of one specimen agreed (Fig. 4g; Supplementary Fig. 9A).[4,54–56]

Against healthy controls of the same series, balance in ANEMONES was raised on days 2 and 5 and at ICU discharge differed by −0.29 to 0.77 control SD (90% interval), while level was still below that of controls (Supplementary Fig. 8A);[2] after blunt injury balance lay within a margin of ±0.5 control SD by 168 hours (−0.25 to 0.39; post hoc), while level stayed low (Supplementary Fig. 8B; Supplementary Methods).[17]

Balance was not a function of level. In the 116 patients with blunt injury, the level barely moved while its parts moved apart, so one value of the level can stand for different states, and at matched level the later-minus-earlier contrast was negative on average in all seven three-sample series (Fig. 4e). On the level–balance plane, sepsis moved mainly along level and injury mainly along balance (Fig. 4f). No single gene drove the contrasts (Fig. 4h).

In a test registered before the data were opened (https://osf.io/wxyca), the later fall was found within blood monocytes of an independent COVID-19 cohort:[10] by the registered primary test, a paired comparison of monocyte balance at a patient's last stage of sampling, day 9 or later, with the nearest earlier stage, balance fell (Hedges g −0.49, −0.75 to −0.24; one-sided $p = 6.6 \times 10^{-5}$), in 46 of 66 patients, while level rose (Fig. 4i, j). As the registration requires, we state beside this result that the annotated division of the nine genes ranked 18th of the 84 possible three-versus-six divisions (Supplementary Methods). In mononuclear phagocytes of a second COVID-19 cohort,[13] it fell from day 0 to day 7 in 86 of 137 patients (−0.15, −0.23 to −0.08; Fig. 4k; time-stamped before computing (data seen)).

#### The clinical assay reads the level

The two axes related differently to the protein that clinicians measure (Fig. 5). In paired classical-monocyte samples of nine adults with sepsis, changes in surface HLA-DR tracked changes in transcript level ($\rho = 0.88$, 95% interval 0.42 to 0.98), whereas for changes in balance the interval included zero ($\rho = -0.17$, −0.75 to 0.56; Fig. 5a and Supplementary Fig. 10).[4] In 60 patients with bacteremia, changes in whole-blood HLA-DRA RNA between visits followed changes in monocyte surface HLA-DR (Spearman $\rho$ 0.63 and 0.40 over two intervals; post hoc; Fig. 5d).[5] In 212 patients of a second COVID-19 cohort, surface HLA-DR likewise followed level (standardized coefficient 0.65, 0.53 to 0.76), but the two criteria fixed beforehand for its not registering balance were not met (balance 0.18, 0.04 to 0.32; Supplementary Methods). With the two arms entered in place of the two axes, the change in surface HLA-DR lay with the loading transcripts (0.53, 0.30 to 0.78) and not with the structural chains (0.00, −0.26 to 0.25); the two changes were correlated at 0.92, and the coefficient of balance did not hold without the three most polymorphic chains, so this division is imprecise (Fig. 5e; time-stamped before computing (data seen)). In single classical monocytes of 36 samples, surface HLA-DR followed transcript level (coefficient 0.67, 0.65 to 0.70) and, at a given level, balance only weakly (−0.06, −0.09 to −0.04; time-stamped before computing (data seen); Fig. 5f–h; Supplementary Methods).

#### Level carries the risk of death

Level carried the risk of death (Fig. 6). In nine cohorts with 1,548 patients,[42–45] a lower level at the first sample went with death (odds ratio per standard deviation 0.68, 0.59 to 0.79), independently of cell-type and inflammatory scores, whereas balance did not (0.92, 0.79 to 1.07; time-stamped before computing (data seen); Fig. 6a; Supplementary Methods).

A registered test in a cohort whose outcome had never been related to class II confirmed the risk carried by level. In 190 patients sampled within 24 hours of sepsis recognition in the emergency department, whose course was adjudicated after discharge (osf.io/43yck), a lower level went with an adverse course, chronic critical illness or early death (odds ratio per SD 0.54, 0.37 to 0.80; area under the curve 0.66; Fig. 6a), also after adjustment for severity (0.63, 0.41 to 0.96) and for estimated cell proportions (0.61, 0.37 to 0.98). In a registered test in three cohorts never opened by the study (381 patients, 64 deaths), level again carried the risk (odds ratio 0.53, 0.39 to 0.73; Fig. 6a; Table 1).

A later level carried more than the first. In an external cohort of 383 patients hospitalized with COVID-19,[12] with level as a time-varying covariate, the most recent value went with death (hazard ratio per SD 0.47, 0.38 to 0.57), beyond that day's severity (0.62, 0.49 to 0.77) and when at least 2 days old (0.49, 0.40 to 0.61); it added to the first value, which added nothing to it (Fig. 6b; Supplementary Methods). At a fixed landmark on day 7 (116 patients, 34 deaths), a lower level went with later death (0.48, 0.35 to 0.66; Fig. 6c; Supplementary Fig. 12A). In a septic shock series from the group that reported surface HLA-DR in 1,023 patients,[9,63] the level on day 2 or 3 went with death (odds ratio per SD 0.35, 0.16 to 0.74) and day 1 added nothing (0.95, 0.44 to 2.08; time-stamped before computing (data seen); Fig. 6d; Supplementary Methods).

A change in which arm carries the risk with sample order was not shown. In the nine cohorts with three samples and recorded deaths, the loading machinery leaned toward carrying it at the first sample (L 0.61, 0.34 to 1.09; S 0.92, 0.56 to 1.52) and at the third the structural chains went with death and the loading transcripts pointed the same way (S 0.53, 0.32 to 0.86; L 0.65, 0.37 to 1.14), but the change of the contrast between the arms, −0.63 (−1.78 to 0.54; time-stamped before computing (data seen)), had an interval that included zero, as it did without the daily sepsis series (−0.35, −1.54 to 0.92); in the external cohort the change did not reach significance ($p = 0.25$; Supplementary Methods). At sepsis recognition in the registered cohort the loading machinery, not the structural chains, carried the risk (L 0.52, 0.32 to 0.86; S 0.89, 0.57 to 1.39; Fig. 6e), against the direction that registration had stated for this sample: it had omitted the earlier time-stamped prediction, and an update on the registry records the omission (Table 1). In the three unopened cohorts the registered primary contrast of the two arms at the first sample pointed the predicted way, the loading arm carrying more of the risk (−0.23, −1.61 to 1.15; L 0.65, S 0.82 per SD; Fig. 6e, f), but at 16% power for the expected effect it was too small to decide.

The widening of the gap in the structural chains between those who later died and survivors depends on one cohort, the daily sepsis series of 29 patients, and is shown only without it: in seven cohorts with recorded deaths (193 patients, 39 deaths), the gap widened from the first to the third sample by 0.43 SD (−0.17 to 1.03; a secondary measure; time-stamped before computing (data seen); Fig. 6g; 0.38, −0.39 to 1.16, without the cohort with most deaths), and by 0.75 SD (0.09 to 1.41) without the daily sepsis series. The larger rise of balance in those who died depends on that series too, being shown only with it (+0.113, 0.004 to 0.230; post hoc; +0.114, −0.012 to 0.242 without it); the smaller rise of their structural chains is shown only without it (−0.244, −0.555 to 0.058; −0.361, −0.723 to −0.013 without it); the loading machinery did not differ (−0.130, −0.414 to 0.169; −0.247, −0.579 to 0.087 without it). At the third sample, with both arms in one model (409 patients of the nine cohorts, 78 deaths), the structural chains went with death (odds ratio per SD 0.54, 0.29 to 0.98; 0.52, 0.28 to 0.96 without the daily sepsis series) and the loading transcripts pointed the same way (0.64, 0.36 to 1.14; 0.66, 0.36 to 1.20 without it; Fig. 6h). Patients whose structural chains rose less than expected from their first two samples died more often: the odds of death rose by 1.70 per SD of the shortfall (1.30 to 2.22; time-stamped before computing (data seen)), with eight of the nine cohorts that had three samples and recorded deaths pointing the same way (the daily sepsis series, 0.79, 0.32 to 1.95, did not) and no heterogeneity (Fig. 6i; Supplementary Data 2). A registered replication of the missing late fall in balance, in three cohorts held out from that question, pointed the same way (57 patients, 12 deaths; odds ratio per SD 1.59, 0.74 to 3.40; planned power 0.42 to 0.57; Fig. 6i; Table 1). In the 409 patients of the nine cohorts of Fig. 6i, all alive at the third sample, the first-sample level barely separated those who later died within cohorts (area under the curve 0.55); in the same patients the shortfall raised the area to 0.65 and the third-sample level to 0.72 (Fig. 6j). The shortfall is largely the same information as the third-sample level: given that level its odds ratio was 0.99 (0.63 to 1.55) in the seven cohorts of the screen (1.27, 0.77 to 2.11 without the daily sepsis series; time-stamped before computing (data seen); Supplementary Methods). Balance added nothing to the third-sample level: the area under the curve was 0.72 with and without it (Fig. 6j), and with level and balance in one model the odds ratio per SD was 0.34 (0.25 to 0.48) for level and 1.11 (0.67 to 1.83) for balance (1.16, 0.69 to 1.96, without the daily sepsis series; time-stamped before computing (data seen)). Balance was not shown to go with death when the endotype scores and both levels were in the model (odds ratio 1.13, 0.80 to 1.60; 1.17, 0.81 to 1.70 without the daily sepsis series; time-stamped before computing (data seen)), nor beyond the third-sample level with the admission level also in the model in the nine cohorts (1.05, 0.79 to 1.40; 1.08, 0.80 to 1.47 without that series; time-stamped before computing (data seen); Supplementary Methods). At the third sample, a level in the lowest third of the cohort with a balance above its median marked 85 of 409 patients (21%), of whom 41%

died, against 13% of the rest (odds ratio 5.75, 3.18 to 10.40), and these patients carried 35 of 78 deaths (time-stamped before computing (data seen); Fig. 6k; Supplementary Methods). Most of the separation came from level; within its lowest third, a high balance pointed the same way (1.50, 0.63 to 3.62).

#### The balance moves with the clinical course

Together, the two axes moved with the direction of the clinical course. Pairs of consecutive samples were classified by fixed thresholds (time-stamped before computing (data seen)): in the external cohort, 6 of 16 pairs from moderately ill patients in which level fell while balance rose coincided with worsening, against none of 13 in the opposite state, and in a second COVID-19 cohort[13] none of 43 and 30 of 142 improved (Fig. 7a). Between consecutive samples, balance rose with worsening in four series (pooled standardized difference +0.43, 0.15 to 0.71; post hoc) and fell with improvement in the second COVID-19 cohort (−0.15, p 0.0007; Supplementary Methods).

A model fitted in IMMERSE and ANEMONES and then held fixed recovered the concealed order of 82 of 97 held-out patients with septic shock or injury from the direction of balance, against 50 from level (Fig. 7c; Supplementary Fig. 13). In two independent cohorts chosen on design alone, of ventilated adults[20] and of adults hospitalized with influenza,[21] it ordered 47 of 60 patients (level, 29); in seven cohorts without sepsis, timed from enrollment,[22–28] it ordered 59 of 116 against 55 for level, near chance (Fig. 7c; Supplementary Fig. 14). Why the rule did not carry to these cohorts is not established (Discussion); it did not order better than chance in three cohorts sampled only within the first days either (Fig. 7d);[32–34] where onset was known, the direction of the change in balance relative to 72 hours gave a balanced accuracy of 0.67 (Fig. 7e).

Without any fitting, where the onset of illness or injury was known (nine cohorts, 283 patients), balance mostly rose in intervals before 72 hours and fell in those after it (balanced accuracy 0.67, 0.62 to 0.71), whereas the direction of level did not differ (48% and 53% rising; time-stamped before computing (data seen); Fig. 7e; Supplementary Methods).

Balance is not another endotype. Across 26 adult cohorts (707 patients; consensus subtypes, 17 cohorts and 426 patients), the Sweeney scores[64] explained half of the variance of level between patients and the quantitative sepsis response signature,[43,61] computable in 24 cohorts (624 patients), a third, whereas neither explained balance beyond chance, and the consensus subtypes[62] read it only weakly (Fig. 7f). In the registered emergency-department cohort, balance was again not explained by the endotypes ($\rho$ with SRSq 0.08, 90% interval −0.05 to 0.20; $R^2$ on the Sweeney scores 0.05, against 0.39 for level; Fig. 7g–i; Table 1). Within every endotype, balance ordered a patient's samples better than level (Fig. 7j).

#### Change within monocytes and cell redistribution

The shift in balance arose within monocytes as well as from changes in which cells circulate, which whole-blood RNA mixes (Fig. 8). Dividing each change in balance between cell proportions and expression within cell types (Fig. 8a) placed the early rise within cells, in sepsis[50] and after injury.[53] Once blood cell shares were removed, a change within cells remained in the early rise, with worsening and with improvement in one cohort each, and in the convalescent fall (Fig. 8b; Supplementary Fig. 15D).

In three single-cell collections annotated by a rule that excluded the class II genes (134 adults, about one million cells),[36,54,55] the difference in balance between sepsis and health lay inside classical and CD16 monocytes (Hedges g 1.57 and 0.96), whereas B cells lost level with balance unchanged (Fig. 8d; time-stamped before computing (data seen)).

In nine adults sampled in acute sepsis and in convalescence,[4] summing counts by cell type, the fall within classical monocytes recurred in all nine (mean change −0.69; post hoc) (Fig. 8f, g). From acute sepsis to convalescence in nine adults,[4] cell shares carried −0.28 (−0.37 to −0.21) and change within monocytes −0.22 (−0.31 to −0.11) of a fall of −0.49 in whole blood, enough for the reading rule to call the fall compositional (post hoc). Within classical monocytes of these nine adults, the primary measure, the mean over single cells, gave a change of −0.12 with an interval crossing zero. In bulk blood, the contrast remained after adjustment for cell-type scores in two of three cohorts (Supplementary Fig. 16C, E). Neutrophils supply a fifth of loading transcripts but almost no structural transcripts (Fig. 8h).

In the cohort of the registered test, the fall held in cells annotated as CD14 monocytes and was not seen when all mononuclear cells, one in seven of them monocytes, were summed. Annotating every mononuclear cell of that cohort by the same rule showed why: B cells carry more than half of the class II transcripts and did not change (Fig. 8i; time-stamped before computing (data seen); Supplementary Methods).

What the balance of the pathway could mean for presentation is shown by published data, re-read here: adding HLA-DM to an HLA-DR4 line almost abolished CLIP-containing peptides (43% against 0.015% of peptide ion signal), and in primary monocytes of an HLA-DR1 system the response to intact antigen, which needs processing in the presenting cell, separated from the response to supplied peptide independently of surface HLA-DR, though not in an HLA-DR3 system (Fig. 5i, j; post hoc; Supplementary Fig. 11).[39,41] This was not measured in patients.

### Supplementary Note 2

**The observation that began the study, and the hypothesis on the history of the pathway.** The study began from a clinical observation: after admission, patients who will die and those who will survive grow apart, while sepsis and other critical illness grow alike; we asked whether class II shows the same. The observation that began the study is borne out only in part: in level, those who died and those who survived moved apart by 0.43 SD (−0.26 to 1.11; 0.73, 0.08 to 1.38 without the daily sepsis series, so the widening in level depends on that series), whether sepsis and other critical illness converge could not be decided (−0.12, −0.94 to 0.70), although a forecast of the later structural change learned outside infection carried to sepsis ($R^2$ 0.24) and not the reverse (0.05; no interval computed), and in a COVID-19 cohort those who died were already 1.03 SD lower at admission (Supplementary Methods).

Our hypothesis is that the pathway carries its own history: past exposure resets how it responds, and a structural lag that shows late as a high balance is its trace. In our version the history acts downstream: a long, deep structural lag, seen as a high balance, itself sets the loading capacity per cell low, and that capacity recovers more slowly than the chains, as class II expression is set lower after endotoxin exposure;[65] a later fast structural rebound then outruns it, and the imbalance can turn recovery into worsening. The danger of a lag and the danger of a fast rebound are two stages of one process, so the risk lies in history and rebound together, not in either alone. In a competing version it acts upstream: past exposure blunts the chains' response to the signals that drive them. In endotoxin-tolerant mononuclear cells of six donors (GSE46914), interferon-γ raised the loading machinery more than the structural chains (balance +0.25, 0.04 to 0.44; exact $p = 0.094$; time-stamped before computing), the opposite of its effect in resting monocytes of other donors, a comparison across data sets, not a test. Where structural recovery falls short, CIITA should recover without the chains under the upstream version, and with them before they fail under ours. With three sparse samples, the structural shortfall that marked death cannot separate chains that never caught up from chains that overshot and fell back between draws. In analyses time-stamped before computing (data seen), patients in seven cohorts whose chains rose and then fell back were not shown to die more often (5 of 23 against 29 of 131; within-cohort difference 0.140, −0.074 to 0.329; a comparison declared descriptive in advance), and three primary tests of the shape did not pass; deep early lag × fast catch-up gave 1.14 (0.92 to 1.40) for death in nine cohorts; in one of them only rebound × duration of illness, in its secondary layer, reached 1.56 (1.00 to 2.42); and the registered test could not be evaluated (osf.io/jhcz5; Supplementary Methods). A lag imposed by hydrocortisone differs from one left by disease, and slowing the rebound could protect. Table 2 states the four predictions that follow (M1 to M4) and what would refute each; testing them needs dense serial samples with same-draw protein, from entry to the acute phase to beyond day 7.

#### Supplementary Methods

The Methods describe the data and the main procedures. This section gives the statistics summarized in the Results and, for each further analysis, its specification as written in the deposited protocols and its full results. Each analysis carries one of the three labels defined in the Methods. Analyses described below as specified or written before computing under Amendments 1 to 22 or 26 of the study protocol are post hoc under those definitions, because the protocol was time-stamped only after they had been run; those under Amendments 23 to 25, 27 to 38, and 40 to 42 were time-stamped before computing, with the data seen unless stated.

Cohort table of GSE54514 and analyses without the cohort. For GSE54514 (the daily sepsis series: 29 patients, 7 deaths, 87 samples on days 1 to 3, except one on day 4) the non-normalized table of the record was used (Methods, Cohort table of GSE54514). Sex-specific transcripts (XIST and Y-linked genes) disagreed with recorded sex in 49 of the 87 samples of the processed series matrix and in none of the non-normalized table; in the processed matrix the three samples of 24 of the 29 patients disagreed with one another in predicted sex, in the non-normalized table those of none. The patient number, day, and vital status of the 87 samples agreed with the GEO annotation (29 patients, 7 deaths). Every analysis reported here that includes this cohort was computed from the non-normalized table with all other inputs, code, and seeds unchanged (66 steps; the check values written into the archived scripts were updated, and three steps without an archived script, the early-series estimates, the pooled change by time bin of Supplementary Fig. 16B, and the rebuild of this cohort in the registered analysis, were written anew by the same rules), and again without the cohort (64 steps; 380 patients and 71 deaths in the nine-cohort analyses); all steps completed. One further step, the first-interval model and the shortfall forecasts of the Mount Sinai cohort that are trained on the tables of other cohorts, was run afterwards under its own plan, time-stamped before computing (21:15:28 GMT, 23 December 2026; results time-stamped at 21:15:49 GMT, before they were read). Three audit steps of Amendment 35 (parts 8 to 10; Supplementary Data 2) were rerun afterwards with the archived scripts unchanged, without a plan time-stamped before computing. Three further items were computed afterwards under a second plan, time-stamped before computing (22:39:04 GMT, 23 December 2026; results time-stamped at 22:42:11 GMT, before they were read): the first-interval comparisons, with the coefficients refitted on the training table that holds the non-normalized values in place of the coefficients written into the scripts; the pooled within-series $R^2$ of balance on the inflammation score in the sepsis cohorts, with the values of this cohort rebuilt from the non-normalized table and the other ten series taken from the stored sample table; and the calibration of the two-gene proxy (Supplementary Data 2), which did not change. The estimates below for analyses that include GSE54514 are those computed from the non-normalized table (22 and 23 December 2026); every estimate of the nine-cohort analyses is in Supplementary Data 2 for both sets (sheet 'Without GSE54514' for the second). A second program, written independently in R without the archived code, agreed in 82 of 82 values with the non-normalized table and in 79 of 80 without the cohort; the one difference was the number of patients, which the archived script had fixed at 409 instead of the 380 analyzed. The first run was stopped before any result was read, because two steps failed for want of a declared dependency (three were missing and all were added); the plan was time-stamped again (08:48:07 GMT, 22 December 2026) and the run repeated from the start. The plan and scripts were time-stamped before computing (data seen) and the result files (09:06:54 GMT) before they were read; all are deposited with the code.

Statistics summarized in the Results. Recovery in pneumonia: in pneumonia, S rose by 1.12 and L by 0.86; with M as the mean of the two DM chains, $B = (M - S) + (CD74 - M)/3$, and the fall in balance came from HLA-DM relative to structural chains (−0.231) and from CD74 relative to HLA-DM (−0.033). Across cohorts and in protein: later change in the four cohorts in which the shift was found, $g = -0.55$ (95% interval −0.94 to −0.17); in the seven selected by fixed criteria, pooled post hoc, −0.27 (−0.49 to −0.05). Whole-blood HLA-DRA RNA against monocyte surface HLA-DR, $r = 0.63$ from days 1–2 to day 7. Death: 365 deaths among 1,548 patients; $I^2 = 0\%$ for level; ratio of the two odds ratios 0.75 (0.60 to 0.93); the association of level persisted with lineage or inflammatory scores in the model. Proteome: HLA-DRA rose by 0.87 log2 units and CD74 by 0.28. Intensive care: late-minus-early difference in balance −0.215 (−0.355 to −0.075) in IMMERSE and −0.411 (−0.777 to −0.080) in ANEMONES; early rise averaged over every patient sampled at day 5, +0.10 and +0.21 (36 and 68 patients); two readings from disjoint monocytes, $r = 0.66$ to 0.96; with phase added, held-out error of the gene-wise model 32% lower after injury and 10% lower in septic shock. Cells: within classical monocytes, convalescent fall −0.69 (−0.97 to −0.42) with counts summed by cell type and −0.12 with single cells averaged; the mixture model driven by marker scores predicted on average 79% of the share-only change. CIITA, stimuli, and hydrocortisone: partial rank correlations of CIITA with level 0.81 and 0.93 and with balance 0.06 and −0.13; change in balance after interferon-γ −0.70 and after lipopolysaccharide −0.45 (2 hours) and −0.62 (24 hours); structural RNA over 24 hours +0.219 with placebo and +0.007 with hydrocortisone; burn shock trial +0.101 (−0.097 to 0.298); structural change in the higher SAPS II stratum −0.446 (−0.772 to −0.120). Ordering: difference in correct ordering between balance and level, 33 points (22 to 44); change in Brier score −0.073 (−0.117 to −0.029); correct ordering after injury rose from 36 to 66 of 76 patients; the annotated HLA-DM pair ranked fifth of 252 equal-sized assignments; the vote without fitted coefficients was correct in 98 of 127 held-out participants.

Results that the main text summarizes are given here in full. Recovery in pneumonia. Both DQ chains gained on their DR counterparts in 40 of 50 patients with pneumonia (Supplementary Fig. 3). Because HLA-DQA1, HLA-DQB1, and HLA-DRB1 are polymorphic and were quantified without patient-specific HLA references, the order among the chains may partly reflect allele-dependent quantification; the paired design removes allele effects that are constant within a patient. Across cohorts and in protein. All five patients with sepsis whose balance fell had rising surface HLA-DR and CD86. For the nine patients of Fig. 5a, the 95% intervals of $\rho$ (Fisher transformation with the Bonett-Wright standard error) were 0.42 to 0.98 for level and −0.75 to 0.56 for balance, and with each patient left out in turn $\rho$ was 0.83 to 0.98 and −0.36 to 0.07; these intervals and the leave-one-out range were added after review and were not specified in advance. Surface values are antibody-derived tag counts on their own scale, so ranks are compared there. In a linear supplement (time-stamped before computing (data seen); Supplementary Fig. 10), with the three changes standardized, level alone explained 77% of the variance of the change in surface HLA-DR (coefficient 0.88, 0.45 to 1.31). Adding balance left that slope unchanged (0.87, 0.44 to 1.31) and added 4% (coefficient −0.19, −0.63 to 0.25; partial correlation −0.39; −0.40 to −0.06 with each patient left out in turn); level and balance were uncorrelated ($r = -0.02$). The product of the two, fitted for description only, was −0.26 (−1.15 to 0.64), and the correlation of level with surface HLA-DR was 0.89 in the five patients whose balance fell and 0.93 in the four in whom it rose. By the reading fixed in advance, there is no evidence that balance changes the linear relation of level with surface HLA-DR; nine patients cannot exclude a moderate effect. Fitted separately (an addition time-stamped before computing), the slope of surface HLA-DR on level was 3.30 (0.18 to 6.42) in the five patients whose balance fell and 2.02 (−0.35 to 4.38) in the four in whom it rose; the difference, 1.28 (−1.57 to 4.13), ranged from −1.06 to 2.49 with each patient left out in turn, so the slopes were not shown to differ. With a common slope, the line of the patients whose balance fell lay 0.55 higher (−0.60 to 1.69; 0.31 to 0.81 with each patient left out). That is the direction expected from the definitions: the change in structural RNA equals the change in level minus half the change in balance, and surface HLA-DR, the product of the structural chains, correlated with the change in structural RNA ($r = 0.90$) at least as closely as with that in loading RNA (0.81). The two lines thus differ in height more than in slope, although with five and four patients neither difference excludes zero. In the monocyte proteome, omitting each technical injection in turn gave −0.69 to −0.48 for the change in CD74 relative to HLA-DRA. Intensive care. Among patients with all three samples, the balance rose by 0.057 to day 5 and fell by 0.158 afterward in 26 IMMERSE patients, and rose by 0.283 and fell by 0.128 in 25 ANEMONES patients; 14 patients in each cohort showed the rise followed by the fall, and the contribution of DM relative to structural chains fell by 0.191 and 0.428 between intervals (two-cohort Holm-adjusted $p = 0.064$). In 26 patients with septic shock sampled within 30 minutes of starting vasopressors and at 24 and 48 hours (Cazalis et al., 2014), on arrays with five of six structural chains, the balance rose by 0.285 over the first interval and by 0.017 over the second (difference −0.269, 95% interval −0.363 to −0.174; negative in 22 patients); in 28 patients with sepsis sampled at three visits in intensive care (Parnell et al., 2013), it rose by 0.084 and then by 0.125 (difference +0.042, −0.128 to 0.212; negative in 14). In ANEMONES, with 124 patients on day 1, balance did not differ from that of the 30 controls on day 1 (+0.05, −0.10 to 0.19) or at discharge (+0.07, −0.12 to 0.26); after blunt injury it was 0.45 below that of 37 controls within 12 hours (−0.61 to −0.30). In the four single-cell sources, the order of two participants matched on level and surface HLA-DR was reproduced between disjoint sets of monocytes in 36 of 40, three of five, 10 of 10, and 18 of 27 pairs. The later-minus-earlier contrasts also kept their sign when HLA-DRA alone or the three α-chain genes represented structure. Cells. Adjustment for the six lineage marker scores changed the later-minus-earlier difference from −0.41 to −0.42 (−0.70 to −0.10) in ANEMONES and from −0.58 to −0.57 (−0.70 to −0.44) after injury. CIITA, stimuli, and hydrocortisone. CIITA RNA also tracked surface HLA-DR (0.71 in both cohorts), largely through structural RNA. In monocytes from healthy donors, interferon-γ raised CIITA by 1.32; with lipopolysaccharide, structural RNA rose and loading RNA fell at 2 hours, and at 24 hours both had fallen, loading RNA by 2.36 and structural RNA by 1.74. In whole blood the partial correlation of the change in CIITA with the change in balance at a given level was 0.34 to 0.70 in four cohorts of sepsis, septic shock, or pneumonia, 0.15 in the fifth, and −0.20 and −0.07 in the two injury cohorts. In 28 patients with septic shock sampled within 30 minutes of starting vasopressors and again at 24 hours (Cazalis et al., 2014), structural RNA fell in 12 of 14 patients in the higher SAPS II stratum (mean −0.335) and in four of 14 in the lower stratum (mean +0.111), while loading RNA changed by +0.013 and +0.420; the difference in structural change was −0.443 after adjustment for starting structural RNA, age, and sex, and the balance rose by 0.348 and 0.308. A score of six glucocorticoid-induced transcripts rose with hydrocortisone (+0.72 against placebo, 0.54 to 0.90) and fell across samples in IMMERSE, ANEMONES, and injury. Ordering. After injury the gain of the fixed model persisted with changes expressed per day (−0.094); against the stronger comparator the Brier score fell from 0.179 to 0.109, and with four distinct samples the scores with and without the DM feature were 0.046 and 0.045. The vote was correct in 66 of 76 patients after injury and in 32 of 51 in the intensive care series. The pneumonia cohort reported reduced monocyte cytokine production on lipopolysaccharide challenge at admission and its restoration at 1 month (Brands et al., 2021), but individual values are not public.

A second proteome. Public proteomes of blood cells were audited for coverage, and the two in which class II proteins were measured in patients were analyzed by a plan written before any abundance was compared (audit protocol, Amendment 28); both data sets had been seen. In mononuclear cells of patients with COVID-19 sampled at admission, after 7 days, and 30 days after hospital discharge (PXD040245; the last visit is labeled D30 in the deposited tables) (Figueirêdo Leite et al., 2023), HLA-DRA and CD74 were the only class II proteins quantified, each as a ratio to a pooled reference within a labeling batch. The primary comparison, the change in log2 CD74 minus log2 HLA-DRA from admission to 30 days after discharge, was +0.009 (−0.306 to 0.346; 12 patients, 7 with a fall; exact $p = 0.93$), so the monocyte result did not repeat: HLA-DRA rose by 0.421 (0.184 to 0.651; 14 patients) and CD74 by 0.359 (−0.011 to 0.696; 13). In a second data set of COVID-19 with mononuclear-cell protein and whole-blood RNA of 19 donors at one time (PXD040703), RNA balance did not track protein balance across donors (Spearman −0.04, −0.51 to 0.43, six proteins), and level did so weakly (0.37, −0.10 to 0.71). Both differ from the monocyte proteome in disease, cells, and method; the manuscript has no second data set for a change of balance in protein. A second program reproduced the estimates.

Details of the results summarized in the main text. Recovery in pneumonia: among structural chains, DQ, DP, and DR rose by 1.33, 1.10, and 0.93; this ordering did not extend to acute illness (DQ − DR, −0.20, −0.46 to 0.06, across ten three-sample series). Across cohorts and in protein: the later fall ranged from $g = -0.85$ to −0.24 in the four cohorts first examined ($I^2 = 20\%$) and from −0.56 to −0.20 in the seven selected by fixed criteria ($I^2 = 0\%$), whose pooled estimate was computed after the order test there had failed; with the two independent cohorts chosen on design, the pooled fall across 13 cohorts was −0.40 (−0.53 to −0.27). The prediction interval for a further cohort was −0.51 to −0.04 in the seven and −0.53 to −0.27 across the 13 ($I^2 = 0\%$ in both, with upper limits of 71% and 57%), and with each cohort left out in turn the pooled fall was −0.29 to −0.26 and −0.42 to −0.36 (continued protocol, Amendment 21). Balance rose over the first days of intensive care in both ICU cohorts (g = 0.33 and 0.45; pooled 0.41, −0.87 to 1.69), and CD74 fell relative to HLA-DRA in pneumonia RNA, adult sepsis RNA, and septic shock protein (g = −0.69, −1.02, and −1.51; pooled −0.92, −1.86 to 0.02). In bacteremic sepsis, changes in HLA-DRA RNA and surface HLA-DR correlated at 0.63 (0.42 to 0.79) from days 1–2 to day 7 and at 0.40 (0.17 to 0.60) from day 7 to day 14, and at 0.30 and 0.31 after accounting for starting values and severity group; after injury the partial correlation of level with surface HLA-DR was 0.75 (0.22 to 0.93; Holm-adjusted $p = 0.008$), and DM relative to structural chains added −0.06. In the monocyte proteome, HLA-DRA and CD74 were each supported by at least two distinct peptides in all nine specimens at each stage; the interval for CD74 relative to HLA-DRA is a Welch interval, independent of pairing; all nine changes were negative under pairing by specimen suffix (two-sided sign-flip $p = 0.0039$); HLA-DM and HLA-DQ were detected too sparsely to test the full balance. Intensive care: in ANEMONES, level was 1.75 below that of 30 healthy controls on day 1 (−1.94 to −1.56) and 0.79 below at discharge from intensive care (−1.03 to −0.55), and balance differed from controls on days 2 and 5 (+0.17, 0.02 to 0.31, and +0.31, 0.15 to 0.46; secondary comparisons, not corrected); after injury, balance differed from that of 37 controls at 96 hours by +0.08 (−0.07 to 0.22). Balance was nearer control values than level at ICU discharge and at 96 and 168 hours after injury (difference in absolute z 1.3 to 2.6) and equivalent to controls within half a control SD only at 168 hours. After injury, level changed by −0.01 and +0.06 from the first sample while balance rose by 0.53 and 0.48. The gene-wise model lowered held-out error by 32% (21% to 43%) after injury and by 10% (1% to 18%) in septic shock and changed it by +2% (−3% to 9%) in the two fitting cohorts; with the state defined from the transcriptome without class II genes, adding phase changed it by −10% to +7% in seven cohorts, with no interval below zero. Cells: the early rise within cell types was +0.22 (0.03 to 0.41) from day 1 to day 3 of sepsis (nine patients) and +0.22 of +0.24 (0.09 to 0.35) from 4 to 72 hours after injury (eight patients), when level fell (−0.67, −1.20 to −0.12, in all cells); the convalescent fall in lineage shares was −0.28 (−0.37 to −0.21) of −0.49, with −0.22 (−0.31 to −0.11) within monocytes in all nine patients. Shifting proportions by the IMMERSE marker changes, with expression within each cell type fixed, gave a later-minus-earlier difference of +0.01 (−0.06 to 0.16 across 26 reference patients) against −0.215 observed, and adjustment for the six lineage scores reduced the observed difference to −0.081 (−0.208 to 0.041) in IMMERSE. Cultured monocytes sampled during sepsis and after recovery (eight samples each, pairing not documented) changed by +0.26 (−0.34 to 0.86). The share-only change of Supplementary Fig. 15D holds expression within each cell type at its acute value; the marker-score model and that change correlated at 0.55 across the nine patients. CIITA, stimuli, and hydrocortisone: the partial rank correlations of CIITA RNA with level were 0.81 (0.59 to 0.95; 26 patients) and 0.93 (0.80 to 0.97; 32 patients) and with balance 0.06 (−0.37 to 0.51) and −0.13 (−0.48 to 0.30). Interferon-γ raised structural RNA by 1.02 and loading RNA by 0.32, so that level rose by 0.67; the changes with lipopolysaccharide were measured in 258 donors at 2 hours and 318 at 24 hours. In the hydrocortisone trial, loading RNA rose by 0.343 in 24 patients given hydrocortisone and by 0.371 in

23 given placebo; all six structural genes contributed in the same direction, and the burn shock trial had 27 patients. In dengue, the 2-day change in balance differed by +0.004 (−0.076 to 0.084) between 123 children and adolescents allocated to oral prednisolone or placebo. The SAPS II difference in structural RNA had a Benjamini–Hochberg q of 0.027, and balance rose in both strata (difference +0.039, −0.174 to 0.253); adjustment for the glucocorticoid and interferon scores changed the later-minus-earlier difference by less than a quarter; in septic shock, HLA-DM alone carried the contrast. Ordering: for each HLA-DM transcript and each structural chain, the model recorded in which interval HLA-DM gained more and used the mean of the twelve signs, with the relative size of the change in level; the search over 2,775 pairs among 75 non-HLA genes chose AGAP3 and DNASE2. Besides blunt injury and septic shock, the held-out series gave −0.086 (classical monocytes from nine patients with sepsis), −0.041 (cardiogenic shock, 11 patients), and −0.006 (a Korean sepsis series, 10 patients; Hwang et al., 2026); $I^2$ = 9%. In septic shock (21 patients sampled at study entry, at about 48 hours, and at day 7 or earlier discharge), the Brier score fell from 0.235 to 0.171 (−0.065, −0.121 to −0.013); in 76 adults sampled after severe blunt injury at a median of 8, 97, and 171 hours, from 0.254 to 0.151 (−0.104, −0.146 to −0.055); against the stronger comparator the difference was −0.069 (−0.105 to −0.033). Level added nothing to balance (82 of 97). The two independent cohorts were 28 ventilated adults sampled on days 1, 3, and 7 of a randomized trial and 32 adults hospitalized with influenza sampled at recruitment, 48 hours later, and in convalescence (22 and 25 ordered correctly). The seven cohorts selected by fixed criteria were four of COVID-19 or acute respiratory distress and one each of candidemia, burn injury, and intracerebral hemorrhage; no cohort exceeded 60%. In the three cohorts sampled within the first days, the later-minus-earlier change in balance was −0.154 (−0.363 to 0.042) and −0.061 (−0.381 to 0.272) on days 1, 3, and 5 of intensive care and +0.333 (0.071 to 0.577) in the first 72 hours after critical injury; the vote was correct in 11 of 19, nine of 21, and six of 21 patients, and over all 61 patients balance ordered 29 and level 30; in the first cohort, balance was still rising at day 5 (+0.331, 0.166 to 0.494).

Recomputation from a fixed screen (time-stamped before computing (data seen); rescreen protocol, Amendment 27). The screen of Amendment 18 was repeated without its exclusion of cohorts analyzed earlier in this study; sample annotation was read by two language-model readers (instances of Claude, Anthropic) blind to the hypothesis, with a third for disagreements, and two clinician authors (X.L. and P.D.) who had not seen the results checked their readings against the records; and every eligible cohort was recomputed by one program from the depositors' files under the sampling rule of Amendment 18. Across the 15 cohorts of adults with all three windows, excluding the two fitting cohorts, the later change in balance was −0.29 (−0.42 to −0.15; $I^2$ = 0%; 247 patients; negative in 13; Hedges g needs at least three patients, so the two patients of one cohort part enter the order rule below but not this pool), the early change was 0.25 (0.02 to 0.49; $I^2$ = 61%; positive in 12), and the later change in series confined to the first days was 0.14 (−0.18 to 0.47). Only one adult sepsis cohort had the three windows, the 21 patients with septic shock of

GSE131411 (later change −0.05, −0.47 to 0.36); every other sepsis series that the screen reached was sampled within the first days only, and a further screen of series not handled before found no adult sepsis cohort with a late sample (rescreen protocol, Amendment 27, part 2). Two series each contributed two cohorts, because their patients had different diseases: acute respiratory distress with or without COVID-19 (GSE273149) and septic or cardiogenic shock (GSE131411); the 15 cohorts thus come from 13 series. Supplementary Data 2 (sheet 'Recomputed cohorts') gives the value of each cohort.

Order rule in the cohorts of the fixed screen (rescreen protocol, Amendment 27). The order rule was scored in the same recomputation, with the cohorts in which it was fitted left out: 16 cohort parts and 249 adults with the three sampling windows (the 247 above and the two patients of a cohort part of mixed candida and bacterial infection). The direction of balance ordered 159 patients correctly (0.64, 0.58 to 0.70) and that of level 113 (difference 0.18, 0.11 to 0.26); with blunt injury added, 264 of 365 (0.72, 0.67 to 0.77). By setting: sepsis, 15 of 23 in two cohort parts, fewer than the 30 patients required beforehand for a reading; other infection, 50 of 84; no infection required, 94 of 142. Settings did not differ (sepsis against the others, permutation $p = 0.94$). In the two cohorts in which the rule had never been scored (burn shock trial, 16 of 18; burns, 6 of 11), it ordered 22 of 29 (0.76, 0.56 to 0.90; level, 7); in the 14 parts scored before, 137 of 220 (0.62, 0.56 to 0.69). Post hoc, the nine parts of the seven cohorts selected by fixed criteria gave 59 of 116 here, as in their own test, and the other cohorts 100 of 133 (0.75, 0.67 to 0.82); the two groups differed (Fisher's exact $p = 0.00007$), and the 16 cohort parts were not alike ($p = 0.010$; proportions 0.33 to 0.89 among those with eight or more patients). This is not a confirmation of the rule: 220 of the 249 patients came from cohorts scored before, and two of the cohorts that carry the excess (ventilated adults and influenza) were chosen by the authors. The rule had been fixed before it was scored in any cohort outside the two in which it was fitted, and those two cohorts were chosen on design alone, before their expression files were downloaded (Amendment 17). The seven cohorts selected by fixed criteria contained no sepsis cohort because that screen removed every series already used in the study. Sensitivity: cohorts of eight or more, 151 of 233; whole blood only, 143 of 218; rule from changes per hour, 152 of 249; each cohort left out in turn, 0.62 to 0.66.

Order rule by the size of a patient's change (post hoc). Computed on 6 December 2026, after all other analyses, from the patient-level tables of the recomputation (Amendment 27) and of the first analyses; the scripts were time-stamped after computing. Within each cohort part of eight or more patients, the third of patients with the largest absolute difference between their later and earlier change in balance was compared with the others. In the 349 adults of the fixed screen and of blunt injury, the rule ordered 98 of 118 patients of that third and 158 of 231 of the others: 22 of 34 and 29 of 66 in the seven cohorts selected by fixed criteria, 38 of 45 and 62 of 88 in the other cohorts of the screen, and 38 of 39 and 67 of 77 after blunt injury. In the adult cohorts sampled only within the first days it ordered 81 of 142 and 153 of 278. In the cohorts as first analyzed, it ordered 30 of 32 and 52 of 65 of the 97 held-out patients, 16 of 20 and 31 of 40 in the two independent cohorts, and

14 of 17 and 23 of 34 in the two fitting cohorts, where the direction of the rule had been chosen. These proportions are those expected from each cohort's mean and standard deviation of that difference under a normal distribution (0.60, 0.83, 1.00, and 0.58 for the third with the largest change in the four groups of the recomputation, against 0.65, 0.84, 0.97, and 0.57 observed), so the greater accuracy among patients with large changes adds no information beyond the mean shift of the cohort and its spread. With one threshold for all cohorts (0.487, the upper-tertile cut among the 133 patients of the screen outside the seven cohorts), the rule ordered 33 of 47 patients above it and 26 of 69 below it in the seven cohorts, and 34 of 45 and 66 of 88 in the others. The reason had been established beforehand (audit protocol, Amendment 35): the order statistic of a single patient was poorly reproducible (0.06, −0.45 to 0.39, between halves of the nine genes; 0.59, 0.26 to 0.78, between two probe sets for the same gene pairs; 0.95 for the same statistic of level), and across 13 cohorts the rule called 225 of 324 patients correctly against 224.3 predicted from each cohort's mean and standard deviation alone.

Completion of sampling (audit protocol, Amendment 41). In every cohort of the recomputation, the first sample of a patient was the earliest taken no later than 24 hours after time zero (the slot rule of Amendment 27); completers were the patients with all three samples and non-completers the other patients with a first sample, and cohorts with at least five of each entered. First-sample level and balance were compared as Hedges g, non-completers minus completers, pooled by random effects with a Hartung–Knapp interval. Across 16 adult cohorts (747 non-completers, 619 completers) the differences were −0.05 (−0.21 to 0.11) for level and −0.08 (−0.27 to 0.10) for balance (Holm-adjusted $p = 0.69$ for both); in the nine adult cohorts in which fewer than half completed, 0.02 (−0.19 to 0.22) and −0.14 (−0.31 to 0.02). Intervals of this width do not exclude small differences. Death was compared in the four cohorts whose sample annotation recorded vital status: odds ratio for non-completers 2.38 (0.89 to 6.32; $p = 0.067$). The death table was seen before the analysis scripts were time-stamped, so that comparison is exploratory.

Added analyses of mixture and of the order rule. Each was written before computing (continued protocol, Amendments 26, 30, 31, 36, and 37; homogeneity protocol, Amendment 38), and all but Amendment 26 were time-stamped before computing; the continued protocol was first time-stamped after Amendments 21, 22, and 26 had been run. All are exploratory, because every cohort had been seen. Mixture: applied to the later interval of the 11 whole-blood cohorts with six lineage scores, the mixing model of Fig. 8c attributed 52% of the mean fall in balance to changing cell shares with sepsis patients as references (5% to 227% across the 26 reference patients) and 23% to 59% with the other reference sets. In the nine single-cell pairs of Fig. 8a the model was calibrated for balance (predicted against exact change 0.79), and the exact share-only component was 70% of the fall. In those pairs, changes in marker scores tracked changes in measured share at $r = 0.97$ for T cells, 0.95 for B cells, 0.91 for NK cells, 0.77 for monocytes, 0.52 for dendritic cells, and 0.12 for neutrophils (slope 0.39). Order rule: cohorts with a recovery sample whose first sample was recorded within 48 hours of onset or injury did not differ from the others (98 of 134 against 134 of 204 correct; $p = 0.57$ over 364 assignments). Abrupt illnesses sampled early were ordered correctly in 147 of 195 patients, but in 42 of 79 without blunt injury. Within nine cohorts, the more severely ill patients were not shown to be ordered correctly less often (odds ratio 0.67, 0.35 to 1.28; 239 patients); without the daily sepsis series the odds ratio was 0.43, 0.20 to 0.92, so a lower accuracy with severity depends on that 29-patient series. Language-model readers (instances of Claude, Anthropic) blind to the results rated 26 adult cohort parts on five criteria of documented clinical alignment (time zero, stage at enrollment, recorded sampling times, status at later visits, and uniform measurement), and two clinician authors (X.L. and P.D.) who had not seen the results checked the ratings against the records; no part met all five, and accuracy did not change with the number met (slope 0.004 per criterion, $p = 0.94$).

Level, balance, and death (time-stamped before computing (data seen); audit protocol, Amendment 25). Specified before the list of cohorts was known and before any value was computed; every cohort had been seen. Cohorts of adults with sepsis or septic shock with blood RNA near admission and death within a stated window were listed from the data sets already held, by criteria fixed beforehand. Nine entered: two cohorts of the MARS study (GSE65682; 263 and 215 patients) (Scicluna et al., 2017), three of GAinS (E-MTAB-4421, E-MTAB-4451, and E-MTAB-5273; 265, 106, and 80 patients, each patient once) (Davenport et al., 2016; Burnham et al., 2017), the VANISH trial (E-MTAB-7581; 176) (Antcliffe et al., 2019), the hydrocortisone trial above (47) (König et al., 2021), a French septic shock series (51) (Venet et al., 2017), and patients with suspected sepsis at first presentation (GSE185263; 345) (Baghela et al., 2022). Cohorts whose deaths had no stated time window were excluded, as was one with too few class II genes. Level and balance at the first sample were standardized within each cohort and entered together in a logistic model of death, and log odds ratios were pooled by random effects as above. Per standard deviation, the odds ratio was 0.68 (0.59 to 0.79; $I^2 = 0\%$; Holm-adjusted $p = 0.0007$) for level and 0.92 (0.79 to 1.07; Holm-adjusted $p = 0.23$) for balance, and their ratio was 0.75 (0.60 to 0.93); with age and sex, in six cohorts (1,370 patients, 322 deaths), 0.66 (0.55 to 0.79) and 0.89 (0.74 to 1.07). The odds ratio for level was below one in eight of the nine cohorts (hydrocortisone trial 1.31, 0.66 to 2.61). Severity could be added in two cohorts only: with APACHE II at enrollment in VANISH (175 patients) the odds ratio for level was 0.79 (0.55 to 1.14), against 0.77 without it, and with SOFA assessed about 24 hours after sampling in GSE185263 (342 patients) it was 0.93 (0.64 to 1.35), against 0.59 without it (pooled, 0.86, 0.16 to 4.70). In the emergency cohort most of the association went with the later organ-failure score, which may lie on its path or share its cause; with severity recorded at enrollment, in one trial, the association of level with death was unchanged (0.79 against 0.77); the only other score was taken a day after sampling and may lie on the path from a low level to death. Each class II gene alone gave odds ratios from 0.67 (CD74) to 0.87 (HLA-DQB1); at a given level, CD74 relative to HLA-DRA gave 0.93 (0.80 to 1.07) and HLA-DM relative to HLA-DRB1 1.06 (0.86 to 1.31). The interval for balance excludes neither no association nor a moderate one, and the low reliability of balance between patients limits what its absence of association can mean; the association of level with death agrees with earlier reports on surface HLA-DR and HLA-DRA RNA. Added afterward and specified before the further genes were read (audit protocol, Amendment 25, part C): in the six cohorts with at least 25 deaths, adding scores of neutrophil, monocyte, and T-cell transcripts left the odds ratio for level at 0.68 (0.51 to 0.92), against 0.67 (0.56 to 0.80) without them, and adding the six lineage scores left it at 0.74 (0.56 to 0.98). Adding the inflammatory metaprogram MP02 in the nine cohorts left it at 0.68 (0.56 to 0.81), and MP02 was not associated with death at a given level (0.91, 0.69 to 1.19), although the two correlated at the first sample (−0.56, −0.67 to −0.44). Marker scores approximate cell shares only. A second program reproduced the estimates.

CIITA and defined stimuli. The comparisons were written down before any of their values was examined (protocol deposited with the code). Across patients, CIITA RNA in classical monocytes at the first sepsis sample (26 and 32 patients in two single-cell cohorts) was related to level, balance, structural RNA, and loading RNA by partial rank correlation, with ranks of both variables residualized on the ranks of CTCF RNA, RNA depth, and antibody-tag depth; intervals are from 1,999 patient bootstraps. In monocytes from healthy donors, each stimulated sample was paired with the untreated sample from the same donor (363 pairs for interferon-γ at 24 hours, 258 for lipopolysaccharide at 2 hours, and 318 at 24 hours) using the authors' processed values; paired changes were summarized by the mean with a 95% donor-bootstrap interval and tested by the Wilcoxon signed-rank test. The four primary tests (CIITA against balance in each patient cohort; level and balance under interferon-γ) were adjusted by the Holm method: the two stimulation tests had adjusted $p < 0.001$ and the two patient tests had adjusted $p = 1$. Predictions that failed are reported as such in the Results.

Reference to controls, test at matched level, and robustness (Supplementary Fig. 16A, B). These analyses were also specified before their values were computed (protocol deposited with the code); two additions made afterward are labeled post hoc. Level and balance of patients were compared with controls of the same series by the difference of means with a Welch 95% interval; the eight primary comparisons (level and balance at the first and last time point in ANEMONES and in blunt injury) were adjusted by the Holm method. To ask whether balance is a function of level, each three-sample series was fitted by least squares with balance as the outcome and patient, a natural cubic spline of level with three degrees of freedom, and sample order as terms; the F statistic for sample order was referred to 4,999 Freedman–Lane permutations of residuals within patient, and summed over the two fitting cohorts and over the five held-out series. The later-minus-earlier contrast at matched level is the third-sample coefficient minus twice the second-sample coefficient, with a 1,999-patient bootstrap interval. Robustness was examined by recomputing balance without each gene in turn, with HLA-DRA alone as the structural term, and with the three α-chain genes alone. The majority vote counts, for each participant, in which interval each of the 12 pairs of a DM transcript and a structural chain favored DM more; ties count as incorrect. Changes from the entry sample were expressed as Hedges g by cohort and time bin and pooled as for Supplementary Fig. 5B. After the primary result was known, the test at matched level was refitted once to every sepsis patient with at least two samples in the two fitting cohorts (60 and 106 patients), with each visit as a level of sample order; it is reported as post hoc ($p = 0.0002$). Cell mixture was examined first in IMMERSE: lineage scores were the mean log2(TPM + 1) of marker genes fixed in advance (neutrophil FCGR3B, CSF3R, CXCR2, FPR1; monocyte CD14, LYZ, CSF1R, VCAN; T cell CD3E, CD3D, CD2; B cell CD79A, CD79B, MS4A1; dendritic cell CD1C, FCER1A, CLEC10A; NK cell NKG7, KLRD1, GNLY), and the within-patient model of balance or level on sample order was fitted with and without the six scores in the 26 three-sample patients; measured lymphocyte and innate cell counts, complete for 13 of them, gave a later-minus-earlier difference of −0.147 (−0.353 to 0.108) against −0.240 without adjustment in the same patients. As a post hoc diagnostic the model was refitted with each score alone and with the lymphoid (T, B, NK) and myeloid (neutrophil, monocyte, dendritic cell) scores as groups: the difference was −0.116 with the lymphoid scores, −0.166 with the myeloid scores, and −0.131 with the NK score alone. The same model was then fitted in the three-sample patients of ANEMONES and blunt injury, with marker probes taken from the series matrices and averaged by gene (the ANEMONES arrays carry no probe for FCGR3B or LYZ); differences from controls were also refitted with the six scores as covariates (ANEMONES day 5, +0.31 without and +0.14, −0.23 to 0.50, with the scores; injury within 12 hours, −0.45 and −0.42, −0.80 to −0.03). To bound what mixture alone can do, counts summed by sample and annotated cell type in single-cell data from whole blood (Kwok et al., 2023) were grouped into neutrophils, classical and non-classical monocytes, conventional and plasmacytoid dendritic cells, B cells, plasmablasts, T cells, NK cells, and other cells. Whole-blood expression of each gene was modeled as the sum over groups of RNA fraction times counts per unit RNA; RNA fractions were multiplied by 2 to the power of the mean within-patient change of the corresponding IMMERSE lineage score and renormalized, expression within each group was held fixed, and balance was recomputed from log2(counts per million + 1) with each of the 26 sepsis samples as reference. The rule fixed in advance read mixture as unable to account for the late fall if the predicted later-minus-earlier difference was under 25% of that observed in at least 90% of reference samples; this held in 25 of 26. With all score changes doubled, the median prediction stayed at 0.00 but the range widened (−0.15 to 0.28) and 18 of 26 samples met the bound, a reading of partial; with six healthy volunteers as reference the prediction was −0.01. The calculation assumes that a change in a marker score equals a change in that lineage's share of RNA. Paired changes within classical monocytes came from nine patients sampled in acute sepsis and in convalescence (Kwok et al., 2023); from summed counts, computed post hoc, balance changed by −0.69 (−0.89 to −0.47), and six of the nine pairs crossed sequencing batches. Surface CD74 was examined in ten healthy donors with a CD74 antibody tag, as the Spearman correlation of CD74 minus the mean of the six structural transcripts with CD74 tag minus HLA-DR tag in annotated monocytes (Supplementary Fig. 16D); HLA-DM transcripts were not available in that table. For the common time axis, the second IMMERSE sample was assigned to day 3 according to the study protocol (Fish et al., 2022).

Glucocorticoid and interferon scores, and sorted monocytes. These analyses were specified before their values were computed (Amendment 7 of the deposited protocol). The glucocorticoid score was the mean of TSC22D3, FKBP5, PER1, ZBTB16, KLF9, and DUSP1, and the interferon score the mean of GBP1, GBP2, GBP4, GBP5, STAT1, and IRF1, on the scale of the class II genes in each cohort; on arrays, probes annotated to a single gene and complete in every array were averaged per gene (PER1 was absent from the injury arrays). The glucocorticoid score was validated in the hydrocortisone trial (24-hour change against placebo, Welch interval) and the interferon score in healthy-donor monocytes (higher after interferon-γ in all 363 donors). In the three-sample patients of IMMERSE, ANEMONES, and blunt injury, balance was regressed on visit indicators and the two scores after centering within patient, with patient-bootstrap intervals (1,999 resamples) and Holm adjustment across six coefficients; predictions were a positive coefficient for the glucocorticoid score and a negative one for the interferon score. None of the six held (glucocorticoid 0.04, −0.14, and −0.05; interferon 0.09, −0.11, and 0.11, the last with a Holm-adjusted p of 0.039 in the direction opposite to that predicted). With both scores as covariates the later-minus-earlier difference changed from −0.215 to −0.267, from −0.411 to −0.314, and from −0.583 to −0.537, which met the prespecified criterion for not accounting for the course. The interferon score had positive coefficients for structural RNA (0.22, 0.54, and 0.30) and loading RNA (0.31, 0.43, and 0.41). Its rise from the first to the third sample was clear only in IMMERSE (+0.90, 0.42 to 1.39). In the trial, the change in structural RNA was unrelated to the change in the glucocorticoid score after adjustment for arm and loading RNA (−0.03, −0.22 to 0.16). In GSE46955, monocytes were cultured for 3 hours without stimulation; eight of the nine genes were on the platform (not HLA-DQA1) and patient identifiers were not deposited, so sepsis and recovery (eight samples each) were compared without pairing; pairing by sample index gave +0.26 (−0.01 to 0.53). A random-effects summary of the change in balance within monocytes across pneumonia, Oxford, and a third sepsis cohort (day 1 to day 5) was −0.38 (−1.29 to 0.53) on the standardized scale.

Gene-wise common-state model. Specified before computing (Amendment 8) and expected to agree with the test at matched level, of which it is the multivariate counterpart. In each three-sample series, the within-patient change of each of the nine genes from the first sample was predicted from the change in a natural cubic spline of level (3 degrees of freedom, patient-centred fit), without and with a gene-specific constant for the second and third samples. Each patient was left out in turn, and the mean squared error of the predicted changes was compared between the two models as a percentage of the error without phase, with a percentile bootstrap of the paired patient-level differences (9,999 resamples). The change in held-out error was +3.6% (−0.2 to 8.1) in IMMERSE, +1.1% (−9.2 to 14.1) in ANEMONES, −9.8% (−17.5 to −1.3) in septic shock, +6.3% (−4.0 to 20.0) in cardiogenic shock, +12.1% (−1.4 to 29.7) in the Korean series, +33.5% (−0.7 to

110) in classical monocytes, and −32.5% (−42.7 to −21.0) after injury; the five held-out series together gave −17.2% (−25.4 to −8.5), and +5.6% (−3.5 to 18.3) without injury (post hoc).

State defined without the class II genes. Specified before computing (Amendment 10) as a stricter test in cohorts already used to form the hypothesis, not as replication: the three-sample patients of IMMERSE (26), ANEMONES (25), septic shock (21), blunt injury (76), and the three cohorts sampled only within the first days (19, 21, and 21). From the genome-wide matrix of each cohort on a log2 scale, genes whose symbol begins with HLA- and CD74 and CIITA were removed; the 2,000 remaining genes with the largest within-patient variance were standardized, and the state was the scores on the first three principal components of the within-patient centred matrix. Selection, scaling, and loadings were recomputed in each training fold. The change of each of the nine genes from the first sample was predicted from the change in the three scores, without and with a gene-specific constant for the second and third samples, and evaluated as for the gene-wise model. The change in held-out error on adding phase was +3.7% (−2.7 to 9.7) in IMMERSE, +7.2% (0.7 to 12.0) in ANEMONES, +2.0% (−1.5 to 5.6) in septic shock, −10.3% (−23.7 to 6.1) after injury, and +7.0% (0.6 to 13.4), −2.1% (−12.0 to 12.1), and +7.5% (3.2 to 15.3) in the three early cohorts; no interval lay below zero, and the same held for balance as the single outcome (−11.6% to +7.0%), for patients within the common range of the first score, and with five components or 1,000 or 5,000 genes. With one component, phase lowered the error in septic shock (−6.6%; −12.5 to −0.6) and after injury (−28.1%; −44.5 to −3.9). Adding the change in state at the second sample to that at the third did not lower the error of the change from the first to the third sample in any cohort. The state-only model left 23% to 68% of the error of predicting no change for the nine genes and, in the two fitting cohorts, 92% and 101% for balance (not registered; descriptive). A null result here does not establish a single path.

Selection, isotypes, rate, and equivalence. Specified before computing (Amendment 12). Selection: among sepsis patients with a first sample in IMMERSE (69) and ANEMONES (124), those in the three-sample set (26 and 25) were compared with the others. In IMMERSE they had a lower first-sample level (−0.56; −1.01 to −0.11) and the same balance (0.00; −0.15 to 0.15); in ANEMONES they more often had a pulmonary source (76% against 55%) and died less often (8% against 28%), with similar first-sample level and balance. The change in balance to day 5 did not differ between them and patients without a later sample (−0.17, −0.38 to 0.05, and +0.11, −0.14 to 0.36). The later-minus-earlier change was reweighted by stabilized inverse probabilities of being in the three-sample set (logistic model on first-sample level and balance, sex, and age or source of infection; weights truncated at 10; bootstrap of all patients with the model refitted): −0.215 unweighted and −0.230 (−0.387 to −0.090) weighted in IMMERSE; −0.411 and −0.199 (−0.495 to 0.106) in ANEMONES. In every patient with the pair of samples, balance rose from the first sample by 0.117 (0.047 to 0.190; 46 patients) at the next protocol day and 0.103 (0.007 to 0.198; 36) at day 5 in IMMERSE, and by 0.097 (0.022 to 0.177; 93) at day 2 and 0.214 (0.111 to 0.326; 68) at day 5 in ANEMONES. Isotypes: DR, DP, and DQ were the means of their two chains; the change from the first to the third sample in DQ − DR and DP − DR was examined in the ten three-sample series, none of which had formed the hypothesis, and multiplied by the sign of the mean change in DR in the seven series in which that change excluded zero. The pooled standardized change was −0.20 (−0.46 to 0.06) for DQ − DR and −0.10 (−0.49 to 0.28) for DP − DR; with α chains alone, −0.34 (−0.61 to −0.07) for HLA-DQA1 − HLA-DRA. Rate: each series was classified from the bootstrap intervals of its early and late changes in balance as a reversal (early above zero, late below), slowing (early above zero, late including zero, difference below zero), or undetermined; ANEMONES, cardiogenic shock, and blunt injury were classified as slowing and no series as a reversal. The late change excluded zero in IMMERSE only (−0.158; −0.222 to −0.092). After injury, with sampling hours recorded per patient, balance changed by +0.143 per day (0.122 to 0.164) and then by −0.016 (−0.037 to 0.005). Equivalence: with z the difference from controls in control SD, the difference between the absolute z of level and of balance was 2.55 (1.57 to 3.74) at ICU discharge in ANEMONES, 1.33 (0.72 to 1.97) at 96 hours, and 1.34 (0.72 to 1.83) at 168 hours after injury (9,999 bootstrap resamples of patients and controls). Equivalence of balance was declared when the 90% interval of z lay within ±0.5, a margin fixed in advance: −0.29 to 0.77, −0.11 to 0.53, and −0.25 to 0.39. For the proteome contrast, at least six of nine ratios fell under any one-to-one assignment of specimens.

Transcripts that move with balance, and the grouping of CD74 with HLA-DM. Specified before computing (Amendment 13). In the genome-wide matrices of the seven cohorts, each patient's early and late changes were centred within interval, so that associations are among patients at the same phase. In IMMERSE and ANEMONES, the partial correlation of the change in each of 19,907 genes, the nine class II genes that define level and balance excluded, with the change in balance given the change in level was converted to Fisher's z, weighted by the number of patients minus four, and combined by Stouffer's method. No gene reached a Benjamini–Hochberg q below 0.05 (smallest 0.19); as fixed beforehand for that case, the 100 genes of largest combined z with the same sign in both cohorts, other HLA class II genes (symbols beginning HLA-D) set aside, formed a score (95 positive, including CIITA, GRN, CTSZ, and AGAP3; five negative: S1PR1, HOPX, FGFBP2, PTS, and HDDC2), described as nominal. In the five other cohorts the partial correlation of the change in score with the change in balance given the change in level was 0.64 (0.41 to 0.80) in septic shock, 0.25 (0.07 to 0.45) after injury, and 0.29 (−0.11 to 0.57), 0.17 (−0.19 to 0.48), and 0.70 (0.38 to 0.87) in the three early cohorts; pooled 0.42 (0.06 to 0.68), and 0.37 (0.10 to 0.58) with the changes in the six lineage scores as covariates. No Hallmark gene set was enriched (smallest q 0.62). Within classical monocytes (Kwok et al., 2023) the correlation was 0.30 (−0.25 to 0.60) across 45 samples and 0.66 (−0.49 to 0.97) in eight pairs, so the score is not established within monocytes. Post hoc, the change in CIITA RNA followed the change in level given balance in all seven cohorts (pooled 0.63, 0.28 to 0.84) and the change in balance given level in IMMERSE (0.34), ANEMONES (0.70), septic shock (0.52), and one early cohort (0.40), and not after injury (−0.20) or in the other two early cohorts (0.15 in sepsis and −0.07 after critical injury). For the grouping of CD74 with HLA-DM, the later-minus-earlier differences of DM and of CD74 relative to structural chains were −0.19 (−0.33 to −0.05) and −0.26 (−0.49 to −0.02) in IMMERSE, −0.43 (−0.76 to −0.10) and −0.38 (−0.96 to 0.06) in ANEMONES, −0.63 (−0.77 to −0.50) and −0.49 (−0.60 to −0.38) after injury, and −0.57 (−0.87 to −0.29) and +0.26 (−0.26 to 0.83) in septic shock, where CD74 rose relative to DM (+0.82, 0.30 to 1.41); the two had the same sign in seven of the ten three-sample series. The order model uses the DM feature only.

Split of paired changes among cell proportions and expression within cells. Specified before computing (Amendment 11). In whole-blood single-cell data sampled in acute sepsis and convalescence (nine patients) (Kwok et al., 2023) and on days 1, 3, and 5 of sepsis (nine patients with all three days; cells passing the depositors' quality flag) (Chen et al., 2022; Chen et al., 2026), raw counts were summed by sample and cell group (neutrophils; classical and other monocytes; dendritic, B, T, NK, and other cells). The whole-sample value of a gene was log2 of counts per million plus one, computed from the share of counts carried by each group and the counts of the gene per count within the group. The paired change in balance and in level was divided exactly among lineage shares, the division of the monocyte share among monocyte subsets, and expression within cell types by averaging over the six orders in which the three factors can be switched from the first sample to the second (Shapley values), with 9,999 patient-bootstrap resamples; expression within cell types was further divided into monocytes and other cells. The reading rule fixed in advance called a change compositional when the two composition factors together exceeded the within-cell-type factor in absolute mean and their summed interval excluded zero, and within cell types when that factor was the largest of the three and its interval excluded zero. From acute sepsis to convalescence the contributions to the change in balance (−0.49; −0.72 to −0.24) were −0.28 (−0.37 to −0.21) from lineage shares, −0.01 (−0.06 to 0.05) from monocyte subsets, and −0.20 (−0.37 to −0.02) from expression within cell types, of which −0.22 (−0.31 to −0.11) lay within monocytes: compositional by the rule. From day 1 to day 3 the contributions to +0.14 (−0.11 to 0.35) were −0.07 (−0.12 to −0.01), −0.01 (−0.05 to 0.02), and +0.22 (0.03 to 0.41): within cell types. From day 3 to day 5 the two composition factors gave −0.11 (−0.25 to −0.02) of a total of −0.04 (−0.25 to 0.24), and the later-minus-earlier difference was undetermined. The rise in level lay mainly within cell types in both cohorts (+1.25 of +2.12 and +0.84 of +1.26). Shares of counts are not shares of cells.

Split of paired changes after injury. Specified before computing (Amendment 14). Mononuclear cells from adults sampled within 4 hours and at 24 and 72 hours after blunt injury, and from healthy controls, were taken from GSE162806 (10 patients; eight with all three samples) (Chen et al., 2021). Cells of each patient file were clustered (2,000 variable genes excluding HLA-D genes, CD74, and CIITA; 30 principal components; Louvain resolution 0.8, with 0.4 and 1.2 as sensitivity analyses), and clusters were assigned to lineages by marker-set scores that contained no class II gene. The split and the reading rule were those of Amendment 11. From within 4 hours to 72 hours the contributions to the change in balance (+0.24; 0.09 to 0.39) were +0.03 (−0.08 to 0.16) from lineage shares, −0.01 from monocyte subsets, and +0.22 (0.09 to 0.35) from expression within cell types (same sign as the total in seven of eight patients), divided equally between monocytes (+0.11, 0.04 to 0.20) and other cells (+0.11, 0.04 to 0.17): within cell types by the rule. Resolutions 0.4 and 1.2 gave +0.25 (0.11 to 0.38) and +0.27 (0.10 to 0.42). From 24 to 72 hours the within-cell-type contribution was +0.16 (0.08 to 0.24) of +0.18; from within 4 hours to 24 hours the total was +0.06 (−0.06 to 0.19), and the later-minus-earlier difference was undetermined (+0.13, −0.14 to 0.35). The level fell (−0.67; −1.20 to −0.12), through lineage shares (−0.40; −0.87 to 0.04) and within cell types (−0.34; −0.48 to −0.18). The registered rule for monocyte subsets standardized marker scores across all monocytes of a patient file and followed the response to injury (controls and later samples were called almost entirely non-classical). A second rule, recorded as a departure after the registered run, called a monocyte cluster non-classical when its mean log-normalized FCGR3A exceeded its mean CD14; it gave +0.23 (0.09 to 0.38) within cell types. Within classical monocytes alone, in pairs with at least 20 such cells in both samples, the balance rose by +0.67 (0.27 to 1.18) in six of six patients under the registered rule and by +0.60 (0.31 to 1.00) in eight of eight under the second rule, while the level fell (−0.51; −0.73 to −0.29). No second single-cell series of acute and convalescent whole blood was available: each library of GSE157789 mixes whole blood with enriched lymphocytes, and it was not used.

Three further three-sample cohorts. Specified before any class II value from them was read (Amendment 9). GSE40012 (whole blood; patients with samples on days 1, 3, and 5 of intensive care: 17 with bacterial, influenza A, or mixed pneumonia and two with a non-infective systemic inflammatory response; 18 healthy controls on days 1 and 5; deposited values log2-transformed), E-MTAB-5882 (whole blood at 0, 24, and 72 hours after critical injury; the depositors' gene-level normalized matrix and clinical table; 21 critically injured patients with three samples), and E-MTAB-5273 (leukocytes in sepsis; 21 patients with sample names ending .1, .3, and .5, which we took as days 1, 3, and 5; the deposited sample table does not record the day; probes mapped with array design A-MEXP-2210). All nine genes were present. Two predictions were fixed: a negative later-minus-earlier change in balance, with a patient-bootstrap 95% interval below zero, and a majority vote correct in more than half of patients, with an exact binomial interval above 0.5. Neither held in any cohort. The vote was correct, tied, and wrong in 11, 0, and 8 patients of GSE40012 (proportion 0.58, 0.34 to 0.80), 6, 1, and 14 of E-MTAB-5882 (0.29, 0.11 to 0.52), and 9, 4, and 8 of E-MTAB-5273 (0.43, 0.22 to 0.66); across the three, 26 of 61 (0.43, 0.30 to 0.56). Change in balance from the first sample was +0.242 (0.119 to 0.363) and +0.331 (0.166 to 0.494) in GSE40012, +0.095 (−0.109 to 0.290) and +0.129 (−0.080 to 0.334) in E-MTAB-5273, and −0.082 (−0.234 to 0.071) and +0.169 (0.041 to 0.296) in E-MTAB-5882; level changed by +0.307, +0.386, and −0.193 at the third sample. In the healthy controls of GSE40012, balance changed by +0.031 (−0.046 to 0.108) from day 1 to day 5. Sensitivity analyses fixed in advance gave the same reading: infection only in GSE40012, −0.197 (−0.414 to 0.027), vote 11 of 17; changes per day in E-MTAB-5882, +0.207 (0.008 to 0.399), vote 7 of 21; all 30 participants with three samples in E-

MTAB-5882, +0.290 (0.089 to 0.487), vote 8 of 30. The statement that the rule applies across a peak and not within the rise was formed after these results.

Two cohorts new to the study (post hoc; Amendment 17). The plan was written before any expression file of either series was downloaded but was never time-stamped. The two were chosen on design alone from a search of GEO, ArrayExpress, and PRIDE for series with at least three samples per patient that appeared nowhere in the files of the study. GSE118657: whole blood on Affymetrix PrimeView arrays from adults on mechanical ventilation in a randomized trial of lactoferrin against placebo (Muscedere et al., 2018); 28 patients had arrays on study days 1, 3, and 7. GSE111368: whole blood on Illumina HT-12 v4 arrays from adults hospitalized with influenza (Dunning et al., 2018); 32 patients were sampled at recruitment (T1; median day 8.5 of illness), about 48 hours later (T2; day 10.5), and at least 4 weeks later (T3; day 51), and there were 130 healthy controls. Deposited values were used, and probes annotated to one of the nine genes were averaged per gene (47 probe sets in GSE118657; 11 probes in GSE111368, where HLA-DQA1 was absent from the deposited matrix, so that structural RNA was the mean of five chains and the vote ran over 10 pairs). The rules for level alone, balance alone, and both were those fitted in IMMERSE and ANEMONES above, and the script reproduced the 50, 82, and 82 of 97 before scoring the new cohorts. The one primary test was the number of patients of the two cohorts whose intervals the direction of the balance ordered correctly, against one half (exact binomial): 47 of 60 (0.78, 0.66 to 0.88; $p < 0.0001$), 22 of 28 in the trial and 25 of 32 with influenza. Level ordered 29 (17 and 12) and the two together 45 (22 and 23). The gain of balance over level was 0.30 (0.15 to 0.45), and that of both over level 0.27 (0.12 to 0.40): 0.18 (0.00 to 0.39) in the trial and 0.34 (0.13 to 0.53) with influenza. The later-minus-earlier change in balance was −0.215 (−0.317 to −0.118) and −0.207 (−0.375 to −0.042). The vote was correct, tied, and wrong in 19, 2, and 7 patients of the trial (0.68, 0.48 to 0.84) and in 24, 3, and 5 with influenza (0.75, 0.57 to 0.89). By the reading fixed in advance, both cohorts supported a rise and fall; the criterion for the vote, and that for the gain of both over level, were met with influenza and not in the trial. Secondary predictions. In the trial the balance rose from day 1 to day 3 (+0.130, 0.072 to 0.186; 37 of 47 patients) and to day 7 (+0.087, 0.028 to 0.148; 21 of 30), as predicted. With influenza, from T1 to T3 in 50 patients, level rose as predicted (+0.763, 0.576 to 0.963) and the predicted fall in balance was not confirmed (−0.062, −0.152 to 0.033); balance changed by +0.036 (−0.045 to 0.110) from T1 to T2 and by −0.139 (−0.252 to −0.025) from T2 to T3, so the rule held there through the later fall. At T2 balance was nearer than level to the values of healthy controls, as predicted (difference in absolute z 2.70, 1.87 to 3.44; z of level −2.74 and of balance 0.04). Sensitivity analyses fixed in advance. With days 1, 7, and 14 of the trial (15 patients) the balance ordered 8 correctly (later-minus-earlier change −0.001, −0.114 to 0.114), and with days 3, 7, and 14 (13 patients) it ordered 2 (+0.170, 0.061 to 0.279): balance fell from day 3 to day 7 and not afterward. The balance ordered 10 of 13 patients given lactoferrin and 12 of 15 given placebo; with influenza, 15 of 17 at severity grade 1 or 2 and 10 of 15 at grade 3, and 21 of 32 with changes expressed per day of illness (−0.031 per day, −0.072 to 0.011). The three arrays of every trial patient shared a hybridization batch. The record does not describe the 21 control arrays of the trial, which were not used for inference. A second program, written independently and reading the deposited matrices directly, reproduced the counts and means.

Cohorts selected by fixed criteria. To remove our choice of cohorts, the selection was repeated by rule, and the test was written before any expression file was downloaded (Amendment 18; post hoc, because the plan was never time-stamped). A scripted screen of the GEO search (2,207 series) and of 13 ArrayExpress queries (2,218 studies) required, from sample annotation alone, at least 24 samples, no exclusion term in the title, an acute illness and a patient group named, a sign of repeated sampling, and absence from the files of the study; 98 GEO series and 43 ArrayExpress studies were then read by hand against fixed criteria: emergency admission for acute illness or injury; bulk RNA of blood cells; eight or more patients with three or more samples at recorded times, linked by a public patient identifier; and processed values downloadable without application. The screening logs, with the reason for every exclusion, are deposited with the code. For each patient the first sample was the earliest, taken no later than 24 hours after the first scheduled time point; the second was the one nearest to 72 hours later among those 48 to 120 hours later; the third was the one nearest to 168 hours later among those at least 144 hours later. The list of samples was fixed before download. Seven cohorts of adults qualified: mononuclear cells of 13 patients with acute respiratory distress, nine of them with COVID-19 (GSE273149; days 1, 3, and 7 of intensive care) (Eltobgy et al., 2024); whole blood of 18 ventilated patients with COVID-19 in a trial of stromal cells (GSE231660; days 0, 4, and 7) (Gorman et al., 2023); leukocytes of seven patients with COVID-19 in intensive care (GSE221066; hospital days 1, 3, and 7) (Lam et al., 2023); whole blood of 15 patients hospitalized with COVID-19 (GSE213313; inclusion and a mean of 2.3 and 7.9 days later) (Prebensen et al., 2023); whole blood of 23 patients with intracerebral hemorrhage (GSE296792; under 24 hours, 72 hours, and 7 days) (Walsh et al., 2025); whole blood of 35 adults with burn injury (GSE269523; admission, 60 to 84 hours, and 144 to 168 hours) (Misganaw et al., 2025); and whole blood of five patients with candidemia (GSE176260; enrollment, 2 to 3 days, and 6 to 11 days) (Steinbrink et al., 2021). Two further cohorts met the criteria and stood outside the primary test: 14 neonates and infants with late-onset sepsis (E-MTAB-15687) (Parkinson et al., 2025) and 48 adults after cardiac arrest sampled only at admission, 24 hours, and 72 hours (E-MTAB-7699) (Tissier et al., 2019). Depositors' processed files were used: counts as log2(counts per million + 1), normalized counts and transcripts per million as log2(x + 1), and array values as deposited; all nine genes were present in every cohort. The one primary test was the number of patients of the seven cohorts whose intervals the direction of the balance ordered correctly, against one half (exact binomial): 59 of 116 (0.51, 0.41 to 0.60; $p = 0.93$). By cohort, in the order above: 6 of 13, 8 of 18, 4 of 7, 9 of 15, 13 of 23, 18 of 35, and 1 of 5. Level ordered 55 and the two together 58; the gain of balance over level was 0.03 (−0.09 to 0.16), and the vote was correct in 54, with 15 ties. The later-minus-earlier change in balance was

−0.111 (−0.423 to 0.175), +0.013 (−0.169 to 0.206), −0.248 (−0.560 to 0.069), −0.145 (−0.358 to 0.056), −0.410 (−1.087 to 0.274), −0.119 (−0.363 to 0.142), and +0.167 (0.025 to 0.287). The criterion fixed in advance, an interval above one half, was not met. With the two cohorts of the preceding paragraph, which the same rules also select, the count was 106 of 176 (0.60, 0.53 to 0.68), with level at 84; the proportions differed among the nine cohorts (Fisher's exact test, $p = 0.037$) and not among the seven ($p = 0.81$). Secondary descriptions. From the second to the third sample the mean balance fell in each of the seven cohorts (−0.045 to −0.228; no interval excluded zero; 66 of 116 patients), and from the first to the second it showed no consistent rise (−0.214 to +0.182; 57 of 116). In the neonates the balance ordered 7 of 14. After cardiac arrest the balance rose over the first 24 hours (+0.166, 0.091 to 0.243) and not from 24 to 72 hours (+0.002, −0.077 to 0.079), and the later-minus-earlier change was −0.164 (−0.294 to −0.035; 31 of 48). Sensitivity analyses fixed in advance gave 54 of 104 in cohorts with at least eight patients, 49 of 96 in whole blood, 10 of 20 in mononuclear cells or leukocytes, 28 of 58 with infection, and 31 of 58 after sterile injury; 15 of 26 burn patients sampled at exactly 0, 72, and 168 hours (−0.292, −0.560 to −0.018); and 8 of 12 patients with critical COVID-19 in GSE213313 (−0.214, −0.429 to −0.009). A second program, written independently, reproduced every count.

Pooled change in balance in the cohorts selected by fixed criteria. After the order test had failed, two analyses were specified before computation (Amendment 19); neither is a validation of the rule. First, the change in balance between the second and third samples was expressed for each cohort as a standardized paired change and pooled as for Supplementary Fig. 5B. In the seven cohorts the pooled change was −0.275 (95% interval −0.495 to −0.055; $I^2 = 0\%$; 116 patients); every cohort mean was negative ($g$ from −0.56 to −0.20; 66 of 116 patients), and the interval excluded zero whichever cohort was left out (estimates −0.288 to −0.256). With the two cohorts of the preceding paragraph the pooled change was −0.314 (−0.485 to −0.143; nine cohorts, 176 patients), and with the four cohorts of the original synthesis, whose intervals differ, −0.397 (−0.528 to −0.265; 13 cohorts, 280 patients). Between the first and second samples the pooled change was +0.017 (−0.210 to 0.244) in the seven cohorts and +0.141 (−0.166 to 0.448) in the nine; the pooled later-minus-earlier difference was −0.141 (−0.389 to 0.106) and −0.252 (−0.516 to 0.012). Level did not fall between the second and third samples (+0.102, −0.136 to 0.339, in the seven cohorts). The later change in balance was not negative on average in every series of this study: it was near zero in septic shock ($g = -0.05$; 21 patients) and from 24 to 72 hours after cardiac arrest (+0.002). Second, we asked whether glucocorticoid action or neutrophil content accounted for the failure of the rule. A score of six glucocorticoid-induced transcripts (TSC22D3, FKBP5, PER1, ZBTB16, KLF9, and DUSP1; at least four present) and a score of four neutrophil transcripts (FCGR3B, CSF3R, CXCR2, and FPR1; at least three present) were computed from the same files; the burn cohort lacked the neutrophil genes, a case decided before values were read (its neutrophil term was set to zero). The later-minus-earlier difference in balance was adjusted for the corresponding differences in both scores, each scaled by its root mean square within the cohort, with one intercept per cohort and one slope per score fitted in the seven cohorts. After adjustment the rule ordered 60 of 116 patients correctly (0.52, 0.42 to 0.61), against 59 before it; 58 with either score alone, 60 with slopes fitted in IMMERSE and ANEMONES, and 40 of 81 without the burn cohort. Within cohorts, the difference in balance did not track the difference in the glucocorticoid score (pooled $r = 0.02$, −0.20 to 0.25; 11 cohorts) or in the neutrophil score (−0.01, −0.16 to 0.15; 10 cohorts), and neither score separated the four cohorts in which the rule had held from the seven in which it failed (exact rank-sum $p = 0.79$ and 0.26). The glucocorticoid score fell between the first and second samples in all 15 cohorts examined. By the reading fixed in advance, the two scores do not account for the failure. A second program, written independently, reproduced every estimate.

A further randomized trial of a glucocorticoid. To test whether the effect of hydrocortisone on the balance recurs, the search, the eligibility criteria, and the analysis were fixed before the search was run (Amendment 20). A scripted search of GEO (793 series) and ArrayExpress (2,921 records) for the names of systemic glucocorticoids kept records with at least 32 samples, a title free of terms for animals, cell lines, and cultures, and a glucocorticoid named; 121 GEO series and 35 ArrayExpress studies were then read by hand against fixed criteria: random allocation to a systemic glucocorticoid or to placebo or no glucocorticoid; bulk RNA of blood cells taken from the participants; in each arm at least eight participants sampled before the first dose and 12 to 72 hours after it; and processed values downloadable without application. The log, with the reason for every exclusion, is deposited with the code. Apart from the two trials above, one qualified: whole blood on Illumina HT-12 v4 arrays from 123 children and adolescents with dengue allocated, double-blind, to placebo (40), prednisolone 0.5 mg/kg (42), or prednisolone 2 mg/kg (41) by mouth for 3 days, sampled before treatment and 2 days after its start (GSE40165) (Nguyen et al., 2013). Deposited values were used and probes annotated to one gene were averaged; HLA-DQA1 was absent, so structural RNA was the mean of five chains. The primary comparison, fixed before any value was read, was the difference between the two prednisolone arms together and placebo in the change in balance (Welch interval): +0.004 (−0.076 to 0.084; $p = 0.92$; standardized difference 0.02). It was +0.018 (−0.077 to 0.114) at 2 mg/kg and −0.009 (−0.098 to 0.079) at 0.5 mg/kg; structural RNA differed by −0.046 (−0.163 to 0.071), loading RNA by −0.042 (−0.186 to 0.103), and level by −0.044 (−0.169 to 0.081). The check of exposure fixed in advance, a rise in the score of six glucocorticoid-induced transcripts relative to placebo, was not met: the score fell more with prednisolone (−0.293, −0.439 to −0.147; −0.414 at 2 mg/kg and −0.174 at 0.5 mg/kg). Examined afterward, the score was higher in the prednisolone arms before treatment (+0.178, 0.039 to 0.318) and not higher 2 days later (−0.114, −0.237 to 0.008). The record does not give the time of sampling relative to the daily dose; the trial may not have sampled blood under drug action, which these data cannot show. The standardized differences in the three trials were 0.02 (dengue), 0.42 (burn shock), and 0.78 (septic shock); pooled, 0.36 (−0.64 to 1.36; $I^2 = 57\%$) under random effects and 0.27 (−0.03 to 0.56) under a fixed effect. By the reading fixed in advance, the effect was not replicated. A second program, written independently and reading the deposited matrix directly, reproduced every estimate.

Hydrocortisone effect by serum cytokine ratio (audit protocol, Amendments 24, 30, and 31). Exploratory. The depositors of the septic shock trial labeled each patient by the serum ratio of interferon-γ to interleukin-10, which they had proposed for selecting patients for hydrocortisone and for which they reported better survival with hydrocortisone when the ratio was low (König et al., 2021). A difference in the effect of hydrocortisone on balance between the two labels was first seen in an exploratory analysis of three outcomes; the checks below were then written and time-stamped before they were computed. Of the 47 patients, 17 with a high and 7 with a low ratio received hydrocortisone, and 11 and 12 received placebo. The 24-hour change in balance was regressed on arm, low ratio, and their product, with heteroscedasticity-consistent (HC3) intervals and a Freedman–Lane permutation test (99,999 permutations); p values were adjusted by the Holm method over balance, structural RNA, and loading RNA. The product term was +0.347 (0.085 to 0.609; permutation $p = 0.012$; adjusted $p = 0.036$); it was −0.045 (−0.494 to 0.404) for structural RNA and +0.302 (−0.289 to 0.893) for loading RNA. The effect of hydrocortisone on balance was +0.418 (0.219 to 0.617) with a low ratio and +0.071 (−0.103 to 0.244) with a high ratio. The product term was +0.300 to +0.385 with each patient left out in turn, +0.381 (0.091 to 0.670) after adjustment for baseline balance, age, and sex, and +0.339 (0.080 to 0.598) with changes in T-cell and neutrophil marker scores as covariates; a glucocorticoid-induced score rose equally with both labels (product term +0.056, −0.311 to 0.424), and corticotropin response, sex, and age gave no such difference. Across 18,975 genes, none had a product term with a false-discovery rate below 0.10, so the two groups did not differ generally in their response to hydrocortisone, and 0.62% of arbitrary three-against-six contrasts of nine expressed genes, and 0.48% of those drawn from the 500 genes that moved most closely with class II, had a product term as large (Amendment 30). Three results limit the finding. With each gene left out in turn the product term was +0.266 to +0.388, and its interval included zero without CD74 (+0.333, −0.060 to 0.726). Two expectations written beforehand from the interferon-γ experiment were not met: baseline balance did not differ between labels (−0.011, −0.238 to 0.216), nor did the rise in structural RNA with placebo (+0.009, −0.264 to 0.282). No other trial records the serum ratio. A transcript measure fixed beforehand to stand in for it (IL10 minus IFNG RNA) did not track the serum label (area under the curve 0.58, 0.40 to 0.74) and was not used. In a stated departure from that plan (Amendment 31), an interferon transcript score before the first dose was tried: in the burn shock trial (27 pairs) the product term was −0.004 (−0.531 to 0.523), read by the rule fixed in advance as not repeated, but in the septic shock trial itself the same score gave −0.047 (−0.345 to 0.250), so the score does not carry the difference seen with the serum label and the burn shock trial does not test it. The result is therefore a difference in treatment effect within one trial of 47 patients, seven of them treated with a low ratio; it is not confirmed, and it does not show that balance mediates the difference in survival that the investigators reported. Comparisons with survival in these patients (13 deaths) were described in the protocol and are not interpreted.

Sepsis and critical illness without sepsis (continued protocol, Amendment 42). Written and time-stamped before computing; the cohort had been analyzed earlier with each gene standardized across donors, so the analysis is exploratory. In single-cell RNA of mononuclear cells taken on day 2 of intensive care from 19 patients with sepsis, 19 critically ill patients without sepsis, and nine healthy donors (SCARAB, GSE290679) (Stier et al., 2026), counts of the cells that the authors labeled CD14 monocytes were summed for each donor (529 to 8,930 cells), and level and balance were computed as for the other single-cell cohorts; groups were compared by Welch intervals and by 9,999 random permutations. The expectation written beforehand, a difference in level without one in balance, was not met. Sepsis minus no sepsis, level was −0.98 (−1.48 to −0.47; permutation $p = 0.0002$) and balance +0.32 (0.06 to 0.57; $p = 0.013$); structural RNA was lower by 1.13 and loading RNA by 0.82. The difference in balance was +0.37 (0.10 to 0.64) with adjustment for age, sex, and batch, +0.29 (0.05 to 0.54) in the 34 patients with at least 20 CD16 monocytes, and +0.26 (−0.05 to 0.56) when CD16 monocytes were included; leaving out any one patient kept its interval above zero. Against the healthy donors, balance was higher by 0.71 (0.32 to 1.10) with sepsis and by 0.39 (0.03 to 0.76) without. Standardized, the structural and loading differences were alike ($g = -1.25$ and $-1.21$); on the log scale on which balance is defined, the structural difference was the larger. A second program reproduced the estimates.

Registered test within monocytes (https://osf.io/wxyca; continued from the Methods of the main text). Hypothesis H: in blood monocytes of patients with COVID-19 sampled repeatedly (Lin et al., 2024; Zenodo 10.5281/zenodo.5153528), balance is lower at a patient's last stage of sampling, if that stage is days 9 to 14 or later than day 14 after symptom onset, than at the nearest earlier stage (one-sided paired t test, $\alpha = 0.025$). The registration specified that, if H were supported, we would say only that the later fall was found within blood monocytes in one independent cohort of COVID-19, and that a rank of the annotated division below the tenth of the 84 would be stated beside the result. The frozen program was run once; two runs were identical and a second computation written separately agreed. Result: 66 patients; mean change in balance −0.165; $g = -0.49$ (−0.75 to −0.24); one-sided $p = 6.6 \times 10^{-5}$; 46 fell and 20 rose; reading Supported. Level $g = 0.38$ (0.13 to 0.63); S 0.43 (0.18 to 0.69); L 0.29 (0.04 to 0.54); HLA-DM relative to structural chains −0.18 (−0.42 to 0.07); CD74 −0.12 (−0.36 to 0.13). The annotated division ranked 18th of 84. By pair of stages: days 9–14 to later than day 14, 35 patients, $g = -0.69$; days 5–8 to days 9–14, 23 patients, −0.27. By severity: Severe or Critical, 12 patients, −0.69; Mild1, 17, −0.24; Mild2, 24, −0.27; Moderate, 13, −0.97. Described without a verdict: cells annotated as CD14 monocytes in the deposited object, 62 patients, −0.42 (−0.69 to −0.16), annotated division 21st; all mononuclear cells summed without regard to type, −0.03 (−0.27 to 0.21), 33 fell and 33 rose, while the monocyte share rose from a median of 0.139 to 0.171; sorted monocytes after myocardial infarction (GSE28454; two groups) +0.01 (−0.56 to 0.57) for 90 days against 72 hours and −0.16

(−0.70 to 0.38) for 72 against 6 hours; CD14 monocytes after brain hemorrhage (GSE163256; 17 patients) −0.03 (−0.52 to 0.46); severe recovery against severe acute COVID-19 (GSE165080; different patients) −0.63 (−1.47 to 0.21). Deviations: GSE165080 was analyzed after the first run, once Azimuth 0.5.0 was installed; the 50-cell minimum was also applied to the CD14 subset; the reader of the whole-cell object was revised once to skip R byte code; the deposited matrices hold 13,509 and 13,506 genes. All scripts were time-stamped before they were run.

Dependence on the most polymorphic structural chains. A plan time-stamped before computing (7 December 2026, 03:56:01 GMT; outside the protocol, not an amendment) repeated three analyses with S from HLA-DRA, -DPA1, and -DPB1 (S3) and from HLA-DRA alone (S1). Copies of the scripts first reproduced the frozen outputs with the six-chain score (largest differences $7 \times 10^{-15}$, $6 \times 10^{-14}$, and $1.3 \times 10^{-12}$). All data had been analyzed before, so the results are descriptive. For the 15 cohorts of the fixed screen (S6, S3, S1): later change −0.288 (−0.421 to −0.155; $I^2$ 0%), −0.298 (−0.489 to −0.106; $I^2$ 48%), −0.191 (−0.336 to −0.046); cohorts with a later fall 13, 12, and 11 of 15; early rise 0.253, 0.332, 0.223; order rule (249 patients) 0.639, 0.675, 0.610. Level and death (nine cohorts, 1,548 patients; OR per SD): 0.681, 0.683, 0.692. Balance and death: 0.918 (0.789 to 1.068), 0.967 (0.834 to 1.122), 0.933; by the prespecified rule this was read as weakened, from an association that was absent with S6. Sepsis against critical illness without sepsis (19 and 19): level −0.976, −0.961, −0.911; balance 0.317, 0.286, 0.187. Second part (plan time-stamped 04:10:31 GMT): late-minus-early difference in IMMERSE −0.215, −0.304, −0.313 and in ANEMONES −0.411, −0.515, −0.431. The hydrocortisone trial was not formally read because its interval was not reproduced (difference about 0.002); the estimates were 0.184, 0.195, and 0.262.

CIITA loss in mouse tumor cells (MB49; time-stamped before computing). Public paired-end RNA-seq of sorted MB49 bladder tumor cells (GFP+ CD45−) from mice bearing wild-type or CIITA-knockout tumors, treated with PBS or BCG, three mice per group (PRJNA863681; Redelman-Sidi et al., 2022). Rules were time-stamped (06:53:33 GMT, 7 December 2026) before any read was downloaded. Reads were quantified with kallisto 0.52.0 against GENCODE vM39; expression was log2(CPM + 1). S was the mean of H2-Aa, H2-Ab1, and H2-Eb1, with H2-Ea added when its mean in intact cells exceeded the median of all genes; L was the mean of Cd74, H2-DMa, and H2-DMb1. The primary endpoint was the knockout-minus-intact change in $L - 0.9 \cdot S$ (one-sided Welch test per treatment group, combined by inverse variance); "supported" required a combined $p \leq 0.025$. Result: change in $L - 0.9 \cdot S$ +0.77 (0.55 to 1.00; $p = 0.0005$) with PBS and +0.58 (−0.18 to 1.34; $p = 0.046$) with BCG; combined +0.75 (0.51 to 1.00), $p = 0.0015$; refuting arm $p = 0.9987$; reading Supported. Ratio of the fall in L to the fall in S (delta method): 0.73 (0.69 to 0.77) and 0.75 (0.58 to 0.92); for CD74 alone 0.50 and 0.35. With a pseudocount of 0.5 the combined change was +0.82 ($p = 0.0022$). Post hoc: H2-Ea entered S by rule although H-2b mice carry a deletion of the Eα gene and do not express it (measured 0.03; Mathis et al., 1983); without it the ratio was 0.55 and 0.56. In all six knockout tumors a structural chain was below 1 CPM. Both features compress the fall in S and bias the ratio upward, against the hypothesis. The knockout is a single line compared with its parent, so clonal differences cannot be separated from CIITA loss.

Earlier registered test of CIITA loss (https://osf.io/dhc8b). Five public data sets of CIITA loss in mouse and human cells were combined by a registered protocol. The pooled knockout-minus-intact change in CD74 − S was +2.68 (−1.63 to 6.99; $k = 5$; $I^2$ 100%), read as inconclusive. CD74 fell less than structural chains in every data set and in all 14 comparisons entered (sign test over data sets, $p = 0.062$). The protocol pooled human and mouse data, whose structural scores are not comparable (mice lack DP chains and H-2b mice do not express I-E); without the oldest array data set the estimate was +1.21 (0.04 to 2.38). In the two human data sets HLA-DM also fell less than structural chains, consistent with treating CD74 and HLA-DM together as the loading arm.

Forecast of the later interval and death (time-stamped before computing (data seen)). A plan and script time-stamped before running (05:47:47 GMT, 7 December 2026) used 769 patients with three samples in 26 adult cohorts. For each patient, the change in S and L from the second to the third sample was predicted from the first two samples by a model trained on all other cohorts. In seven cohorts with a death record (193 patients, 39 deaths), a shortfall of S against its prediction identified death with AUC 0.62 (0.52 to 0.71), the prespecified reading being met; a shortfall of L gave 0.60 (0.50 to 0.69) and the two together 0.53 (0.27 to 0.66). The idea came from observations of the same death cohorts, which had therefore been seen. Within the sepsis cohorts, the first two samples predicted the later change of S and L with leave-one-cohort-out $R^2$ 0.23 and 0.26. Trained on the non-infectious cohorts and tested in sepsis (337 patients), the forecast gave $R^2$ 0.24 for the later change of S and 0.21 for L; trained in sepsis and tested in the non-infectious cohorts (350 patients), 0.05 for S; no interval was computed, and the plan set no reading for transfer.

Interval order by internal subtype (post hoc). Each patient's change over an interval was classed by whether S and L moved in the same direction and which moved more; this classification is unchanged when time is reversed. Over the earlier interval, balance carried order information that level did not: among 918 patients of 34 series, 264 were called correctly by balance but not level and 130 by level but not balance (level alone, 50%). Over the later interval the two carried similar information (248 against 265; within monocytes of the registered test, 10 against 7). The signal over the later interval sat in patients whose structural chains rose more than loading transcripts (75% in the forward direction among 249 patients of the fixed screen; 73% within monocytes), which in these patients is equivalent to level rising led by the structural chains. In the seven cohorts selected by fixed criteria, the earlier interval carried no information (49% of single-interval calls correct, against 69% in the other 133 patients). These single-interval calls are not the three-sample rule of the main analysis.

Later change against stimulus signatures (post hoc). The per-gene later change pooled over the 15 cohorts correlated with the interferon-γ signature of healthy-donor monocytes ($r = 0.31$, 0.07 to

0.51; positive in 13 of 15 cohorts) and inversely with the hydrocortisone signature (−0.32). The gradient among the six structural chains, which separates interferon-γ from a change in cell composition, was one-fifth as large in patients as after interferon-γ (DQB1/DRA 1.35 against 5.16), so the correlation rests mainly on structural chains rising more than loading transcripts and is not taken as evidence of interferon-γ action.

CD74 and HLA-DM in the later fall (post hoc). Over the later interval of the 15 cohorts of the fixed screen, CD74 − S changed by −0.25 (−0.41 to −0.08) and HLA-DM − S by −0.23 (−0.36 to −0.10), with no divergence between them (CD74 − HLA-DM −0.02, −0.18 to 0.14). Within monocytes of the registered test, HLA-DM followed the structural chains and CD74 carried the fall.

Later change by whether sampling passed day 6 (time-stamped before computing (data seen)). In 21 cohorts recomputed with one program and one sampling rule, the later change in balance (standardized paired change) was pooled separately for the 12 cohorts whose last sample was taken after day 6 and the nine sampled only within the first days: −0.30 (−0.39 to −0.21; $I^2$ 0%; negative in 11 of 12, the twelfth unchanged) and +0.26 (0.01 to 0.51; +0.23, −0.05 to 0.51 without the daily sepsis series, so the interval above zero depends on that 29-patient series). The spread between patients did not narrow from the first to the third sample (ratio of variances 0.99), and the earlier change rose on average in 11 of the 12 cohorts (+0.49, 0.12 to 0.86; $I^2$ 89%).

Divergence of non-survivors (time-stamped before computing (data seen); plan stamped at 20:19:24 GMT on 7 December 2026 and run once; Fig. 6g). In seven cohorts with recorded deaths (193 patients, 39 deaths), the standardized difference between patients who died and those who survived (Hedges g) at the first, second, and third samples was −0.51, −0.58, and −0.87 for structural RNA, −0.70, −0.68, and −0.92 for loading RNA, and −0.63, −0.65, and −0.95 for level. From the first to the third sample the gap widened by 0.43 (−0.17 to 1.03) for structural RNA, 0.25 (−0.39 to 0.89) for loading RNA, and 0.43 (−0.26 to 1.11) for level (0.29 to 0.73 without any one cohort), and without the daily sepsis series by 0.75 (0.09 to 1.41), 0.55 (−0.09 to 1.18), and 0.73 (0.08 to 1.38), so that the widening in structural RNA and in level depends on that 29-patient series; the widening is the pooled within-cohort change in the gap, not the difference between the pooled gaps at the first and third samples. In four studies that enrolled patients with and without sepsis, the difference between the two groups changed by −0.12 (−0.94 to 0.70); it narrowed by 0.66 (0.10 to 1.18) in ANEMONES. In the external COVID-19 cohort, those who died in hospital already had a level 1.03 SD lower in the first 2 days (0.58 to 1.56), and the gap widened by a further 0.29 (−0.30 to 0.89) by days 14 to 27. Balance of those who died and those who survived (post hoc; a descriptive look, not time-stamped): in the same seven cohorts (39 deaths, 154 survivors), with 2,000 resamples of patients within cohorts, the change from the first to the third sample differed between those who died and those who survived by −0.244 (−0.555 to 0.058) in S, −0.130 (−0.414 to 0.169) in L and +0.113 (0.004 to 0.230) in balance, and without the daily sepsis series by −0.361 (−0.723 to −0.013), −0.247 (−0.579 to 0.087), and +0.114 (−0.012 to 0.242), so that the differences in S and in balance depend on that 29-patient series; over the second interval alone the balance difference was +0.077 (−0.024 to 0.188), and +0.109 (−0.008 to 0.224) without the daily sepsis series. Code: descriptive_excess_loading_20261208, deposited with the code.

External cohort with daily clinical records (time-stamped before computing (data seen)). Whole-blood RNA-seq of the Mount Sinai COVID-19 Biobank (GEO GSE215865; Thompson et al., 2023) was matched to its clinical table (Synapse syn46650560, version 1) by blood sample identifier. The data were first analyzed under a registered test of recovery capacity (https://osf.io/jhcz5), which could not be evaluated: 24 patients met its entry criterion, against 30 required. The analyses reported here were specified afterwards, each in a plan time-stamped before computing. Level and in-hospital death (383 patients, 70 deaths; hazard ratio per 0.25 log2): 0.83 (0.77 to 0.90) unadjusted; 0.84 (0.78 to 0.91) with age and sex; 0.82 (0.72 to 0.92) with blood cell composition; 0.85 (0.77 to 0.95) with neutrophil share; 0.84 (0.77 to 0.92) with an inflammation score (mean of S100A8, S100A9, and S100A12); 0.88 (0.79 to 0.97; 335 patients, 62 deaths) with the score and C-reactive protein; 0.82 (0.76 to 0.87) with level updated at every sample. Balance at the first sample was not associated with death (1.11, 0.93 to 1.31, with the inflammation score), and the inflammation score correlated more with balance here ($R^2$ 0.13) than in the sepsis cohorts (0.014). Worsening (193 patients moderately ill at and before the first sample; 25 events): level 0.78 (0.67 to 0.91) and balance 0.93 (0.69 to 1.26), both updated at each sample. Transitions between consecutive samples: improvement was the first change from a severe to a moderate day (28 patients with expression at both samples), compared with the first pair of consecutive samples of patients whose every recorded day was severe (29); worsening was as defined above (16), compared with patients whose every recorded day was moderate (89); contrasts were adjusted for the sampling interval and the starting value (Fig. 7b). Improvement: S +0.51 (0.21 to 0.82), L +0.48 (0.22 to 0.75), level +0.49 (0.22 to 0.77), balance −0.09 (−0.25 to 0.08; −0.06 with the change in neutrophil share). Worsening: S −0.51 (−0.80 to −0.22), L −0.38 (−0.67 to −0.09), level −0.44 (−0.72 to −0.16), balance +0.17 (0.04 to 0.29); the neutrophil share rose by 4.7 percentage points in this group. Shortfall of later recovery (89 patients sampled three times, 22 in-hospital deaths): structural 0.71 (0.56 to 0.83), loading 0.67 (0.52 to 0.80), and a model of the first interval alone, trained on the seven cohorts with recorded deaths, 0.39 (0.24 to 0.55); paired difference 0.31 (0.10 to 0.51); per SD of the structural shortfall, odds ratio 1.86 (1.11 to 3.09), and 1.68 (0.99 to 2.86) with the concurrent change in the inflammation score. Glucocorticoids: at the start of treatment (17 pairs), S and L fell equally (−0.72 each; balance −0.001, −0.12 to 0.12); after a stop (9 patients against 67 who continued), balance changed by +0.12 (−0.10 to 0.33).

Shortfall of later recovery in nine cohorts and the information it adds (time-stamped before computing (data seen)). The odds ratio of death per SD of the structural shortfall was above 1 in eight of the nine cohorts with three samples and recorded deaths (406 patients, 78 deaths; three Mount Sinai survivors without severity recorded at the third sample are not in the per-cohort fits): burn 4.17 (0.95 to 18.35), GSE309086 1.75 (1.07 to 2.85), ANEMONES sepsis 1.86 (0.88 to 3.93), burn shock trial 1.10 (0.31 to 3.94), daily sepsis series 0.79 (0.32 to 1.95), Mount Sinai 1.93 (1.14 to 3.26), PREVAIL 2.08 (0.74 to 5.86), ANEMONES cardiac arrest and SIRS 1.98 (0.49 to 7.98), and COVID-19 ARDS 1.05 (0.26 to 4.23). Pooled with random effects: 1.70 (1.30 to 2.22; $I^2$ 0%); the seven cohorts of the screen 1.54 (1.02 to 2.31) and the two COVID-19 cohorts 1.83 (1.28 to 2.62). Added to the structural level at the third sample (and to cohort, or to the severity recorded on that day in the COVID-19 cohorts), the shortfall gave odds ratios of 0.99 (0.63 to 1.55) in the seven cohorts, 1.67 (0.49 to 5.66) in Mount Sinai, and 0.72 (0.32 to 1.63) in GSE309086, and leave-one-out AUCs of 0.73 against 0.74, 0.87 against 0.87, and 0.72 against 0.73. The shortfall is computed from the third-sample level, and the severity on that day lies on the path from a low level to death, so this comparison favors no added information; in likelihood-ratio tests the later structural value added to the shortfall and the shortfall did not add to it (below).

Second COVID-19 cohort (GSE309086; registered before the expression data were downloaded, https://osf.io/n2e4f). Adults presenting to the emergency department of one hospital with acute respiratory illness were sampled on days 0, 3, and 7; single-cell RNA was summed by sample and cell type. The registered layer, classical monocytes, was not separated in the deposit, and all mononuclear phagocytes were used instead (registered deviation). The registered test, a change in balance per step of illness between consecutive samples, gave +0.076 (−0.009 to 0.162; Holm-adjusted p 0.081), in the predicted direction; balance fell with improvement against no change (−0.15, p 0.0007). The structural shortfall from day 3 to day 7 identified the 17 of 127 patients who died with an AUC of 0.64 (0.46 to 0.81), against 0.52 for the first interval alone.

Worsening across four series and the shares of blood cells (post hoc). In Mount Sinai (moderate to severe illness, 16 against 89 patients; severe illness to end-organ damage, 17 against 2) and GSE309086 (to intubation, 11 against 283 pairs; intubated patients who died against those who survived, 20 against 59), balance rose with worsening in all four series: pooled standardized difference +0.43 (0.15 to 0.71; $I^2$ 0%; +0.47, 0.16 to 0.79, without the series with two reference patients), with no gradient by the severity of the step. The rise with worsening in Mount Sinai was +0.17 before and +0.18 after adjustment for the changes in neutrophil, lymphocyte, and monocyte shares; the fall with improvement in GSE309086 was −0.11 and −0.09 in mononuclear cells and −0.17 and −0.15 in mononuclear phagocytes, before and after adjustment for cell shares.

Severity of cohorts and of patients (post hoc; grades and sampling times extracted from public descriptions by a reader blind to the results and time-stamped before matching). In 21 cohorts graded 1 (emergency department or ward), 2 (intensive care or oxygen), or 3 (shock, organ support, or major injury), the early rise in balance (dz) was +0.19 (0.03 to 0.36), +0.25 (0.05 to 0.45), and +0.57 (0.20 to 0.93); per grade +0.26 (−0.08 to 0.59). The time from the insult to the first sample neither predicted the early rise (−0.01 per doubling, −0.15 to 0.12) nor reduced the slope of severity (+0.25, −0.10 to 0.60). The later fall did not vary with grade. Within nine cohorts with severity recorded for each patient at entry, more severely ill patients started from a lower level (six of nine cohorts; median Spearman $\rho$ −0.47), but their early rise was not larger (pooled $\rho$ +0.03, −0.05 to 0.11); the early rise in level was not larger either (pooled $\rho$ −0.09, −0.25 to 0.08). The range of severity within these cohorts was narrow and often recorded in two levels. Disease category (sterile injury, bacterial infection, or viral infection, assigned by the blinded reader) explained none of the between-cohort variation in the early rise, and the slope of severity was unchanged when it was added (+0.25, −0.19 to 0.69); within the seven cohorts of bacterial infection, which spanned all three grades, it was +0.28 (−0.10 to 0.66).

Summary of tests in cohorts not used to define the balance.

| Test | Cohort | Specification |
| --- | --- | --- |
| Later fall within blood monocytes | COVID-19, single-cell RNA, 66 patients (Lin et al., 2024) | Registered before the data were opened (https://osf.io/wxyca) |
| Ordering of a patient's intervals | Nine cohorts meeting fixed criteria (176 patients), seven of them new to the screen (116) | Protocol written before download (Amendment 18) |
| Clinical course and death | Mount Sinai COVID-19 Biobank, 383 patients (Thompson et al., 2023) | Time-stamped before computing (data seen) |
| Balance with the change of illness | GSE309086, emergency department, 208 patients (127 with samples on days 0, 3, and 7; Slowikowski et al., 2025) | Registered before download (https://osf.io/n2e4f) |

Designs that worked against the hypotheses (review of every amendment and registered test, 8 December 2026). Several fixed rules made an unfavorable reading more likely; the readings are kept as specified, and the design features are listed in Supplementary Data 2 (Design notes). In brief: the within-cohort severity analysis of the order rule (odds ratio 0.67; 0.43 without the daily sepsis series) used death as the severity measure in three cohorts and pooled five cohorts sampled only in the first days, where a rule that assumes recovery by the third sample is expected to fail in patients still worsening (0.69 in those five, 0.28 without the daily sepsis series; 0.64, 0.22 to 1.83, with a recovery sample); the test of reversal against slowing had no category for a later fall without a shown early rise; the transcriptome-defined cell state was built from the genes that changed most in the same samples and so carried the phase of sampling; adjustment for the mean of the nine genes extrapolated where every patient's mean changed (78% of the fall kept), and adjustment for six lineage scores doubled the interval (72% kept); the summary within monocytes combined a series from day 1 to day 5, before the peak; the first test of phase beyond level used only the 51 patients with all three samples ($p = 0.068$; $p = 0.0002$ with all 166 sampled at least twice, post hoc); the interferon-γ test in GSE46914 used endotoxin-tolerant mixed mononuclear cells of six donors; the registered test in the external cohort (https://osf.io/jhcz5) set its threshold from an expected 35% of patients with a structural surge, against 11% observed; and the proxies used to explain the seven cohorts (a neutrophil score, onset recorded or not) tracked what they stood for poorly.

Further limitations. A single patient's change in balance was only moderately reproducible (0.59 for one pair of genes measured twice). Scores of glucocorticoid- and interferon-induced transcripts did not account for the changes within patients. The fall was not seen in cultured monocytes. The larger effect of hydrocortisone in patients with a low interferon-γ to interleukin-10 ratio rests on seven treated patients. Only one adult sepsis cohort in the fixed screen had early, middle, and late samples. The early rise was largest in the most severely ill cohorts, whatever the timing or type of illness, but did not differ by severity among patients within cohorts, whose range of severity was narrow. Patients who did not complete sampling tended to die more often, which would understate later differences between survivors and non-survivors. Changes in cell proportions carried part of the later fall, and averaging sparse single-cell values, as prespecified, compresses differences in weakly expressed transcripts such as HLA-DM. The shortfall of later structural recovery carried the same prognostic information as the structural level at the third sample rather than adding to it. The registered test in patients with large changes (https://osf.io/b6k29) could not be evaluated, because its probe rule excluded two of three series and the third had 8 of 40 planned patients, although accuracy matched that expected from each cohort's mean and spread. The order rule did not order the seven cohorts new to the fixed screen, which by design excluded every sepsis cohort used for fitting.

Added information after the first days (time-stamped before computing (data seen)). In the nine cohorts with three samples and recorded deaths (409 patients, 78 deaths), models with cohort terms were compared by leave-one-out AUC; these AUCs include differences in mortality between cohorts, whereas the within-cohort AUCs of Fig. 6j, pooled across cohorts, are 0.55, 0.65, and 0.72. The level at the first sample gave 0.64; adding the shortfall of structural recovery gave 0.71 (difference 0.06, 0.02 to 0.11; continuous net reclassification 0.53, 0.31 to 0.75); adding the level at the third sample gave 0.76 (0.12, 0.05 to 0.18); adding its structural and loading parts gave 0.76, with odds ratios per SD of 0.54 (0.29 to 0.98) for the structural chains and 0.64 (0.36 to 1.14) for the loading machinery; the change in AUC when the shortfall was added to the third-sample level was −0.002 (−0.01 to 0.00), a criterion that the simulations below show to be insensitive. In the external cohort with daily records, deaths followed the third sample by a median of 11 days (interquartile range 7 to 13); without the four deaths within two days the odds ratio of the shortfall was 1.93 (1.13 to 3.30) and the AUC 0.71, as with them. In the seven cohorts of the screen, the third sample was taken at the same protocol time in patients who died and in those who survived, and adjustment for the interval left the pooled odds ratio unchanged (1.56 against 1.56). The catch-up of the structural chains relative to the loading machinery (fall in balance from the second to the third sample) was associated with lower mortality (0.75, 0.58 to 0.96; per cohort 0.76, $I^2$ 0%), but at a given level at the third sample, which the catch-up requires, it added little (0.97, 0.74 to 1.27; AUC 0.763 against 0.760); in the external cohort, glucocorticoid use between samples, the change in neutrophil share, and the change in an inflammation score did not account for it. Early lag alone (mean balance of the first two samples) was not associated with death (1.05, 0.81 to 1.35). Three samples measure the net catch-up, not its speed; whether fast recovery after a deep lag carries risk needs dense sampling around the turn of illness.

Further analyses (post hoc unless stated; one plan time-stamped before computing). Later fall in the 12 cohorts sampled past day 6: −0.30 (−0.41 to −0.19), $\tau$ 0, 95% prediction interval −0.42 to −0.18; unrelated to the sampling interval within these cohorts (slope −0.03 per doubling); arrays −0.32 and RNA-seq −0.22 (meta-regression p 0.47); with each gene standardized to the first sample of its cohort, −0.25 (−0.36 to −0.13), prediction interval −0.43 to −0.07. Per gene (12 cohorts): HLA-DPA1 0.23, HLA-DPB1 0.25, HLA-DQA1 0.19, HLA-DQB1 0.25, HLA-DRA 0.23, HLA-DRB1 0.16, against CD74 0.06, HLA-DMA 0.10, and HLA-DMB 0.14. Weighting for completion of sampling (Amendment 12): IMMERSE −0.23 weighted against −0.22 unweighted; ANEMONES −0.20 (−0.50 to 0.11) against −0.41. Ordering across 34 series of the fixed screen (918 patients; logistic model with a random intercept per cohort): balance 0.63 (0.60 to 0.67), level 0.46 (0.43 to 0.49). Death in the nine cohorts with three samples and recorded deaths (409 patients, 78 deaths): AUC within cohorts, pooled with random effects, 0.55 (0.44 to 0.65) for the admission level, 0.65 (0.57 to 0.72) with the shortfall, 0.72 (0.64 to 0.79) with the third-sample level, and 0.72 (0.64 to 0.78) with the third-sample level and balance; calibration slopes of the leave-one-out predicted risks of these four models (logistic models with cohort terms; all patients together) 0.66, 0.72, 0.79, and 0.77 (intercepts −0.45 to −0.25; Brier scores 0.149 to 0.133), so predicted risks were too extreme and the models are not offered for absolute risk. With three genes in each part (HLA-DRA, HLA-DPA1, HLA-DPB1 against CD74, HLA-DMA, HLA-DMB; eight cohorts, 282 patients), odds ratios per SD at the third sample were 0.82 (0.41 to 1.65) for the structural part and 0.50 (0.25 to 1.03) for the loading part, with similar internal consistency (Cronbach $\alpha$ 0.82 to 0.96 and 0.77 to 0.93). Beyond the third-sample level, early lag (0.97), cumulative balance (0.99), and their products with balance or level were not associated with death, nor was balance at the third sample (1.05, 0.79 to 1.40; time-stamped before computing (data seen); the component odds ratios had been seen). Without patients exposed to glucocorticoids (seven in the burn shock trial, 36 in the external cohort), the shortfall gave 1.71 (1.29 to 2.28). External cohort, fixed landmark on day 7 (116 patients, 34 deaths; Cox models): hazard ratio per SD 0.60 (0.43 to 0.84; C 0.66) for the admission level, 0.48 (0.35 to 0.66; C 0.74) for the landmark level, 0.56 (0.39 to 0.81) for the landmark level with the severity recorded that day, and 0.62 (0.42 to 0.92) among the severely ill alone (67 patients, 33 deaths; model with landmark balance); landmark balance (1.13), early lag, and cumulative balance added nothing; without deaths within 48 hours, 0.71 (0.43 to 1.18; 109 patients, 27 deaths; model with severity and landmark balance) (Fig. 6c). The landmark set comprised patients alive in hospital on day 7 after the first sample who had a sample on days 5 to 9 (the one nearest day 7) and severity recorded that day; time ran from the landmark, and discharge was censored. Same-day increment (time-stamped before computing (data seen); plan and scripts stamped on 8 December 2026, 21:03 GMT): Harrell's C was 0.64 for the severity recorded that day alone and 0.75 with the landmark level added (gain 0.10, 0.03 to 0.19; patient bootstrap, 2,000 resamples with the model refitted, 53 discarded for non-convergence; likelihood-ratio $p = 0.004$); without deaths within 48 hours, 0.61 and 0.66 (0.05, −0.02 to 0.17; $p = 0.17$). Of the 34 deaths, 33 were in patients severely ill that day, which bounds the C of severity alone; no correction for optimism was made, the two models being treated alike. Surface HLA-DR protein, measured with antibody-derived tags on mononuclear phagocytes of the second COVID-19 cohort (112 patients, 13 deaths), gave AUCs of 0.60 at admission and 0.72 at day 7, against 0.81 for structural RNA at day 7; adding the day-7 surface value to the admission value raised the AUC by 0.16 (−0.04 to 0.36) and adding day-7 structural RNA by 0.28 (0.05 to 0.49), and with all three in one model the association lay with structural RNA (odds ratio 3.65, 1.40 to 9.53). The paired difference in AUC between day-7 structural RNA and day-7 surface HLA-DR in the same patients was 0.08 (−0.05 to 0.23; patient bootstrap; time-stamped before computing (data seen)), so the two were not shown to differ; with 13 deaths the comparison is exploratory.

Patients who entered the repeat analyses of the external cohort (time-stamped before computing (data seen); descriptive; a first run stopped at a count check before any comparison was made, and the corrected script was time-stamped before it ran). Of the 383 patients with level, balance, follow-up, and outcome at the first sample, 110 were in the day-7 landmark set (116 patients, six of whom lacked level at their first sample) and 89 in the three-sample set; 78 were in both. The worsening analysis used 193 of the 272 patients moderately ill at and before the first sample (26 worsened; the 25 intervals with level and balance entered the model). Patients at the landmark were more often severely ill at the first sample than the other 273 (58% against 25%; difference 33 percentage points, 23 to 44), with a lower first-sample level (−0.56, −0.73 to −0.39) and a higher balance (0.16, 0.08 to 0.25); 28% against 14% died in hospital. Of the 273, 26 had died and 149 had been discharged before day 7, and 98 were in hospital without a qualifying sample or severity record. The three-sample set differed from the other 294 in the same way (severe 56% against 28%; level −0.52, −0.70 to −0.33; balance 0.18, 0.09 to 0.28; deaths 25% against 16%). The repeat measurements therefore describe patients who stayed in hospital for about a week, the more severely ill part of the cohort, and do not extend to those discharged earlier (Supplementary Fig. 12); the differences in mortality are conditional on surviving in hospital to the time of entry.

Forecasting a persistently low level (time-stamped before computing (data seen); one plan and its scripts; no deviation). Persistence: in the 26 adult cohorts (769 patients), a level in the lowest third of the cohort at the third sample was forecast from the first two samples by logistic models fitted in the other cohorts. With the level at the second sample and its change from the first, the pooled within-cohort AUC was 0.79 (0.74 to 0.82); adding balance at the second sample and its change gave 0.78 (0.74 to 0.82; paired difference −0.01, −0.02 to 0.01), and the leave-one-cohort-out $R^2$ of the third-sample level was 0.44 with either model. With two earlier levels among the predictors of a third level, this design leaves little for any other variable; it shows that the course of level forecasts itself and does not test what balance marks. Surface protein (exploratory): in the second COVID-19 cohort (111 patients with RNA on days 0 and 3 and surface HLA-DR on days 0, 3, and 7; 37 in the lowest third on day 7), surface HLA-DR on days 0 and 3 forecast a low day-7 value with a leave-one-out AUC of 0.74, RNA level 0.69, RNA level and balance 0.67, and all together 0.72 (difference from the surface values alone −0.01, −0.07 to 0.04).

Which quantity carries the risk after the first days (time-stamped before computing (data seen); no deviation; specified after the comparisons above were questioned as favoring level). In the nine cohorts (409 patients, 78 deaths; cohort terms in every model), the structural and loading parts of a sample were entered in one unit, the cohort's SD of level at that sample, so that the model with S and L and the model with level and balance are one model written two ways. At the third sample the odds ratios per unit were 0.53 (0.32 to 0.86) for S and 0.65 (0.37 to 1.14) for L, that is, 0.34 (0.25 to 0.48) for level and 1.11 (0.67 to 1.83) for balance. Likelihood-ratio tests of three restrictions: level alone suffices (equal coefficients), not rejected ($\chi^2$ 0.16, $p = 0.688$; $p = 0.754$ with the admission level in every model, as in Fig. 6j); the structural chains alone suffice, not rejected ($p = 0.13$; 0.14); the loading transcripts alone suffice, rejected ($p = 0.009$; 0.019). At the first sample none of the three was rejected, and at the second only the restriction to the structural chains alone was ($p = 0.017$); within-cohort AUCs for S, L, and level alike were 0.62 to 0.63 at the first sample and 0.68 to 0.70 at the second. Shortfall and later value, in both directions: the shortfall did not add to the admission level with the third-sample level ($p = 0.56$) or with the third-sample S ($p = 0.70$), nor to the third-sample S alone ($p = 0.46$), whereas the third-sample level and the third-sample S each added to the shortfall ($p < 0.001$); the shortfall correlated with the third-sample S at −0.66, and by double machine learning (XGBoost nuisance functions, five folds, 20 repetitions) its risk difference per SD at the same third-sample S and L was −0.02 (−0.08 to 0.03). Reading a patient against their own start therefore added nothing once the later structural value itself was known; what it adds to the first two samples is given in the next paragraph. The measure of added information: for balance added to the third-sample level, the likelihood-ratio p was 0.732 and the continuous net reclassification 0.12 (−0.12 to 0.36), while the change in leave-one-out AUC was −0.002 (−0.005 to 0.001). In data simulated from the fitted model, in which the association is real (odds ratio 1.05), the likelihood-ratio test detected it in 6% of 2,000 data sets and the criterion used above (bootstrap interval of the change in leave-one-out AUC above zero) in 0% of 300; even for S added to L ($p = 0.020$) that interval reached zero (0.003, −0.013 to 0.018). A small change in AUC is therefore no evidence against an association, and the main text reports odds ratios and likelihood-ratio tests. At the same course of level over the three samples (double machine learning), the risk difference per SD of the third-sample balance was 0.01 (−0.04 to 0.05), and 0.02 (−0.03 to 0.07) with the endotype scores also controlled (eight cohorts, 282 patients). The third-sample balance at a given level was not associated with death ($p = 0.688$ to 0.754; post hoc).

Shortfall against the recovery expected from the first two samples (time-stamped before computing (data seen); no deviation). The standardized change of the structural chains from the second to the third sample was regressed on the first-sample S and L and their changes to the second sample in the survivors of the other eight cohorts, and the expectation was applied to every patient of the held-out cohort; the shortfall is the expected minus the observed change. It correlated at 0.99 with the shortfall of Fig. 6i, whose expectation was learned in all patients of the other cohorts. Patients who died fell short of the survivors' course in eight of the nine cohorts (pooled difference from survivors −0.51, −0.78 to −0.24; $I^2$ 0%). Among the 201 patients whose expected change lay in the upper half of their cohort (52 deaths; these were the patients still low at the second sample, mean level −0.71 SD against +0.69 in the others), deaths by third of the shortfall were 11 of 67, 14 of 67, and 27 of 67, the odds ratio per SD was 2.45 (1.62 to 3.71), and the within-cohort AUC was 0.71 (0.59 to 0.81), against 0.60 for a lower level at the second sample; among the other 208 (26 deaths) the odds ratio was 1.62 (1.08 to 2.43) and the AUC 0.63 (interaction 1.53, 0.87 to 2.68; $p = 0.14$). Among patients whose structural chains were already rising from the first to the second sample, the odds ratios were 1.46 (1.04 to 2.07) in those rising and 2.99 (1.84 to 4.88) in the others; the two groupings select nearly opposite patients, because the model expects a rebound after a fall, so the shortfall marked death in every group and most strongly after an initial fall. Added to the S and L of the first two samples (AUC 0.71), the shortfall gave an odds ratio of 1.87 (1.40 to 2.50; likelihood ratio $p < 0.001$); in a linear model this equals adding the third-sample S. In the second COVID-19 cohort only three patients worsened between days 3 and 7 (shortfalls +1.17, +1.31, and +2.06, against a mean of +0.07 in 105 unchanged and −0.75 in 18 who improved; description only).

Rise and fall of the structural chains between samples (time-stamped before computing (data seen); not registered; plan and addendum stamped at 07:57:49 and 08:00:05 GMT, 7 December 2026; existing data used with the author's agreement). With three sparse samples, structural chains that rise fast and then fall back relative to the loading machinery between draws are recorded at the next sample as a shortfall, as are chains that never caught up; the plan stated that such a test could support but not exclude this course. In the seven cohorts with recorded deaths (193 patients, 39 deaths after the third sample), changes from the first sample were expressed in cohort SD, and a segment was called flat below 0.20 SD. Three tests were primary, and none passed: a rise-then-fall shape of the structural chains was not shown to be more frequent in those who died (within-cohort difference −0.038, −0.150 to 0.089; one-sided p 0.75; Holm 1.0); the curvature adjusted for the total change gave an odds ratio of 1.087 (0.695 to 1.700; one-sided p 0.64; Holm 1.0); and a sequence with balance high first and the chains rising afterwards went with slightly fewer deaths, the direction opposite to that predicted (−0.033, −0.196 to 0.105; p 0.62). A reverse sequence, declared descriptive in advance as a control, was not shown to go with more deaths: patients whose structural chains rose by more than 0.20 SD in the first interval and whose balance then rose by more than 0.20 SD in the second, the chains falling back relative to the loading machinery, died in 5 of 23 against 29 of 131 in the comparison group (within-cohort difference 0.140, −0.074 to 0.329; one-sided p 0.16; four patients who also met the definition of the other sequence, none of whom died, were left out); at thresholds of 0.10 and 0.30 the differences were 0.007 (−0.230 to 0.244) and 0.102 (−0.118 to 0.301). In the 23 patients compared (12 with a rise-then-fall shape and 11 with a steady rise), the mean change of the structural chains was +1.01 SD at the second sample and +0.81 at the third, and that of the loading machinery +0.93 and +1.29, so the loading transcripts were still rising while the chains fell back; these means and counts come from the stamped patient table (outputs/shape_patients.csv). Limitations: 39 deaths; three samples cannot place a peak between draws; several thresholds were examined; in a mixed model with a quadratic term in time the curvature did not differ between patients who died and those who survived (interaction −0.004, p 0.78), so the shape is that of a few patients, not of those who died as a group; five deaths had the rise-then-fall shape, no more than two from one cohort.

History and rebound (time-stamped before computing (data seen)). Two analyses asked whether a fast structural rebound after a deep lag goes with a worse outcome, an interaction of history and rebound. Nine cohorts with three samples and recorded deaths (409 patients, 78 deaths; plan time-stamped at 01:21:37 GMT on 8 December 2026, when the same interaction in seven of these cohorts had been seen): depth was the mean balance at the first two samples and rebound the fall in balance from the second to the third sample, each standardized within cohort, in a logistic model of death with cohort terms. The interaction was 1.14 (0.92 to 1.40; one-sided p 0.11), rebound alone 0.72 (0.56 to 0.93), and depth 1.15 (0.88 to 1.51); without the burn shock trial and the COVID-19 ARDS cohort, 1.11 (0.89 to 1.37), and in whole blood alone 1.01 (0.79 to 1.29). A surge between samples could not be resolved: in the external cohort (104 patients with at least four samples), the 90th percentile of the change in structural RNA between consecutive samples of patients whose condition was unchanged was 0.97 log2, and one patient exceeded it. One deviation, a surge count made invalid by missing values, was corrected and time-stamped before the single valid run; the interaction estimates were identical in both runs. Second COVID-19 cohort (GSE309086; data already opened; plan and script time-stamped at 23:47:07 GMT on 7 December 2026, run once, results time-stamped): in patients with samples on days 0 and 3 and a known condition afterwards, worsening was defined as in the registered test, a condition on day 7 or day 28 worse than on day 3, death included (mononuclear phagocytes, the primary layer, 30 of 208 patients; all peripheral blood mononuclear cells, the secondary layer, 32 of 214). Rebound was the fall in balance from day 0 to day 3 (the rise of the structural chains relative to the loading machinery), duration the days of symptoms before day 0, and depth the balance on day 0, each per SD, in a logistic model with both interactions, the level on day 0, and the clinical tier on day 3; both interactions were predicted to exceed one (one-sided). In the primary layer, rebound × duration was 1.06 (0.71 to 1.58), rebound × depth 1.08 (0.80 to 1.46), and rebound alone 0.79 (0.50 to 1.25); in the secondary layer, 1.56 (1.00 to 2.42; lower limit 0.999; one-sided p 0.025), 0.83 (0.56 to 1.23), and 1.05 (0.67 to 1.64). The primary layer was null, and one of the four interaction terms, in the secondary layer, reached the edge of its interval, without correction for multiplicity and with few events; the result is not confirmed. The registered test of recovery capacity (https://osf.io/jhcz5) could not be evaluated (Table 1).

Interferon-γ in endotoxin-tolerant cells (time-stamped before computing; Amendment 23, plan DigiCert-stamped at 03:35:55 GMT on 5 December 2026, when the data set was held but no value had been read; results stamped at 03:37:01 GMT). GSE46914 holds mixed mononuclear cells of six donors in four conditions: medium, lipopolysaccharide once, lipopolysaccharide after lipopolysaccharide priming (tolerant), and tolerant cells with interferon-γ; it has no condition of naive cells with interferon-γ, so whether tolerance changes the effect of interferon-γ was not tested. Tolerant cells with interferon-γ against tolerant cells, balance changed by +0.253 (0.041 to 0.440; bootstrap 95% interval) and rose in five of six donors (exact sign-flip $p = 0.094$); the plan had predicted a fall. The contrast with resting monocytes of other donors, in which interferon-γ lowered balance (Fig. 3a), is across data sets and is not a test.

States defined by the two axes (time-stamped before computing (data seen); one deviation: pairs lacking either axis had not been left out before the rule was applied, which was corrected and re-stamped before the results reported here). Pairs of consecutive samples were classified with thresholds fixed in the plan: a change counted when it exceeded half an SD of the cohort's changes, and a value was high or low in the upper or lower third of the cohort. Three sets of pairs: 26 adult cohorts sampled three times (769 patients; state from the first two samples, what follows from the third); the external COVID-19 cohort (162 pairs with daily severity); and mononuclear phagocytes of the second COVID-19 cohort (337 pairs, days 0 to 3 and 3 to 7). Models carried cohort terms and variances clustered by patient; binary outcomes of the three-definition comparison used linear probability models so that empty cells did not stop a test; the five primary outcomes (level rising in the next interval and the next change of level; worsening among the moderately ill; clinical worsening and improvement in the second cohort) were corrected by Holm's method within each family of tests. By both axes (Fig. 7a): level falling with balance rising, level low and unchanged with balance high, level rising with balance falling, level high with balance low, and other pairs (399 of 769, 51 of 162, and 66 of 337). Worsening among the moderately ill: 6 of 16, 4 of 17, 0 of 13, 1 of 25, and 5 of 34 ($p < 0.001$); improvement in the second cohort: 0 of 43, 3 of 58, 30 of 142, 5 of 28, and 7 of 66 ($p < 0.001$); clinical worsening in the second cohort: 4 of 43, 3 of 58, 1 of 142, 1 of 28, and 5 of 66 ($p = 0.037$). By level alone (descending, stalled low, catching up, recovered): worsening 8 of 24, 5 of 30, 1 of 7, and 2 of 44 ($p = 0.050$); improvement in the second cohort 2 of 62, 6 of 85, 9 of 82, and 28 of 108; clinical worsening there 7 of 62, 5 of 85, 0 of 82, and 2 of 108; level rising in the next interval 45%, 41%, 37%, and 17% (each $p < 0.001$); death in the 193 patients of the adult cohorts with records, 14 of 60, 10 of 53, 8 of 27, and 7 of 53 ($p = 0.39$). With four other pairs of thresholds the readings held, except worsening in the external cohort at one of them ($p = 0.13$). By balance alone (rising, high and unchanged, falling, low): improvement in the second cohort 3 of 61, 8 of 95, 10 of 74, and 24 of 107 ($p = 0.004$; Holm 0.018); worsening in the external cohort 7 of 25, 6 of 30, 1 of 16, and 2 of 34 ($p = 0.071$); severe illness at the later sample there 17 of 42, 13 of 44, 9 of 30, and 6 of 46 ($p = 0.014$). Added information, in both directions: the balance states added nothing to the level states for any primary outcome ($p = 0.23$ to 0.95), whereas the level states added to the balance states for four of the five (Holm-adjusted $p < 0.001$ to 0.025; worsening in the external cohort, 0.062). Balance moved with the state: in the second cohort it rose in 43 of 62 descending pairs and in 12 of 82 catching up ($p < 0.001$), in the external cohort in 21 of 34 and 8 of 26, whereas in the first interval of the adult cohorts it rose in most pairs of every state. Clustering without rules (k-means on the standardized level, balance, and their changes; four clusters) agreed with the level states at an adjusted Rand index of 0.42 in the second cohort, whose clusters were low falling level with high rising balance, unchanged, rising level with falling balance, and high level with low balance, and at 0.20 to 0.21 in the two whole-blood sets, where silhouettes were low (0.19 to 0.30) and the states are sections of a continuum; the four clusters of the adult cohorts were stable on resampling (mean adjusted Rand index 0.62). Within a level state, the balance split did not separate the primary outcomes by the model fixed in the plan; for worsening in the external cohort that model could not be estimated because of empty cells, and a Mantel-Haenszel test added after the counts had been seen gave 13 of 55 against 3 of 50 (odds ratio 3.97, 1.02 to 15.4). Thresholds are relative to each cohort and cannot be applied to a single patient; the clinical direction is concurrent with the pair, not forecast from it; balance, a difference of two means, is measured with more error than level and is diluted by other cells in whole blood.

Forward test of the states (time-stamped before computing (data seen); no deviation). The state came from one pair of consecutive samples, and the outcome from what followed the later sample. External cohort: the first pair of sampling days of each patient, at most 7 days apart (262 patients); among the moderately ill on the day of the later sample, a severe record or death in the next 7 days (13 of 107); among the severely ill, a moderate record without death (33 of 100). Second COVID-19 cohort: state from day 0 to day 3, improvement from day 3 to day 7 at the same illness tier on day 3 (18 of 126). None of the three definitions separated these outcomes after correction within each family (level states: $p = 0.22$, 0.74, and 0.035, Holm 0.10; balance states: 0.47, 0.089, and 0.12; both axes: 0.80, 0.51, and 0.20), and the balance states added nothing to the level states ($p = 0.16$ to 0.56). Counts by level state (descending, stalled low, catching up, recovered): worsening 1 of 17, 5 of 27, 4 of 16, and 3 of 47; improvement in the external cohort 10 of 32, 11 of 35, 7 of 23, and 5 of 10; improvement from day 3 to day 7, 1 of 31, 4 of 43, 7 of 26, and 6 of 26. As continuous values, a higher level at the later sample went with later improvement (AUC 0.70, 0.59 to 0.80, in the external cohort; 0.68, 0.55 to 0.80, in the second cohort, where the change of level gave 0.72, 0.61 to 0.83), whereas the intervals of both balance coordinates included 0.5; worsening, with 13 events, was not separated by any coordinate. Death in hospital (secondary): in the external cohort it differed by level state (5 of 80 recovered, 17 of 61 descending, 14 of 48 catching up, 16 of 73 stalled low; $p < 0.001$) and by balance state (7 of 75 low, 21 of 75 high and unchanged, 13 of 46 falling, 11 of 66 rising; $p = 0.006$), and the balance states added to the level states at $p = 0.043$, uncorrected; in the second cohort (16 of 126) no definition separated it. Worsening from day 3 to day 7 occurred in three patients and was not tested. A second test, specified after the first had been seen, used every pair of consecutive sampling days of each patient of the external cohort (567 pairs, 288 patients; variances clustered by patient) and, in the second cohort, death or mechanical ventilation on day 28 at the same illness tier on day 3 (64 of 208). Again no definition passed correction: worsening in the next 7 days (33 of 217 pairs, 26 patients), level states $p = 0.051$ and balance states $p = 0.042$ (Holm 0.15 and 0.13); improvement (58 of 232 pairs), 0.12 and 0.25; the day-28 outcome, 0.16 and 0.13; balance states added to level states, $p = 0.054$ to 0.42. Without the illness tier of day 3 the day-28 outcome differed by state (level states, 6 of 68 recovered against 19 of 39 descending, $p < 0.001$; balance states $p = 0.036$), so the states went with the later outcome but not beyond the clinical tier of the day. As a continuous value, the level at the later sample carried forward information in all three outcomes (AUC for a lower level 0.66, 0.56 to 0.76, for worsening and 0.77, 0.70 to 0.84, for the day-28 outcome; for a higher level 0.71, 0.62 to 0.80, for improvement), which the four categories lost; the intervals of both balance coordinates included 0.5. The states therefore describe the pathway at the time of sampling; in two tests, a forecast of the clinical change that followed was not shown.

Patients in each state (time-stamped before computing (data seen); descriptive; no deviation). External COVID-19 cohort, the first pair of sampling days of each patient (262 patients, the pairs and states of the first forward test); characteristics on the day of the later sample, or the day before or after; 18 continuous and 16 binary characteristics fixed in the plan; Kruskal-Wallis or chi-square tests across the four states (other pairs left out), with Holm's correction. Medians with quartiles, or counts:

| Characteristic | Level falling, balance rising (36) | Level low, balance high (42) | Level rising, balance falling (48) | Level high, balance low (44) | Other pairs (92) | p (Holm) |
| --- | --- | --- | --- | --- | --- | --- |
| Age, years | 67.5 (54.2 to 79.2) | 66.5 (55.5 to 76.8) | 65.0 (52.8 to 73.0) | 64.5 (57.0 to 80.2) | 65.5 (55.0 to 74.2) | 1 |
| Male | 21 of 36 | 19 of 42 | 27 of 48 | 28 of 44 | 50 of 92 | 1 |
| Days from symptom onset | 16.5 (10.0 to 29.2) | 13.0 (9 to 18.0) | 14.0 (9.2 to 22.2) | 17.0 (10.0 to 23.0) | 13.5 (9 to 21.0) | 1 |
| Severe illness that day | 16 of 31 | 25 of 39 | 15 of 44 | 3 of 36 | 42 of 76 | < 0.001 |
| Invasive ventilation | 7 of 35 | 10 of 41 | 10 of 48 | 0 of 43 | 19 of 89 | 0.24 |
| Intensive care | 10 of 36 | 17 of 42 | 15 of 48 | 6 of 44 | 38 of 92 | 0.94 |
| SOFA score | 2 (0 to 4.5) | 3 (1 to 7) | 1 (0 to 4.2) | 1 (0 to 2) | 2 (0 to 5.2) | 0.28 |
| C-reactive protein | 113 (59.6 to 209) | 95.5 (55.5 to 159) | 78.6 (40.4 to 116) | 32.9 (7.5 to 97.4) | 104 (42.4 to 167) | 0.026 |

| | | | | | | |
|---|---|---|---|---|---|---|
| Ferritin | 694 (243 to 1354) | 939 (266 to 2134) | 701 (340 to 1334) | 506 (231 to 887) | 769 (481 to 1577) | 1 |
| D-dimer | 2.1 (0.96 to 3.9) | 1.9 (1.2 to 3.4) | 1.5 (0.82 to 3.3) | 1.1 (0.51 to 2) | 2 (1 to 3.8) | 1 |
| Procalcitonin | 0.35 (0.14 to 0.72) | 0.26 (0.08 to 1.4) | 0.1 (0.06 to 0.34) | 0.075 (0.04 to 0.32) | 0.29 (0.1 to 1.2) | 1 |
| Lactate dehydrogenase | 392 (321 to 484) | 400 (329 to 660) | 375 (280 to 524) | 306 (217 to 378) | 446 (372 to 599) | 0.42 |
| White cells | 7.3 (5.4 to 12.3) | 9.3 (6.8 to 16.2) | 9.6 (6.3 to 13.2) | 6.7 (5.5 to 9.2) | 8.4 (5.6 to 11.9) | 0.42 |
| Neutrophils, % | 85.5 (74.6 to 88.3) | 83.0 (77.5 to 88.1) | 82.1 (67.4 to 88.5) | 63.5 (53.2 to 70.9) | 81.2 (68.5 to 85.9) | < 0.001 |
| Lymphocytes, % | 7.5 (4.9 to 12.7) | 8.2 (5 to 11.2) | 9.1 (5.6 to 18.1) | 21.2 (14.1 to 29.5) | 9.9 (5.1 to 16.4) | < 0.001 |
| Lymphocyte count | 0.7 (0.5 to 1.2) | 0.8 (0.6 to 1.1) | 1 (0.6 to 1.3) | 1.6 (1.1 to 1.9) | 0.9 (0.59 to 1.3) | < 0.001 |
| Monocytes, % | 5.8 (2.2 to 7.7) | 6.1 (4.3 to 8.2) | 6.7 (3.5 to 9.8) | 9.8 (7.7 to 11.9) | 6.2 (4 to 8.7) | < 0.001 |
| Platelets | 290 (214 to 399) | 242 (187 to 326) | 353 (204 to 506) | 252 (196 to 309) | 264 (179 to 356) | 0.98 |
| Albumin | 2.4 (2.1 to 3.1) | 2.5 (2.1 to 2.8) | 2.6 (2.3 to 2.9) | 3.2 (2.8 to 3.4) | 2.5 (2.1 to 2.9) | 0.0025 |
| Glucocorticoid | 10 of 36 | 9 of 42 | 7 of 48 | 6 of 44 | 26 of 92 | 1 |
| Diabetes | 8 of 36 | 10 of 42 | 11 of 48 | 11 of 44 | 31 of 92 | 1 |
| Chronic kidney disease | 6 of 36 | 2 of 42 | 2 of 48 | 10 of 44 | 17 of 92 | 0.34 |
| Heart failure | 5 of 36 | 2 of 42 | 4 of 48 | 10 of 44 | 10 of 92 | 1 |
| Died in hospital | 7 of 36 | 13 of 42 | 10 of 48 | 2 of 44 | 20 of 92 | 0.42 |

The states did not differ in age, sex, body mass index, any of seven comorbidities, or time from symptom onset: they are states of the illness, not kinds of patient. The clearest division lay between the state with a high level and low balance and the other three, which resembled one another and differed by degree (C-reactive protein and procalcitonin highest where level was falling and balance rising; severe illness on that day least frequent, among the three, where level was rising and balance falling); differences among those three were not tested separately. With the states defined by level alone the reading was the same (recovered against the other three; 15

characteristics differed after correction). Glucocorticoids were in use in 14% to 28% of each state, and an interleukin-6 receptor antibody in one patient of the cohort; treatment followed the clinician's reading of the illness and supports no inference about its effect.

Pneumonia monocytes against healthy controls, an extended loading arm, and a second cohort of mononuclear phagocytes (time-stamped before computing (data seen); no deviation; Fig. 1e; Supplementary Fig. 4; Fig. 4k). Counts of the pneumonia cohort (GEO GSE160329; CD14 monocytes of 69 patients at admission, 56 at 1 month, and 41 healthy controls) were read from the deposited files as log2(CPM + 1); the paired changes of the 50 patients reproduced those of Fig. 2a ($r = 0.996$ and 0.997 for level and balance; balance fell in 36). Against healthy controls, level was lower at admission by 1.37 (1.12 to 1.62) and at 1 month by 0.18 (0.01 to 0.34), and balance higher by 0.50 (0.26 to 0.74) and 0.21 (−0.02 to 0.44). Of the difference at admission, 86% (74% to 98%) had closed by 1 month for level and 55% (31% to 112%) for balance, so balance was not shown to return before level. With CTSS, CTSL, IFI30, and LGMN counted in the loading arm, balance fell by 0.84 (0.67 to 1.02) in 45 of 50 patients, against 0.24 (0.13 to 0.36) in 36 with the three loading genes; CTSS and IFI30 rose (0.30 and 0.22) less than the structural chains (1.17), and CTSL and LGMN fell (0.85 and 0.15). These four genes are not under CIITA and may also follow the activation state of the monocyte. CIITA rose in 47 of 50 patients and moved with level (Spearman 0.84) and not with balance; IL10 fell in 48 of 50 (by 1.34) and moved against level (−0.53); no regulator or signal moved with balance after correction. Across the healthy controls the slope of L on S was 0.13 ($r = 0.40$), too weak a relation to serve as a reference gain; within patients the change of L on the change of S had a slope of 0.74 to 0.80. Level separated admission from health (cross-validated AUC 0.89), and balance added nothing to it. Second COVID-19 cohort, mononuclear phagocytes: balance fell from day 0 to day 7 by 0.15 (0.08 to 0.23) in 86 of 137 patients (sign test $p = 0.004$), from day 0 to day 3 by 0.10 (139 of 208), and from day 3 to day 7 by 0.11 (89 of 130), while S rose by 0.35 and L by 0.19; the change in surface HLA-DR followed the change in level (standardized coefficient 0.61, 0.40 to 0.82, from day 0 to day 7; 120 patients) and not that in balance (0.03, −0.19 to 0.26). Over all 434 intervals of 212 patients (plan time-stamped before computing), the coefficients were 0.65 (0.53 to 0.76) for level and 0.18 (0.04 to 0.32) for balance, which added little beyond level ($R^2$ 0.269 and 0.285); in the 21 patients whose surface HLA-DR did not change from day 0 to day 7, balance did not fall (+0.08, −0.09 to 0.24). The two criteria fixed beforehand for surface HLA-DR not registering balance were therefore not met; without HLA-DRB1, -DQA1 and -DQB1 the balance coefficient was 0.08 (−0.04 to 0.21). With the two arms entered in place of the two axes (specified in the same plan, not as one of its criteria; the coefficients by interval had been seen), the coefficient lay with the loading genes (0.53, 0.30 to 0.78) and not with the structural chains (0.00, −0.26 to 0.25); the two changes were correlated at 0.92, so the division is imprecise. Among the 84 divisions of the nine genes into three and six, the annotated division ranked 13th for the coefficient of balance.

Cell proportions and the early lead (time-stamped before computing (data seen)). Cell proportions were estimated from each whole-blood profile with EPIC (Racle et al., eLife 2017) and MCP-counter (Becht et al., Genome Biology 2016) and entered as covariates in a mixed model of the day-3 lead K, the change of the loading minus the structural transcripts in control standard deviations at a given admission deficit. In the eight cohorts of the registered analysis K was +0.665 (0.443 to 0.888) before adjustment, +0.590 (0.330 to 0.849) with EPIC, and +0.551 (0.301 to 0.801) with MCP-counter. In the six with three samples the change in K from day 3 to day 7 kept its direction, with intervals including zero before (−0.16, −0.33 to 0.01) and after adjustment (−0.17, −0.47 to 0.13; −0.22, −0.49 to 0.05). The registered lead was larger on Affymetrix than on Illumina or Agilent arrays (+0.43, 0.01 to 0.85, against +0.12, 0.01 to 0.22).

Completion of sampling (time-stamped before computing (data seen)). Whether a patient had a third sample was modelled from the first-interval changes of S and L and the cohort, without death, and patients with a third sample were weighted by the inverse of that probability (largest weight 2.2). The odds ratio of death per SD of the structural shortfall was 2.03 (1.20 to 3.45) unweighted and 2.12 (1.38 to 3.26) weighted in 133 of the 193 patients of seven cohorts; 1.92 (1.14 to 3.23) and 1.92 (1.17 to 3.16) in 89 patients of the external cohort; and 1.75 (1.07 to 2.85) and 1.58 (1.08 to 2.30) in 127 patients of the second COVID-19 cohort.

ICU-acquired infection (time-stamped before computing (data seen); no deviation). In the MARS sepsis cohort (GEO GSE65682), 321 patients with a recorded endotype had a recorded status of ICU-acquired infection (46 with infection); level and balance were those of the admission sample. Neither axis was associated with later infection (odds ratio per SD, level 0.87, 0.63 to 1.20; balance 0.93, 0.67 to 1.30; AUC for a lower level 0.55, 0.46 to 0.63), also without the seven deaths within 2 days and among the 249 survivors to day 28, and the axes added nothing to the MARS endotypes ($p = 0.98$); in the same patients a lower level was associated with death by day 28 (0.63, 0.48 to 0.84). The deposit holds one sample per patient at admission and no time of infection, so a persistently low level, the basis of HLA-DR monitoring for secondary infection, could not be tested; with 46 events only an odds ratio of about 1.6 per SD or more could have been detected. A pattern noticed afterwards in these patients (3 of 72 infections where level was above and balance below the median, against 43 of 249 elsewhere; product of level and balance 1.43, 1.04 to 1.97) was turned into two predictions and tested in an independent cohort before its data were read: severe influenza (MOSAIC, GEO GSE111368; first sample of 72 patients, 39 with bacterial co-infection; eight of the nine genes had usable probes). Neither prediction held (product 0.93, 0.50 to 1.73; that quadrant 9 of 14, not the lowest), so the pattern is treated as chance. In that cohort, as main effects, a lower level and a lower balance each went with bacterial co-infection (odds ratio per SD 0.49, 0.28 to 0.88, and 0.54, 0.31 to 0.96); the co-infection was concurrent with sampling.

The axes used with published endotypes (time-stamped before computing (data seen); same plan). Added to the MARS endotypes, level and balance improved the model of death by day 28

(478 patients, 114 deaths; likelihood ratio $p = 0.026$; level 0.70, 0.54 to 0.91, and balance 1.02, 0.81 to 1.28, per SD; in-sample AUC 0.60 for the endotypes and 0.63 with the axes), and the endotypes added to the axes at $p = 0.058$. Added to the SRS endotype in the VANISH trial (176 patients, 48 deaths), they improved it at $p = 0.002$ (level 0.61, 0.41 to 0.93; balance 0.63, 0.44 to 0.92; AUC 0.53 and 0.67), and SRS added to the axes at $p = 0.028$. The association of balance with death in VANISH is that of one cohort; across the nine cohorts with recorded deaths the first-sample balance was not associated with death (0.92, 0.79 to 1.07). For ICU-acquired infection the axes added nothing to the MARS endotypes ($p = 0.98$).

Readings of two to four genes (time-stamped before computing (data seen); no deviation). In the 21 series of the recomputed screen with all nine genes (523 patients; 11 cohorts of the fixed screen), five reduced readings fixed beforehand were compared with the nine-gene axes. Level was carried by any of them (correlation of changes 0.94 to 0.99). For balance, the correlation of changes with the nine-gene value was 0.47 for CD74 against HLA-DRA, 0.59 and 0.55 for HLA-DMB and HLA-DMA against HLA-DRA, 0.70 for HLA-DMB against HLA-DRA and HLA-DPB1, and 0.82 for CD74 and HLA-DMB against HLA-DRA and HLA-DPB1; the later fall, −0.27 (−0.43 to −0.12) with nine genes in these 11 cohorts, was −0.16 (−0.32 to −0.01) with the four genes and not distinguishable from zero with fewer; the share of patients ordered correctly was 67% with nine genes, 69% with four, and 60% to 66% with fewer. Balance computed from genes that a reduced reading did not use agreed with it only weakly (correlation of changes 0.25 to 0.29 for the three- and four-gene readings), so the change of balance in one patient is measured with considerable error, which averaging over genes reduces; none of the reduced readings met the criterion fixed in the plan, which rested on that agreement; a later analysis (below) showed that five- and four-gene readings keep the later fall and the ordering.

Human endotoxemia and macrophage stimuli (time-stamped before computing (data seen); no deviation; predictions derived from the results above and not met). Endotoxemia (GEO GSE3284; blood leukocytes of four volunteers given endotoxin and four given placebo at 0, 2, 4, 6, 9, and 24 hours): against placebo, level fell by 2.35 (1.69 to 3.02) at 2 hours and by 1.36 (0.41 to 2.31) at 4 to 6 hours and was near baseline at 24 hours (−0.40, −1.60 to 0.79), whereas balance did not change (−0.07, −0.21 to 0.08, at 2 hours; −0.14, −0.76 to 0.49, at 4 to 6 hours), S and L falling and returning together. The predicted early rise and later fall of balance was therefore not seen within 24 hours of a single dose of endotoxin; a fall of level of more than 2 log2 units left balance unchanged. Cell proportions change within hours of endotoxin and could not be separated from changes within cells. Macrophage stimuli (GEO GSE46903; GM-CSF-differentiated human macrophages; eight of the nine genes): of eight directions expected from the results in monocytes and patients for interferon-γ, a glucocorticoid, interleukin-10, and two preparations of lipopolysaccharide at 72 hours, none was met with an interval excluding zero and three had the expected sign (interferon-γ: level −0.32, −0.80 to 0.17; balance 0.15, −0.46 to 0.76). Stimuli that lowered class II lowered the structural chains more than the loading genes, without a pattern distinctive of a stimulus. These macrophages, whose class II expression is already high, did not reproduce the responses of blood monocytes.

The level at the first sample and a cohort of surface HLA-DR (time-stamped before computing (data seen); no deviation; the odds ratios by cohort had been seen, so the pooled values by kind of cohort are a rearrangement and not a blind test). In 1,023 patients with septic shock, monocyte HLA-DR on days 1 to 2 did not differ by death at 28 days and did from days 3 to 4 (Monneret et al., 2025). From the medians and quartiles of that report, on a log scale, we approximated odds ratios per SD of 0.96 (0.80 to 1.15) on days 1 to 2, 0.83 (0.69 to 0.99) on days 3 to 4, and 0.72 (0.58 to 0.88) on days 5 to 7; these are our approximations, not values of the report. In the nine cohorts above, level alone gave 0.79 (0.60 to 1.04) in the three of septic shock only (VANISH, the Berlin trial, and the French series; 274 patients, 78 deaths), 0.67 (0.57 to 0.78) in the five of sepsis in intensive care with and without shock (929, 235), and 0.63 (0.47 to 0.84) at first presentation (345, 52); the ratio of septic shock only to the rest was 1.20 (0.89 to 1.63; $p = 0.23$). The approximated value of days 1 to 2 lay within the interval of the cohorts of septic shock and outside that of the others (0.66, 0.57 to 0.76). Severity did not remove the association but located it: in GSE185263 the odds ratio was 0.58 (0.39 to 0.87) with a SOFA score above the median of 2 (148 patients, 32 deaths) and 1.19 (0.68 to 2.10) at or below it (194, 18), interaction per point 0.93 (0.86 to 1.00; $p = 0.061$), and 0.98 (0.68 to 1.40) with the score as a covariate; in VANISH, 0.53 (0.32 to 0.88) with APACHE II above the median of 24 (84, 30) and 1.10 (0.65 to 1.87) at or below it (91, 17), interaction per point 0.97 (0.93 to 1.02; $p = 0.25$). The halves were formed after the fact. In GSE185263 the samples taken in intensive care gave 0.17 (0.07 to 0.41; 80 patients, 20 deaths) and those taken in emergency departments 1.19 (0.78 to 1.82; 265, 32), so the estimate of that cohort partly reflects the difference between the two settings. In the French series of septic shock (GSE95233; 51 patients, 17 deaths; same group as the cohort of surface HLA-DR), per SD of the level on day 1, the odds ratio was 0.59 (0.30 to 1.14) for day 1 and 0.35 (0.16 to 0.74) for day 2 or 3 (Fig. 6d); with both in the model, 0.95 (0.44 to 2.08) and 0.36 (0.15 to 0.84); survivors rose by 0.42 SD and those who died by 0.08. Days of sampling were not recorded in GAinS (enrollment up to day 5 in intensive care), and no cohort had surface HLA-DR, RNA, and deaths together, so whether the remaining difference lies in the time of the first sample or in what whole-blood RNA carries beyond the monocyte surface could not be tested.

The ratio of CD74 to HLA-DR in transcript and in surface protein across monocyte states (time-stamped before computing (data seen); three steps, each with its own plan and script, run once; no deviation; the data set had been analysed before, between people). Monocytes of 10 people measured by CITE-seq (GEO GSE269478; 59,241 monocytes; antibodies to CD74, HLA-DR, and HLA-DR, DP, and DQ together; no antibody to HLA-DM or CLIP, and no isotype controls in the deposit). The monocytes of each person were divided into eight groups by their transcripts, with the class II genes, CD74, CIITA, and the markers used to annotate the cells left out. Within each person, CD74 protein and HLA-DR protein were each regressed across the groups on CD74 RNA and on HLA-DR RNA (the mean of HLA-DRA and HLA-DRB1). D is the sum of two differences: the coefficient of each RNA on its own protein minus its coefficient on the other protein. People, not cells or groups, were the units of the test. In all monocytes D was 4.02 (1.99 to 6.06; positive in 9 of 10 people), each of the two differences was above zero (2.20, 1.06 to 3.33; 1.83, 0.92 to 2.74), and no exchange of protein between the groups of a person reached this value in 2,000. With the nine-gene axes, balance was associated with CD74 protein relative to the antibody to DR, DP, and DQ (1.56, 0.94 to 2.18; 10 of 10) and level was not (−0.07, −0.34 to 0.20). The agreement was not specific to the two proteins: with every other antibody put in the place of CD74 or of HLA-DR, CD74 ranked 36th and HLA-DR 12th of 274, behind markers of classical monocytes (CD62L, CCR2) and of nonclassical monocytes (CD16, CX3CR1). It therefore reflects the difference between these subsets, in which CD74 is lower relative to HLA-DR in nonclassical monocytes in transcript and, more so, in surface protein. Within classical monocytes alone (47,081 cells) D was −0.91 (−2.99 to 1.18; positive in 4 of 10 people) and, with 12 groups, −1.88 (−3.28 to −0.48); CD74 ranked 256th of 274. Across the groups of classical monocytes CD74 RNA and HLA-DR RNA were correlated at 0.99, so that the ratio hardly varied apart from level, and both surface proteins followed their transcripts (correlation 0.79 for CD74 and 0.91 for HLA-DR). In classical monocytes the nine-gene balance was still associated with CD74 protein relative to the antibody to DR, DP, and DQ (1.69, 0.49 to 2.88; 9 of 10), a secondary estimate that the plan reports without a verdict. A third step asked why this differs from the two-gene result (exploratory; the plan was reviewed independently and revised before it was time-stamped). The difference lay in the transcripts and not in the antibody. In the same groups, balance from the nine genes was associated with CD74 protein relative to HLA-DR protein (0.99, 0.55 to 1.43; 10 of 10) as well as relative to DR, DP, and DQ, whereas the ratio of CD74 RNA to HLA-DR RNA was associated with neither (−0.62, −1.68 to 0.45; −0.27, −1.36 to 0.81); the two definitions differed by 1.61 (0.26 to 2.96) and 1.96 (0.29 to 3.63). HLA-DM relative to the structural chains carried most of the association (0.82, 0.34 to 1.29; 10 of 10), which remained without CD74 (1.14, 0.46 to 1.83) and without any other single gene (1.47 to 1.81). It was unchanged with 5 or 12 groups, without the fifth of cells highest in CD16 protein, without the added 1 in the logarithm, and with the total counts of a group as a covariate, and it was not reached when the residuals of the protein contrast after level were exchanged between the groups of a person (two-sided $p = 0.0005$; 2,000 exchanges). It was not specific to these proteins: with each of the 274 antibodies as the outcome, CD74 ranked 29th by its t value across people and HLA-DR and the antibody to DR, DP, and DQ ranked 28th and 36th in the opposite direction, behind CD82, CX3CR1, CD11b, and CD14 among others. Balance apart from level therefore marks a state of classical monocytes along which surface CD74 rises and surface class II falls together with other surface proteins. Three cautions apply. Across the groups balance and level were correlated at −0.96, so the estimate rests on a small part of the variation in balance. The antibody to DR, DP, and DQ rose about three times as steeply with level as the antibody to CD74, which may enlarge the estimate for that contrast; this does not apply to the contrast with

HLA-DR, whose antibody rose as steeply as that to CD74. Leaving out one group changed the sign in 2 of the 10 people. In healthy monocytes at one time point, then, the ratio of CD74 to HLA-DR agrees between transcript and surface protein across monocyte subsets; within classical monocytes the states differ mainly in level, which both proteins follow, and the part of the nine-gene balance apart from level goes with the two surface proteins in the expected direction as one feature of a cell state. Whether the balance in protein follows the balance in transcripts when the balance changes apart from level, as after a stimulus or during illness, could not be tested in these data. Surface CD74 is a small part of the CD74 of a cell.

Editor relative to the dimer and CLIP in primary cells (time-stamped before computing (data seen); before the plan only table headers, sample names, and coverage had been read; run once; no deviation). In primary cells of four healthy donors (Marino et al., 2020; proteomes and HLA class II peptidomes of monocytes, resting and activated B cells, and immature and mature dendritic cells; 14 donor-cell units, 11 with HLA-DM quantified), the share of class II peptides containing the CLIP core fell as HLA-DM protein relative to HLA-DR rose (Spearman $\rho$ $-0.78$, permutation $p = 0.006$; 10 of 11 comparisons within donors in the predicted direction), as the protein balance of loading against structural chains rose ($\rho$ $-0.71$, 14 units, $p = 0.006$), and as CD74 relative to HLA-DR rose ($\rho$ $-0.68$, $p = 0.009$); without the units of the unlabeled donor, $\rho$ $-0.77$ (10 units, $p = 0.013$). The median CLIP share was 0.01% in monocytes and resting B cells, 0.06% in activated B cells, and 1.3% and 1.4% in immature and mature dendritic cells, in which HLA-DR exceeded HLA-DM most; the association therefore runs mainly between cell types, which differ in many other ways, monocytes yielded 100 to 537 peptides with at most two from CLIP, and the donors were healthy. With the same algorithm, a positive control (Olsson et al., 2022; PRIDE PXD024392) gave 4.8% of spectra with the CLIP core in an HLA-DR4 line without HLA-DM, 0.2% with HLA-DM, 0.6% to 2.8% in three clones expressing HLA-DO, and 0.6% after HLA-DO was knocked out, as published.

HLA-DR4 cell system and monocyte reporter (Fig. 5i, j and Supplementary Fig. 11; published data re-read; post hoc). In the DR4 system (Olsson et al., 2022), CLIP-containing signal was expressed as a fraction of recovered peptide ion signal, with technical acquisitions combined within culture; peptides redistributed across 165 source-protein groups. In the primary-monocyte antigen-presentation study (Canaday et al., 2006), we paired intact-antigen and supplied-peptide responses by donor and HLA restriction, retaining the measured surface DR and developmental groups; reporter IL-2 was the readout. We joined published Tables 2 and 3 by donor and restriction, leaving one ambiguous identifier unmatched, and fitted cord versus adult group effects on $\log_2$ intact/peptide reporter activity adjusted for $\log_2$ surface DR, using HC3 t intervals. Alternatives restricted the comparison to overlapping DR levels or estimated a free peptide slope. DR1 and DR3 used different antigens and reporters; their 29 eligible donor–restriction records represent 28 people, and no donor RNA was available for the presentation comparison. In the HLA-DR1 system the reporter response of cord-blood cells relative to adult cells was 0.37 for intact protein and 0.13 for supplied peptide, a ratio of 2.80 (1.32 to 5.93; Holm-adjusted $p = 0.022$); the

HLA-DR3 ratio was 1.09 (0.58 to 2.06). Experimental, participant-bootstrap, and reference-gene uncertainty were kept separate, and the complete prespecified test families were retained.

Surface HLA-DR against level and balance in the same cells (time-stamped before computing (data seen), the data having been analysed before at donor level; DigiCert 12 December 2026, 01:33:40 GMT). GSE216009 whole blood was measured by BD Rhapsody with 30 AbSeq antibodies (Zenodo 7924238). In each classical monocyte, S and L were log1p($10^4$ × summed counts/total RNA counts) and surface HLA-DR the centred log-ratio of HLADR-abseq. Within-sample least-squares coefficients on level and balance (covariates, log total RNA and ADT counts) were pooled by DerSimonian–Laird random effects. In 36 samples (23 sepsis, 7 other critical illness, 6 healthy; 10,504 cells; three further samples with fewer than 50 cells, 121 cells in all, were left out by rule; convalescent samples excluded): level 0.67 (0.65 to 0.70), balance −0.06 (−0.09 to −0.04); sepsis, −0.080 (−0.121 to −0.038); convalescent samples pooled separately, +0.009 (−0.034 to 0.052). At a given level a higher balance means fewer structural transcripts, so part of the negative coefficient is expected from what the antibody measures.

Gain-corrected balance (time-stamped before computing (data seen)). If the loading genes respond to a common driver less than the structural chains, balance falls whenever level rises. The gain ratio b of L to S was estimated between patients at the first sample in each of the 12 cohorts of the fixed screen with at least eight patients, as the slope of L on S divided by the reliability of S (Cronbach $\alpha$ of the six chains, median 0.89): median 0.89 (range 0.59 to 5.88); without the correction for reliability, 0.77. The corrected balance was then defined as $L - b \cdot S$, and its change from the second to the third sample, pooled across the 15 cohorts of the fixed screen (247 patients) as in the main analysis, was the single primary endpoint. With $b = 0.89$, the later change was −0.21 (−0.34 to −0.08; $I^2$ 0%; negative in 12 of 15), against −0.29 (−0.42 to −0.15) for balance; with each cohort's own b, −0.22 (−0.45 to 0.02; $I^2$ 65%); with $b = 0.77$, −0.12 (−0.26 to 0.01); with $b = 0.75$, the value derived from CIITA loss, −0.11 (−0.25 to 0.02). The pooled change was negative for $b \geq 0.56$ and its interval excluded zero for $b \geq 0.78$. The early change was +0.22 (−0.00 to 0.44) with $b = 0.89$. Differential gain thus accounts for about a quarter of the later fall at the estimated ratio and for about half at 0.75.

Gain-corrected contrast (time-stamped before computing (data seen)). A fixed gain b of the loading genes on the structural chains predicts that the later change minus the earlier change of $L - b \cdot S$ is zero at that b, so both intervals were used at once in the same 15 cohorts (247 patients; same pooling). The contrast was −0.27 (−0.45 to −0.08) at $b = 0.89$, −0.19 (−0.36 to −0.01) at 0.77, −0.18 (−0.35 to −0.00) at 0.75, and −0.32 (−0.52 to −0.13) for balance itself ($I^2$ 37% to 46%; negative in 10 to 12 cohorts); its interval lay below zero for $b \geq 0.75$, and its estimate reached zero at $b = 0.31$. The gain estimated from the patients' own changes (least squares of the change in L on the change in S, both intervals stacked with one intercept each; 12 cohorts with at least eight patients) had a median of 0.95 (0.46 to 1.34), at which the contrast was −0.30 (−0.50 to −0.11).

Level did not change on average over the earlier interval (0.00, −0.35 to 0.35; $I^2$ 81%), in which balance rose, and rose over the later one (0.21, 0.00 to 0.41). By the readings fixed in advance, the rise and fall exceed what either estimated gain produces, and the conclusion no longer rests on the choice between 0.77 and 0.89, although the margin at 0.77 is small. Noise in S lowers an estimated gain and noise shared by L and S moves the within-patient estimate toward 1, so neither estimate is unbiased; a gain that itself changed with phase would be a change in balance. A non-linear dependence on level is addressed by the comparison at matched level (Fig. 4e).

Endotypes (time-stamped before computing (data seen); three rounds; the second and third rounds were specified after the first had been seen). Endotype scores were computed at the first sample in 26 adult cohorts of whole blood or total leukocytes (25 of the fixed screen and Mount Sinai; 707 patients with three samples; mononuclear-cell cohorts excluded). SRS: in round 1 a weighted score of the 19 genes of the extended SRS signature (weights from the correlation of each gene with SRSq in the reference set of SepstratifieR), SRS1 the top third within each cohort; in round 2 the SepstratifieR model itself (24 cohorts, 624 patients; 138 classified SRS1). Mars1: log BPGM − log TAP2, the biomarker pair published for that endotype rather than its 140-gene classifier, which was not available here. Sweeney subtypes: scores from the 33 genes of the original classifier, assigned in round 2 with its published regression coefficients; class II genes were left out of all endotype scores except in that classifier, whose inflammopathic score contains HLA-DMB. Overlap within cohorts: SRS score and level r −0.67 (−0.74 to −0.58), SRSq and level −0.57 (−0.67 to −0.45); SRS and balance +0.04 (−0.10 to 0.17), SRSq and balance +0.04 (−0.10 to 0.18); Mars1 and balance −0.06, and Mars1 and level −0.13 (1.6% of its variance, against 33% for SRSq and 44% for the SRS score): the Mars1 marker failed the positive control of reading level, which every other score read strongly, so these cohorts cannot say whether balance is independent of the Mars endotypes; Sweeney scores and balance at the level expected without association (median $R^2$ 0.16 against 0.17). Association with high balance or with a still-rising balance: phi −0.08 to +0.10 for SRS1 and Mars1; Sweeney subtype and high balance p 0.014 with HLA-DMB and 0.14 without. Spread of balance within each endotype relative to all patients: 0.88 to 1.22. Within every endotype, balance ordered a patient's samples (0.56 to 0.73 of patients, against 0.37 to 0.50 for level). Within SRS1: in round 1 (all cohorts) the later change was −0.10 (−0.28 to 0.08) and the odds ratio of death per SD of catch-up 0.73 (0.45 to 1.18), not meeting the prespecified reading; with SRS1 by the model, 0.43 (0.24 to 0.79; 22 deaths in 87 patients, most from Mount Sinai); at one SD toward SRS1 on SRSq, from a model with all 53 deaths, 0.52 (0.30 to 0.88; interaction 0.80, 0.52 to 1.23); in the 12 cohorts sampled past day 6 and Mount Sinai, the later change in SRS1 by the list score was −0.30 (−0.50 to −0.09) and by the model −0.17 (−0.48 to 0.15; six cohorts). Gain beyond the endotypes (seven cohorts with deaths, 273 patients, 56 deaths; base model with cohort, the SRS, Mars1, and three Sweeney scores, and admission level): adding the third-sample level raised the leave-one-out AUC from 0.61 to 0.71 (+0.09, 0.04 to 0.15); beyond it, catch-up gave 0.85 (0.61 to 1.18; likelihood-ratio p 0.34; AUC +0.00, −0.01 to 0.02) and balance at the third sample 1.13 (0.80 to 1.60; p 0.49); the change in SRSq added nothing (p 0.092), and catch-up was not shown to add beyond it (p 0.076). Ordering of a patient's samples: balance alone ordered 0.65 to 0.70 of patients, against 0.46 to 0.57 for the change in Sweeney and Mars1 scores ($p \le 0.006$) and 0.64 to 0.65 for the change in SRSq (p 0.18 to 0.76). A combined rule weighted in the one fitting cohort, which was sampled only in the first days, reversed the sign of balance and performed worse than either part; with the sign of balance fixed (fourth round), adding balance to the change in each endotype score improved ordering (SRSq 0.65 to 0.71 in the cohorts sampled past day 6, p 0.017; Sweeney and Mars1 scores by 6 to 16 percentage points, $p \le 0.004$), and with weights learned leaving one cohort out, the five endotype changes together ordered 0.50 of patients and 0.62 with balance added ($p < 0.001$), against 0.70 for balance alone.

Cells that carry each axis (time-stamped before computing (data seen); Fig. 8e; Supplementary Fig. 15A–C, E). Cross-sectional collections: one annotation rule (SingleR with the Human Primary Cell Atlas and Monaco references, trained with the class II genes, CD74, and CIITA excluded) was applied to three single-cell collections of adults (GSE279451, 40 adults; GSE290679, 46; COMBAT, 48; 1,048,449 cells in all, summed per person and subtype, at least 20 cells per person and subtype). Sepsis against healthy donors, Hedges g for balance: classical monocytes 1.57 (0.95 to 2.19), intermediate monocytes 0.86 (0.28 to 1.45), non-classical monocytes 0.32 (−0.26 to 0.89), intermediate and non-classical together 0.96 (0.18 to 1.73); naive, memory, and exhausted B cells −0.11 to −0.54, all intervals spanning zero, while their level fell by 1.00 to 1.63. Critical or severe COVID-19 against mild: classical monocytes 1.91 (1.07 to 2.75), intermediate monocytes 1.88 (1.03 to 2.73), the two CD16 subtypes together 1.81 (0.97 to 2.65). Within monocytes the difference lay inside the subtypes (for example 0.42 of 0.52 in GSE290679 and 0.39 of 0.56 in COMBAT); across all antigen-presenting subtypes together, the shares of the subtypes carried most of it, because monocytes rise relative to B cells. Over time: in the longitudinal COVID-19 cohort, from the nearest earlier stage to day 9 or later (76 donors, myeloid and B cells annotated by the same rule), balance fell by 0.15 (0.07 to 0.24) inside classical monocytes (57 of 72 donors), by 0.08 (−0.03 to 0.19) inside intermediate monocytes, and by 0.035 (0.003 to 0.067) inside naive B cells; summed over the antigen-presenting cells the change was −0.03 (−0.06 to 0.00), of which the subtype shares carried 0.00. Dendritic cells, non-classical monocytes, and plasmablasts had too few cells per donor to estimate. Synchrony: in each patient, the change in balance inside classical monocytes was compared with the change in the share of each other cell type (logit scale). Pooled across cohorts and intervals: dendritic cells r −0.37 (−0.54 to −0.18) with balance and 0.30 (0.08 to 0.49) with level; T cells −0.31 (−0.48 to −0.13) and 0.35 (0.18 to 0.49); B cells −0.06 and 0.07; natural killer cells −0.09 and 0.06; neutrophils, measurable only in two whole-blood cohorts of 9 and 11 patients, 0.28 (−0.46 to 0.79) and −0.41 (−0.70 to 0.01). With all shares in one model, 15% to 26% of the variance in the change inside monocytes was explained. Signals: in the second COVID-19 cohort, changes within patients were compared with the change in balance and level of mononuclear phagocytes (Spearman, Holm-adjusted over 32 tests). Interleukin-10 rose with balance (0.24 and 0.31 over the two intervals; adjusted p 0.013 and 0.010) and fell with level (−0.45 and −0.42; adjusted p below 0.0001); tumour necrosis factor within those cells rose with level (0.34; adjusted p 0.00001); interferon-γ in T and natural killer cells and a glucocorticoid-response score showed no association. These cohorts are cross-sectional or observational, the subtype labels come from one rule rather than from sorted cells, and the associations are between changes measured in the same sample, so they do not establish direction.

All mononuclear cell types of the registered cohort (time-stamped before computing (data seen)). The myeloid, B, and T and natural killer objects of the longitudinal COVID-19 cohort were annotated by the rule used above (2,030 of 2,509 marker genes present; the same procedure applied to the B-cell object cell by cell reproduced the labels obtained when that object was read whole). From the nearest earlier stage to day 9 or later (76 donors, at least 20 cells per donor and stage; the registered test above summed all monocytes of 66 patients under its own rule, so the two counts differ), balance rose in natural killer cells by 0.20 (0.06 to 0.35) and in CD8 T cells by 0.13 (0.01 to 0.25), did not change in CD4 T cells (0.01, −0.10 to 0.11) or unconventional T cells (0.17, −0.02 to 0.36), and fell inside classical monocytes by 0.15, so the lymphoid and myeloid compartments moved in opposite directions. Summed over all mononuclear cells the change was 0.01 (−0.02 to 0.05), of which the shares of cell types carried 0.01. Three things account for the absence. At the earlier stage, naive and memory B cells supplied 0.57 of the structural and 0.63 of the loading transcripts, classical and CD16 monocytes 0.31 and 0.27, and all T and natural killer cells together 0.12 and 0.10; B cells did not change. Within monocytes the fall fell on the chains they contribute least (their share of HLA-DQA1 was about 0.1 against 0.3 to 0.4 for the loading genes), so their own fall of 0.13 to 0.15 contributed −0.001 to the whole, confirmed by a separately written recomputation (−0.003). And the rise in natural killer and CD8 T cells offset part of what remained. Balance is therefore read in monocytes or by cell type, not in summed mononuclear cells. These cell types carry little class II, so estimates inside their subtypes are noisy, and mononuclear preparations contain no neutrophils.

Signals measured in the same samples (time-stamped before computing (data seen)). In the second COVID-19 cohort, changes within patients over day 0 to 3, day 3 to 7, and day 0 to 7 were compared with the change in balance and level of mononuclear phagocytes (Spearman, Holm-adjusted within each cohort and interval). Over day 0 to 7 (127 patients with samples on all three days), level and balance moved with tumor necrosis factor within the monocytes (0.46 and −0.38), interleukin-18 within them (0.51 and −0.39), interleukin-10 summed over all cells (−0.56 and 0.44) and within the monocytes (−0.52 and 0.36), and a type I interferon response within them (−0.22 and 0.29, the second adjusted p 0.023); interleukin-1β, interleukin-6, CXCL10, transforming growth factor β1, interferon-γ in T and natural killer cells, interleukin-4, interleukin-13, granulocyte-macrophage colony-stimulating factor, and a glucocorticoid-response score showed none. The associations did not weaken with the length of the interval: for interleukin-10 and level, −0.56 over both day 0 to 3 and day 0 to 7, and for interleukin-10 within monocytes and balance the longer interval was stronger (0.36 against 0.11 and 0.13), so the association accumulates rather than being transient; patients whose interleukin-10 rose most over the first three days had the larger rise in level over the next four (0.26). In the longitudinal cohort (72 donors, one interval), the associations with level pointed the same way but were about half as strong (tumor necrosis factor 0.31, interleukin-18 0.23, interleukin-10 −0.22) and none passed correction; the associations with balance did not recur, interleukin-10 giving 0.04 and tumor necrosis factor −0.06 there against 0.44 and −0.38 in the cohort above, while interleukin-1β (−0.27) and a type I interferon response (0.27) pointed the way the other cohort did. Three of the genes were absent from that matrix. The prespecified reading was therefore not met in the second cohort: the association of these signals with balance rests on one cohort and is a hypothesis. These are associations between changes measured in the same sample and do not establish direction.

Expected values in Fig. 7f. A score built from several variables explains some variance even without association; the ticks mark the median expected value: 0.17 with the three Sweeney scores, 0.28 with all five scores, and 0.11 with the consensus subtype votes, which sum to one so that two enter freely. Balance is at that value for the Sweeney scores and slightly above it for the consensus subtypes, whereas level is far above it for all. In Fig. 7j the cohort in which the rule was fitted is left out.

Consensus transcriptomic subtypes (time-stamped before computing (data seen); fifth round, specified after the earlier rounds had been seen; a first run outside the planned set was voided after its results had been seen, and the planned run was then made). The published classifier (Scicluna et al., 2025; 18 genes, 421 reference samples) was run in its own R package without modification, cohort by cohort, on the first sample of the 26 adult cohorts of the earlier rounds. Eight cohorts lacked one to four of the genes (BTN3A3 in five, NLRC4 in two, four genes in one), leaving 433 patients in 18 cohorts, Mount Sinai included (CTS1 168, CTS2 108, CTS3 157). A first run had included 139 patients outside the planned set and left out Mount Sinai; it was discarded, and the corrected run was time-stamped before computing. Because the three subtype votes sum to one, two enter each regression freely, and the $R^2$ expected without association is $2/(n - 1)$, a median of 0.11 across cohorts. Within cohorts (17 cohorts, 426 patients), the votes explained a pooled 0.43 of the variance in level (median 0.40; above chance in 16 of 17 cohorts) and 0.13 of the variance in balance (median 0.10; above chance in 10 of 17), and 0.09 to 0.10 of the later change in either. Crossing: subtype against high balance, Cramer's V 0.35 (summed chi-square 58.3 on 36 degrees of freedom, p 0.011), and against a still-rising balance 0.28 (p 0.21); the spread of balance within each subtype relative to all patients was 0.82 to 1.03, every interval spanning one. Within each subtype the early rise was +0.47, +0.38, and +0.16 (the last interval spanning zero); the later change was −0.13 to +0.05, no interval excluding zero, as expected in a set of cohorts most of which were not sampled past day 6; balance ordered 0.57 to 0.62 of patients against 0.44 to 0.48 for level; and catch-up was not shown to go with survival in any of the three (odds ratio 0.60 to 0.83; 20, 11, and 10 deaths; every interval included one). Gain beyond the subtypes (cohort fixed effects, two votes, and admission level): the third-sample level gave a likelihood-ratio p of 0.0006 (odds ratio 0.43), catch-up 0.26 (0.81), catch-up with both levels in the base model 0.86 (0.96, 0.64 to 1.44), and balance at the third sample 0.41 (1.19, 0.79 to 1.79). The consensus subtypes therefore read balance weakly, unlike the SRS and Sweeney scores. The reference labels do not exist in these cohorts, so the classification itself could not be checked.

Level as a time-varying covariate, the setting of one cohort, and the precision of balance (time-stamped before computing (data seen); one deviation, found at a count check before any result and re-stamped: the patients are those of the first-sample analysis, 383 with 70 deaths in hospital, two of them younger than 18 years). External cohort: follow-up was split by day from the first sample to the end of the stay (discharge censored; 4,716 person-days; 1,017 samples, 288 patients with more than one), each day carrying the most recent value; S, L, level, and balance in units of the SD of the first-sample level. Hazard ratios of death per SD: the most recent level 0.47 (0.38 to 0.57); the first level 0.48 (0.38 to 0.61); with both, 0.53 (0.39 to 0.71) and 0.84 (0.59 to 1.18), the recent value adding to the first ($\chi^2$ 17.9, $p = 2 \times 10^{-5}$) and the first not to the recent ($\chi^2$ 1.06, $p = 0.30$); with severity of that day, 0.62 (0.49 to 0.77); with values at least 2 days old (314 patients, 62 deaths), 0.49 (0.40 to 0.61), and 0.66 (0.51 to 0.84) with severity. Balance beyond level, 1.04 (0.64 to 1.71). Over all days S and L shared the association (0.66, 0.42 to 1.02, and 0.72, 0.41 to 1.26; level alone not rejected, $p = 0.87$). These are not independent of the first-sample and landmark results of the same cohort, and sampling was not scheduled. First sample of nine cohorts: with the setting of the sample (emergency department or intensive care) in the model of GSE185263, that cohort gave 0.70 (0.50 to 0.97) and the pooled odds ratio 0.70 (0.61 to 0.79); as two cohorts, 0.70 (0.56 to 0.88; $I^2$ 62%); without it, 0.70 (0.60 to 0.80). Precision of balance (arithmetic, not a test): under classical, non-differential error the log odds ratio per observed SD is the true one times the square root of the reliability. At reliabilities of 0.45 and 0.61 (the latter close to the 0.59 for one pair of genes measured twice; the former our conversion of the agreement of disjoint gene sets), first-sample balance and death became 0.88 (0.70 to 1.11) and 0.90 (0.74 to 1.09), and third-sample balance beyond the third-sample level 1.08 (0.70 to 1.66) and 1.07 (0.74 to 1.54). For 80% power at a two-sided 0.05, a true odds ratio of 1.45 per SD needs 127, 94, 72, and 64 deaths at reliabilities of 0.45, 0.61, 0.80, and 0.90, and one of 1.34 needs 204, 151, 115, and 102. Dilution by other cells in whole blood is outside this calculation.

Which arm carries the risk, by time (time-stamped before computing (data seen); no deviation). The contrast is the log ratio for S minus that for L, in one unit; above zero, the loading transcripts carry more of the association. Nine cohorts with three samples (409 patients, 78 deaths; the six odds ratios were known before the plan, the change and its interval were not): first sample, S 0.92 (0.56 to 1.52) and L 0.61 (0.34 to 1.09); second, 0.92 (0.55 to 1.54) and 0.48 (0.26 to 0.89); third, 0.53 (0.32 to 0.86) and 0.65 (0.37 to 1.14). The contrast changed from the first to the third sample by −0.63 (−1.78 to 0.54; patients resampled within cohorts; 84.2% of resamples below zero; −1.22

to −0.27 with each cohort left out in turn), and by −0.35 (−1.54 to 0.92) without the daily sepsis series; both intervals include zero. External cohort, the time-varying model above with the coefficients estimated before hospital day 5 (17 deaths) and from day 5 (53 deaths): S 0.85 (0.30 to 2.40) and L 0.38 (0.13 to 1.16), then S 0.56 (0.34 to 0.92) and L 1.03 (0.53 to 2.00); change of the contrast −1.42 (−3.82 to 0.98; $p = 0.25$; coefficients differing between periods, $p = 0.069$). By the reading fixed beforehand the shift was not shown in this cohort, with both signs as predicted; cuts at day 3 and day 7, values at least 2 days old, and a linear change by day (−0.10 per day, −0.24 to 0.03) gave the same direction without significance. S and L correlated at 0.92 over person-days. Days with and without a corticosteroid did not differ (S 0.65 and 0.66; L 0.72 and 0.73). First sample of the nine cohorts with a sample near admission (1,548 patients), in the same unit: S 0.97 (0.75 to 1.26), L 0.74 (0.56 to 0.97), contrast 0.29 (−0.19 to 0.77), above zero in five of nine cohorts.

Three further checks on cohorts already held (time-stamped before computing (data seen); no deviation; the script first reproduced the stored estimates). Later change at a matched level: in the 12 of the 15 cohorts of the fixed screen with at least eight patients (233 patients), with the estimator of Fig. 4e (patient effects, a natural spline of level, and visit), the later change in balance was −0.109 log2 (−0.190 to −0.028; $I^2$ 67%) at a matched level against −0.079 (−0.116 to −0.042) without matching, negative in 11 of 12 cohorts either way. Constant added before the logarithm: with 0.5, 1, 2, and 5 in the eight sequencing cohorts, the pooled later change was −0.290, −0.288, −0.285, and −0.281, and the order rule called 159 of the 247 patients of these 15 cohorts each time. Order rule in the two COVID-19 cohorts added later: balance ordered 39 of 89 patients of the external cohort (first three samples; level, 32) and 69 of 130 in mononuclear phagocytes of the second cohort (days 0, 3, and 7; level, 62), 108 of 219 together; in the second cohort balance fell over the later interval in 88 patients but rose over the earlier one in 47, so most were sampled after the rise. The rule, learned in sepsis, did not transfer to these cohorts, whose sampling starts at admission or enrolment, as it transferred incompletely to the seven new cohorts of the screen.

Results without the IMMERSE cohort (time-stamped before computing (data seen); run once; no deviation). IMMERSE entered the fitting of the order rule (26 of the 51 patients used), the pooled contrasts of Supplementary Fig. 5B and Fig. 4a, c, d, and the identity test; the 34 cohorts of the fixed screen and the series ordered without fitted coefficients (127 patients) do not include it. With the rule obtained in ANEMONES alone (25 patients), the signs for level and for balance were unchanged, so the direction of balance again ordered 82 of the 97 held-out patients and level 50 (exact McNemar $p = 1.8 \times 10^{-6}$), and no call by level or by balance changed among the 918 patients of the screen; this follows from the signs and is not an independent test. The weights of the combined rule changed (level −0.31 and balance −0.34, against −0.07 and −0.46 with IMMERSE): it ordered 72 of the 97 patients, against 82 (blunt injury 55 of 76, against 67), and 536 of the 918, against 599. The logistic model trained in ANEMONES alone lowered the Brier score in each of the five held-out series: septic shock −0.055 (−0.116 to −0.002; with IMMERSE −0.065), blunt injury −0.106 (−0.165 to −0.033; −0.104), classical monocytes −0.091 (−0.187 to 0.014), cardiogenic shock −0.069 (−0.199 to 0.050), and sepsis in Korea −0.022 (−0.125 to 0.087); the intervals of the last three included zero, as they did with IMMERSE. In blunt injury the model ordered 55 of 76 patients, against 66. Pooled contrasts kept their sign: earlier balance in ANEMONES alone 0.45 (0.21 to 0.70; 0.41 pooled with IMMERSE); later balance in ANEMONES, pneumonia, and the Oxford cohort −0.48 (−0.98 to 0.02), against −0.56 (−0.94 to −0.17) with IMMERSE. Without IMMERSE, Fig. 4a, c, d rest on ANEMONES alone; Supplementary Fig. 8A, B give the same reading in ANEMONES and in blunt injury. The definition of balance and the form of the rule were chosen with IMMERSE in view, and this analysis does not change that.

Change in balance relative to onset, five-gene readings, and the later fall by platform and illness (time-stamped before computing (data seen); run once; no deviation). Direction relative to onset: nothing was fitted; a rise of balance between two samples was read as an interval before 72 hours from the onset and a fall as one after it, each interval placed at the midpoint of its two sampling times. In the nine cohorts in which the onset of illness or injury was known (283 patients), balance rose in 262 of 370 intervals before 72 hours (71%) and fell in 122 of 196 after it (62%; balanced accuracy 0.67, 0.62 to 0.71); in 21 cohorts timed from admission or enrollment (502 patients), 485 of 834 and 109 of 170 (0.61, 0.57 to 0.65; difference 0.05, −0.002 to 0.11, and 0.06, 0.001 to 0.11 without the daily sepsis series, so the difference depends on that 29-patient series). The direction of level did not separate the intervals (48% rising before and 53% after). With the boundary at 120 hours accuracy was 0.68 (0.64 to 0.72) and at 48 hours 0.52 (0.48 to 0.56), so the turn lies after 48 hours; the odds of a rise changed by 0.54 (0.44 to 0.66) per doubling of the time since onset. By cohort (rising before; falling after): blunt injury 107 of 115 and 77 of 117; burn injury 17 of 35 and 21 of 35; a second burn series 8 of 11 and 5 of 11; brain hemorrhage 13 of 23 and 13 of 23; injury in Zurich 5 of 10 and 6 of 10; with early intervals only, cardiac arrest 64 of 96, cardiac arrest with SIRS (ANEMONES) 21 of 26, severe injury 21 of 38, and head injury in the emergency department 6 of 16; without blunt injury, 155 of 255 (61%) and 45 of 79 (57%) (Fig. 7e). The two groups of cohorts were sampled at different times, so their difference is not attributable to knowledge of the onset alone, and the reading describes intervals of groups of patients; it is not a clock for one patient. Five-gene readings (21 series, 523 patients): CD74, HLA-DMA, and HLA-DMB against HLA-DRA and HLA-DPB1 correlated with the nine-gene change in balance at 0.87 (0.83 to 0.90), kept the later fall in the fixed screen (−0.20, −0.36 to −0.05), and ordered 361 of 523 patients (69.0%), against 351 (67.1%) with nine genes; CD74 and HLA-DMB against HLA-DRA, HLA-DPA1, and HLA-DPB1 gave 0.85 (0.80 to 0.89), −0.18 (−0.34 to −0.03), and 358 of 523; the four-gene reading gave 0.82, −0.16, and 360 of 523. Five- and four-gene readings are therefore usable for the later fall and the ordering; nine genes average more of the error of single genes. Platform and illness (the 11 cohorts of the fixed screen with all nine genes): later fall on arrays −0.33 (−0.60 to −0.06; five cohorts) and in sequencing −0.20 (−0.47 to 0.06; six); in critical illness without infection −0.33 (−0.56 to −0.10; six), in other infections −0.23 (−0.66 to 0.21; four), and in the single sepsis cohort −0.05; without the cohorts lacking infection, −0.17 (−0.49 to 0.14). In this screen the fall is carried by critical illness without infection, which replicates outside sepsis the course first seen in sepsis and pneumonia.

GM-CSF (time-stamped before computing (data seen); run once; no deviation; GEO GSE46903, unstimulated cells; Xue et al., 2014; descriptive): macrophages grown in GM-CSF against M-CSF had a higher level (1.14, 0.68 to 1.59), with the structural chains (1.40, 0.88 to 1.91) raised more than the loading arm (0.88, 0.26 to 1.50) and balance −0.51 (−1.20 to 0.18); against monocytes, balance was +0.50 (−0.35 to 1.35) in GM-CSF and +1.02 (0.05 to 1.98) in M-CSF macrophages. The cells were differentiated for 72 hours or more from unpaired donors; this is a lead, not a test in patients.

Who carries the risk at the third sample (time-stamped before computing (data seen); one deviation recorded and time-stamped before any result, after the first run stopped on a fit that could not be estimated: cohorts in which none or all of the patients being fitted died were left out of that fit; run once). In the nine cohorts with three samples and recorded deaths (409 patients, 78 deaths), thresholds were fixed beforehand within each cohort: level in the lowest third and balance above the median, at the third sample. Deaths were 13 of 160 (8%) with neither, 15 of 116 (13%) with a high balance only, 15 of 48 (31%) with a low level only, and 35 of 85 (41%) with both. Both against the rest: odds ratio 5.75 (3.18 to 10.40; with cohort terms), 4.7 to 6.4 leaving out each cohort; 21% of patients and 45% of deaths. With a third condition, a rise of the structural chains from the second to the third sample at or below the cohort median, 52 patients remained, of whom 22 died (42%). Within the lowest third of level, a balance above against below the median 1.50 (0.63 to 3.62; per SD 1.06, 0.72 to 1.55); interaction of low level with high balance 1.03 (0.31 to 3.43). Continuous, per SD: level 0.33 (0.24 to 0.47), balance 1.15 (0.81 to 1.63), their product 1.14 (0.85 to 1.52). Most of the separation thus comes from level. The direction of balance over the preceding interval did not change the association of level with death (ratio of odds ratios, fell against rose, 0.87, 0.49 to 1.53, at the second sample and 0.97, 0.49 to 1.92, at the third). The associations of level and of balance with death in these cohorts were known before the plan; the four-group table was not. Patients had to survive to the third sample, and this is prognosis, not response to treatment.

Registered analysis of recovered fractions (continued from the Methods of the main text). Samples entered windows by the fixed rule of the earlier screen (first sample within 24 h of time zero; nearest to 72 h within 48 to 120 h after it; nearest to 168 h at least 144 h after it). Eligible cohorts had at least 10 controls on the same platform, at least 10 patients with the windows, and admission deficits of at least 0.5 control SD in both S and L: with three windows, blunt injury (116 patients), ANEMONES (25), influenza in MOSAIC (32), COVID-19 (15), burns (11), and the placebo arm of a burn shock trial (11); with two, bacterial pneumonia (17) and septic shock (26) in intensive care; and CD14 monocytes after pneumonia (50) at admission and 1 month. The registered run, planned and run on the processed matrix, excluded GSE54514 for want of an admission deficit, a consequence of that matrix not corresponding to its sample identifiers (Methods, Cohort table of GSE54514). The influenza and SIRS groups of GSE40012 had 8 patients each. Intervals came from 2,000 patient bootstrap resamples, and cohorts were pooled by random effects (DerSimonian–Laird with the Hartung–Knapp interval) where at least three were eligible. D at day 3 was positive in all eight cohorts with that window (pooled over the six with three windows 0.25, 0.04 to 0.46; $I^2$ 0.91), and it fell from day 3 to day 7 (−0.08, −0.13 to −0.02); in the four cohorts whose deficits had not been computed before, 0.14 (−0.03 to 0.32) and −0.07 (−0.17 to 0.04). In a post hoc addition, GSE54514 meets the registered rule with its non-normalized table (first-day deficit S −2.87 and L −5.58 control SD; 18 controls, 29 patients): D at day 3 was 0.12 (0.05 to 0.20) in this cohort and positive in all nine cohorts (282 patients); the pooled value over the six with three windows is unchanged, because this cohort has two windows. The registered reading was out of step, not proportional, after injury; a lead without catch-up in ANEMONES, burns, and the burn trial; and proportional recovery not excluded in MOSAIC and COVID-19. In monocytes after pneumonia, D at 1 month was 0.07 (0.01 to 0.12). The mean fraction of the loading genes exceeded that of the structural chains by 0.26 (0.05 to 0.47) at day 3 and 0.17 (−0.03 to 0.37) at day 7, and the structural gene was the slower in 16 of 18 pairs at day 3. Each class II gene was matched to genes outside the MHC class II region on control mean, control SD, and admission deficit; in 10,000 draws the pooled class II value lay at the 75th percentile for day 3 (one-sided p 0.25) and the 53rd for the later change, read as not specific, and class II ranked fourth of 16 divisions of other gene programs. Many class II genes, highly expressed with deep deficits, had fewer than 20 candidates within 0.5 SD and were matched to their 20 nearest genes. Adjustment for six lineage scores, to the cell composition of the controls, removed much of the admission deficit (S0 after injury −0.93 before and −0.24 after) and left the fractions unstable, so it was uninformative; by the registered rule, the lead after injury may arise partly from cell proportions. The lead and the later change kept their direction with all available patients, without the most polymorphic chains, without HLA-DMB, and with both arms of the burn trial. Across eight cohorts the lead was larger in critical illness without infection (difference for infection −0.32, −0.50 to −0.14; exploratory). The metadata check had read platelets as a plate field: neither GSE213313 nor GSE77791 has a batch field.

Direction across cohorts (post hoc). Asked for after the registered results were known; its only time stamp came after the results had been written. In the registered draws, D at day 3 was positive in all eight cohorts with that window in 0.2% of matched draws (class II, all eight; with GSE54514 added post hoc, positive in all nine in 0.13% of draws), and positive in all six three-window cohorts with D falling afterwards in at least five in 0.2%. Matched genes were drawn independently in each cohort, which understates how consistent a fixed gene set can be across cohorts. In the fairer comparison of the same genes across cohorts, of six divisions of other gene programs evaluable in all six cohorts, one had a positive D in all six after orienting each division to its majority, and none also fell afterwards in five.

Injury series rosters (moved from the Methods of the main text). For GSE36809 we checked actual hours since injury against both the sample titles and the study characteristics. Of 185 distinct injury codes in the deposited matrix, 174 had recorded ages 18–54. The GEO design describes 167 individuals; that specific roster could not be identified in the matrix. We used the earliest blood draw in the first 12 hours and the nearest draws to days 4 and 7 within ±24 hours. Only 76 adults met all three conditions. The four-draw sensitivity used an additional sample at 18–36 hours. All nine genes were covered by a fixed 15 probes measured in all 857 arrays. Two optional CD74 probes had data in only 45 arrays. DRB1 had one vendor-flagged cross-hybridizing probe; removing all such probes precluded a full nine-gene test. Other probe choices, actual elapsed hours, and the local duration-only comparison are retained with the analysis files. The latter compared leave-one-donor-out duration models with and without the fixed ICU molecular log odds as an offset.

GSE37069 comprised 553 injury arrays from 248 deposited burn codes, including 124 adult codes. The authors report 244 participants. No injured code matched the blunt-injury series. All 35 shared control codes were excluded. No adult aged 18–54 met the original three blunt-injury windows. Before inspecting expression we defined three burn draws in hours from injury. We used the earliest at 0–96, nearest 168 in (96,240], and nearest 504 in (240,672]. Seventeen adults qualified, including 15 aged 18–54. One qualified for four disjoint draws. We used the fixed ICU probes and coefficients. For duration comparisons, we fitted one slope for the difference in interval lengths divided by their sum, using ridge penalty 0.05 and the fixed RNA log odds as an offset. Each test patient, including all bootstrap copies, was withheld. Single-gene comparisons kept HLA and DM and used only ICU data for fitting. Resamples shared the ICU fits across the two injury cohorts.

Class II scores: resampling and definitions (moved from the Methods of the main text). Exact paired sign flips were used for the nine-adult series, Monte Carlo sign flips for the 50-person series and 9,999 whole-participant bootstrap draws for uncertainty intervals. Five comparisons in each adult series formed a ten-test BH family. For expression-matched backgrounds we sampled from measurable remainder genes. The strict DQ definition required a gain in both DQA1 relative to DRA and DQB1 relative to DRB1. Measurements using pooled counts from the broad CD14-enriched preparation and pooled counts from classical cells were compared on the same counts-per-million scale; differences in cell selection and visit timing remain.

Paired analyses in intensive care cohorts (moved from the Methods of the main text). We matched the four fixed RNA groups by source-native identifiers, excluded duplicate patient-visits using the archived eligibility flag, omitted unqualified FCGR1A from both sources, and calculated within-person changes before study-specific inference. Direct comparisons of correlation strength and rank-residual models for starting RNA and measured lineage-count ratios were exploratory. The same person could contribute to several sensitivity windows; no cross-source raw-scale pooling or prospective prediction was performed.[1,2]

Interval-order model (moved from the Methods of the main text; Supplementary Fig. 9B–I). In the time decomposition, loading minus structure equals mean DM minus structure plus one-third of CD74 minus mean DM. We tested the two contributions and their paired difference across cohorts, with Holm correction over three directional conjunctions. Within each cohort, reference distributions used patient sign reversals and percentile intervals used patient resampling. We bootstrapped patients within each training source, refitted both models and resampled the held-out patients 1,999 times. We also used independent order-label swaps, compared 252 equally sized gene assignments and reran the analysis after scaling each interval change vector to unit Euclidean length. Changing from an interval displacement to its rate by any positive duration leaves that unit vector unchanged. For the comparison with published co-expression modules of recovery after injury, we used the published module member lists.[35] A probe assigned to a single gene was available for 204 of 216 green, 162 of 171 red, and 81 of 86 pink members. Gene values were scaled to same-platform healthy arrays for the main injury analysis, with admission-only scaling as a sensitivity check. Green minus red was the difference of the two module means. Level and change of this score and of the pink score, plus relative interval duration, were fitted on other injury patients with symmetric conditional logistic ridge regression. The two models used, as fixed offsets, the ICU log odds from level alone and from level with DM. Patient-level bootstrap draws refitted both ICU and local terms. Every two-gene alternative against the same six structural chains was learned in the ICU cohorts only. We selected the non-HLA pair with the lowest worse reciprocal-cohort Brier difference, breaking ties by the equal-source mean. Complete gene reselection and retraining in 399 donor bootstraps were distinguished from intervals conditional on fixed gene identity. For forward analyses the information cutoff was the second draw. The early score was the mean sign across the twelve comparisons of DM and structural changes within that first interval. The later RNA outcome used a separate third-to-fourth-draw change. Baseline predictors were the latest level and DM-minus-structure expression and the early change in level, calibrated against enrollment samples from the same source without the indexed person. Mortality models included age, and the within-study organ-dysfunction model included age and injury severity. All slopes used ridge penalty 0.05. Outcomes, intervening RNA, future sampling time and discharge were excluded from predictors. The two mortality series retained their original 28-day horizon among those observed at the second draw. The 21-person study also required three visits for inclusion. In C4TS the published organ outcome required SOFA ≥5 on two consecutive days after the first 48 hours. Phase-preserving identity tests held the original ordering models fixed and reassigned complete late intervals across people. Reference distributions used donor permutations and intervals resampled donors with both intervals kept together. The identity test used patients with four distinct samples. The gain was the fall in Brier score when the vote over DM and structural transcripts was added to level, computed for each patient's own early and late intervals and for the same early interval paired with the late interval of every other patient. Keeping the patient's own late interval changed the gain by 0.009 (−0.013 to 0.031) in 25 IMMERSE patients, −0.010 (−0.031

to 0.010) in 20 ANEMONES patients, and −0.010 (−0.024 to 0.004) in 52 injured adults, with patient-bootstrap 95% intervals (Supplementary Fig. 7B).

Severity and randomized treatment (moved from the Methods of the main text). We used all French H0/H24 pairs for the clinical analysis and repeated it in the subset with an H48 draw. We used the original SAPS II strata. Primary comparisons used continuous within-patient changes and HC3 intervals. We corrected the three clinical covariates and five prespecified RNA associations separately by Benjamini–Hochberg. Control markers excluded HLA genes. In other clinical series we retained native sampling schedules, admission severity definitions, analytic scales and measured blood counts. Technical replicates within the Indian study were counted once. Baseline adjustment and gene omissions were sensitivities. A separate test compared the fixed loading balance in GSE77791. French first-day decliners were followed to 48 hours without imputing a missing third draw. The gene-expression archive identified each of the 94 arrays and its paired visit. Baseline severity and hours since shock onset could not be linked to those RNA patients from the public clinical tables. We therefore estimated the treatment contrast over 24 hours and left the time-adjusted severity slope and its treatment interaction unestimated.[14,16,66]

Repeatability of the balance (moved from the Methods of the main text). To test repeatability of the balance, different sets of cells supplied matching variables and two independent measurements within the same specimen. Source-specific clinical and technical covariates included recorded diagnosis or capture group, cell counts, RNA depth and measured antibody background where available.

External cohort with daily clinical records: models and transitions (moved from the Methods of the main text). In-hospital death was modeled from the first sample with Cox models, with level per 0.25 log2; adjustments are listed in Supplementary Fig. 5A, and the inflammation score was the mean of S100A8, S100A9, and S100A12. Worsening was the first day recorded as severe in patients moderately ill at and before the first sample, with level and balance updated at each sample. For changes across transitions, each patient contributed the last sample before and the first sample after the first change of category; reference groups were the first pair of consecutive samples of patients whose every recorded day was moderate or severe, and contrasts were adjusted for the sampling interval and the starting value.

Registered test of the order rule in patients with large changes (osf.io/b6k29; moved from the Methods of the main text). In a supplementary analysis that admitted the two series by a probe rule fixed before any value was read, the four expectations that the plan had stated as not confirmatory were met as point estimates. The rule ordered 29 of 49 patients with large changes (95% interval 0.44 to 0.73, which includes chance) against 44 of 96 with small changes and 73 of 145 overall; level ordered 23 of 49; the annotated division ranked 10th of 84; and in each cohort the proportion ordered correctly in the large-change stratum was close to that expected from the cohort's mean shift and spread (expected 0.28, 0.61, and 0.64; observed 0.38, 0.61, and 0.70). The later change in balance, which the plan lists as always reported, was g = −0.26 (−0.47 to −0.06) and −0.47 (−0.85 to −0.09) in the two series of myocardial infarction and 0.09 (−0.30 to 0.47) in the series of COVID-19; the pooled value, −0.23 (−0.85 to 0.40 with three cohorts), was close to the −0.29 of the 15 cohorts recomputed from the fixed screen of this report. In the COVID-19 series all three samples were taken within 8 days of enrolment, in patients who required supplemental oxygen or mechanical ventilation, a design closer to the cohorts of this report sampled only in the first days (Fig. 7d); the infarction series were sampled on the day of onset, at discharge, and after 1 or 6 months. The records, departures, and outputs are provided with the code deposit.

Registered emergency-department cohort (osf.io/43yck; moved from the Methods of the main text). The registration also specified Spearman correlations for the interferon-γ and glucocorticoid scores and the endotypes (SepstratifieR, the Sweeney classifier and the consensus classifier); and models adjusted for age and sex, for SOFA and shock, and for cell proportions estimated by two deconvolution methods. Partial correlations of the interferon-γ score with L given S and with S given L were 0.41 (0.28 to 0.52) and 0.12 (−0.03 to 0.27), a difference of 0.29 (0.04 to 0.52; 2,000 patient resamples). In a post hoc analysis (plan time-stamped before computing), adjustment for neutrophil and monocyte scores reduced the difference to 0.22 (−0.02 to 0.46) and adjustment for SOFA left it at 0.26 (0.03 to 0.51), so neither cell composition nor severity explained most of it.

#### Supplementary Data

Supplementary Data 1. Standardized paired effects by cohort and pooled estimates (separate Excel file).

Supplementary Data 2. Limitations, checks, and boundary conditions, with their results; the sheet 'Without GSE54514' gives the estimates of the analyses that include GSE54514, computed with the non-normalized table and without the cohort (separate Excel file).
